# Embryonic proteome trajectories diverge early between a diapausing and a non-diapausing *Teleogryllus* cricket

**DOI:** 10.64898/2026.12.12.773616

**Authors:** Hao Pan, Naoki Takeda, Kohyoh Murata, Kosuke Kataoka, Takeshi Suzuki

## Abstract

*Teleogryllus emma* undergoes embryonic diapause, whereas its congener *Teleogryllus occipitalis* develops directly under laboratory conditions. To determine when their embryonic proteomes diverge, we quantified 1,909 orthogroup-level protein features in whole eggs sampled daily for eight days after oviposition (D1–D8; three pools of five eggs per species and day). The median absolute difference between species in adjacent-day abundance change was greatest at D1–D2 (3.28 log₂ units), followed by D3–D4 (2.22) and D4–D5 (1.98). The species-by-time interaction was significant for 1,827 features (Benjamini–Hochberg-adjusted P < 0.05). A profile enriched in ribosome- and translation-associated proteins peaked at D3 and then declined in *T. emma*, while it rose more gradually in *T. occipitalis*. The proteomes remained distinct at D8, yet each *T. emma* D5–D8 centroid was closest to *T. occipitalis* D3 across all quantified features. Mean egg width and projected area were higher on D7–D8 than on D1–D6 in *T. emma* and on D5–D8 than on D1–D4 in *T. occipitalis*. The early peak of the ribosome-enriched profile in *T. emma* may be part of diapause preparation, while the later resemblance raises the possibility that developmental slowing or arrest preserves some features of an earlier proteome. Because whole-egg extracts include yolk and diapause was not verified in the sampled cohorts, these interpretations remain provisional.

**Significance:** Embryonic diapause synchronizes hatching with favourable seasons, yet protein-level time courses of diapause entry remain limited in Orthoptera. Daily whole-egg proteomics traced the onset of differences between two orthopteran congeners with contrasting embryonic development. From D1 to D2 the species differed most in how their proteomes changed, and by D3 ribosome-associated proteins in diapause-prone *T. emma* had reached a peak that was absent at this stage in directly developing *T. occipitalis*. From D5 to D8 the *T. emma* proteome most closely resembled that of *T. occipitalis* at D3, even though day-to-day shifts around these stages were weakly aligned or opposed. The deposited dataset identifies sampling windows and candidate proteins for testing how diapause preparation is regulated in crickets, including species reared for food and feed.

**Graphical abstract:** 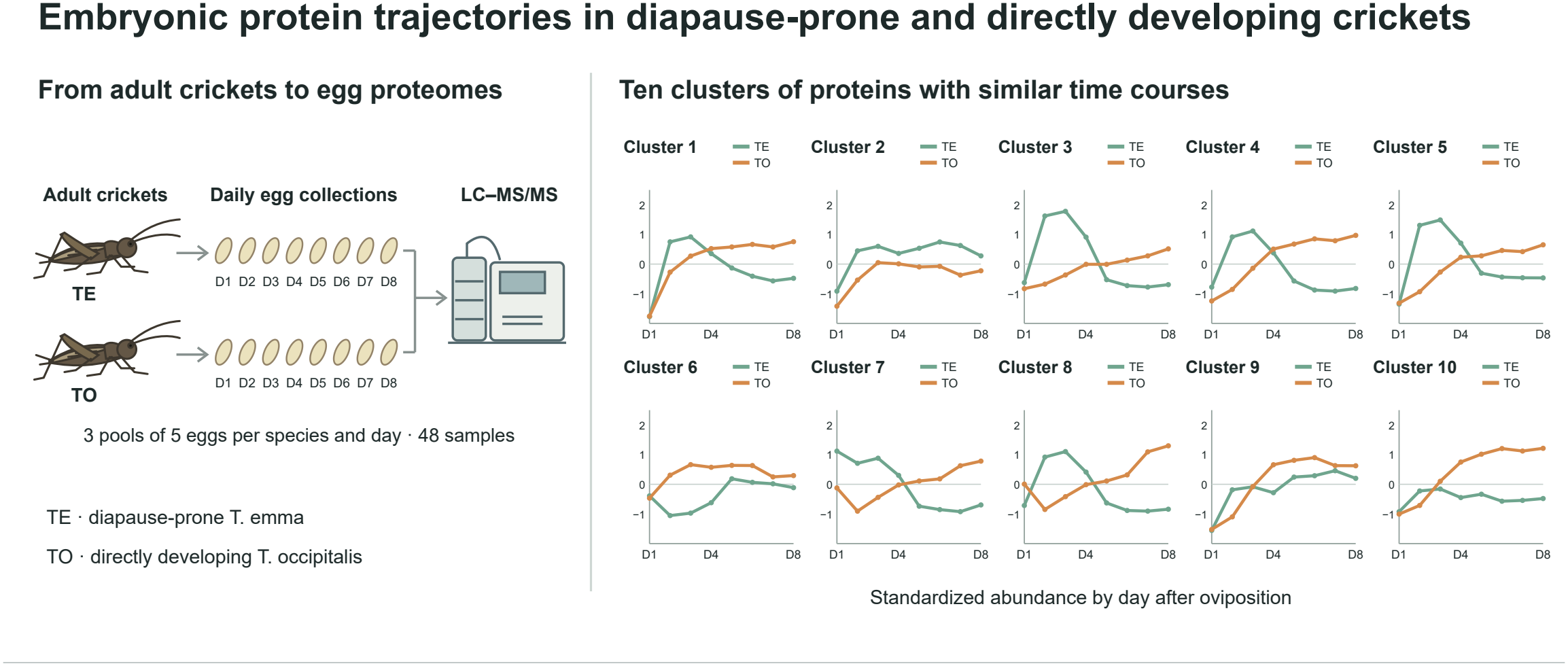

Daily whole-egg proteomes of *Teleogryllus emma* (TE, green) and *Teleogryllus occipitalis* (TO, orange) are summarized by ten temporal profiles. Each species was sampled in three pools of five eggs per day from D1 to D8.

## 1. Introduction

Insect diapause is a programmed developmental state that coordinates life history with seasonal and environmental constraints. It comprises temporally organized changes in development, metabolism, stress tolerance and later developmental competence [1–4]. The timing of molecular differences between diapause-destined and directly developing embryos is therefore informative about how diapause is established.

Transcriptomic studies have documented early molecular changes in diapause-destined eggs and differences between diapause and direct development in insect embryos [5–7]. Because protein abundance reflects synthesis and turnover, its trajectory can differ from that of the corresponding mRNA during insect development [8–10].

Proteomic comparisons of silkworm eggs and locust embryos have identified differences in proteins associated with translation, metabolism and stress responses [6,7,11]. Studies of other insect life stages have also implicated proteins associated with metabolism and lipid handling [12–14]. Most of these studies compared one or a few stages, so it remains unclear when proteins with different functions accumulate or decline during embryogenesis. To our knowledge, no study has followed the embryonic proteome of a cricket over consecutive days.

The Emma field cricket *Teleogryllus emma* enters egg diapause, and its eggs enlarge after oviposition [15,16]. Eggs of its congener *Teleogryllus occipitalis* have been reported to develop without embryonic diapause under laboratory conditions [17]. *Gryllulus taiwanemma*, a name used in earlier literature, is a synonym of *T. occipitalis* [18]. A genome resource is available for *T. occipitalis* [19]. In another cricket, *Dianemobius nigrofasciatus*, a recent study used time-resolved RNA and chromatin-accessibility measurements to examine embryonic diapause [20].

We asked when day-to-day changes in protein abundance diverged most strongly between these crickets and whether the later proteome of *T. emma* resembled an earlier stage of direct development in *T. occipitalis*. We followed 1,909 protein features through eight sampling days and compared both the proteome profiles on each day and the direction of day-to-day change between species. We then examined which proteins accumulated together, which functions they shared and how their timing related to the embryonic forms observed in each species.

## 2. Materials and methods

### 2.1 Insects, egg collection and morphological observations

*T. emma* adults were derived from wild individuals collected in Koganei, Tokyo, Japan, in August. The *T. occipitalis* population originated from Amami Oshima, Kagoshima, Japan, and was previously used for genome sequencing. Colonies were maintained at 25 °C under a 12-h light:12-h dark photoperiod; relative humidity was not controlled. Oviposition was checked approximately every 12 h. Newly collected eggs were sampled immediately for D1 and snap-frozen in liquid nitrogen, giving an approximate D1 egg age of 0–12 h after oviposition. D2–D8 samples were collected at approximately 24-h intervals. Eggs for proteomics were randomly drawn from collections produced by multiple females. Three separate pools of five eggs were prepared for each species and day, yielding 16 species-day groups and 48 samples (Fig. 1A). Each pool contributed one biological replicate to the temporal model. One LC–MS/MS run per pool was included in the analysis (Supplementary Table S14). Embryo sex was not recorded in the sample metadata or included in the model (Supplementary Tables S1 and S2). Maternal identities were not tracked or used as experimental blocks. TE and TO are used as compact labels in figures and data files for *T. emma* and *T. occipitalis*, respectively.

**Figure 1.**
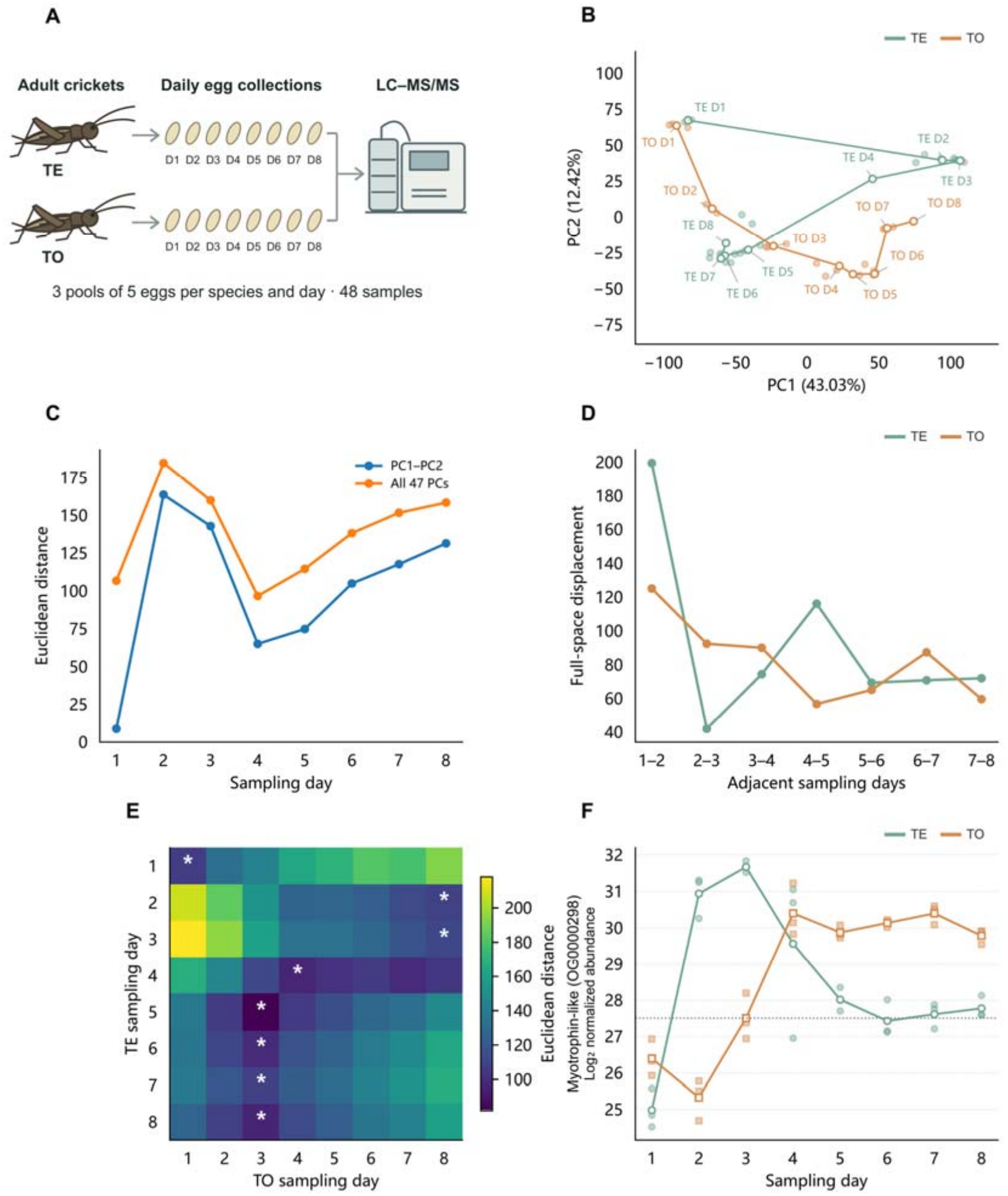
Comparative sampling design and principal-component geometry. (A) Adults of both species supplied eggs for daily sampling and LC–MS/MS. Forty-eight samples comprise *Teleogryllus emma* and *Teleogryllus occipitalis* across D1–D8, with three biological pools of five eggs per species-day combination. D1 eggs were approximately 0–12 h old and were snap-frozen after collection. (B) Pool scores and species-day centroids on PC1–PC2; lines connect successive days. (C) Same-day interspecific centroid distances in PC1–PC2 and all 47 PCs. (D) Adjacent-day displacement within each species in all 47 PCs. (E) Euclidean distances for all 64 cross-day centroid pairs in the full quantitative space; an asterisk marks the nearest TO day in each TE row. (F) Myotrophin-like entry OG0000298: pool-level log₂ normalized abundances and lines connecting species-day means; the dotted line marks TO D3. TE, *T. emma*; TO, *T. occipitalis*.

Day-specific photographs documented external appearance from D1 to D8 (Supplementary Fig. S1). The photographs were not locally enhanced or cropped and lack a common calibrated scale. Separate size series followed one group of eggs per species under the same rearing conditions, with ten eggs present at each daily observation. Eggs that deteriorated were replaced. Egg age was assigned using the same D1–D8 schedule as for proteomics. Measurements were summarized by egg age. Images taken with a millimetre ruler yielded maximum Feret length, perpendicular width, projected outline area and aspect ratio from calibrated outlines. Daily means and sample standard deviations describe the ten eggs present (Supplementary Fig. S2). Calibration, outline extraction and measurement-sensitivity procedures are detailed in Supplementary Methods and Supplementary Table S13.

A separate microscopy series documented internal embryonic morphology on selected observation days. The series included whole-egg fluorescence views, ordinary-light views of embryos within eggs, and views after eggs were opened or embryos isolated. Eggs for fluorescence microscopy were collected and assigned an age in days after oviposition using the same criteria as for proteomic sampling. Staining did not yield usable fluorescence images on every sampling day. TE D9 and D10 were follow-up observations beyond the D1–D8 proteomic sampling window. The D2–D6 Hoechst 33342 staining procedure, preparation of the image plates and calibration are described in Supplementary Methods.

### 2.2 Protein extraction, LC–MS/MS and protein identification

Each biological replicate comprised five pooled eggs. Samples were frozen in liquid nitrogen and proteins were extracted in 10 mM Tris-HCl (pH 9.0) containing approximately 6.8 M urea. Extracts were clarified through 0.2-µm hydrophilic PTFE filters (12,000 rpm, approximately 13,500 × g in an Eppendorf 5424 R with the FA-45-24-11 rotor at an 8.4-cm radius without an adapter, 10 min, 4 °C), and protein concentration was measured using the Qubit protein assay. Aliquots containing 40 µg protein were reduced with 10 mM dithiothreitol (30 min, 25 °C), alkylated with 50 mM iodoacetamide (20 min, 25 °C, in the dark), digested with Lys-C for 3 h, diluted with 50 mM ammonium bicarbonate and digested with trypsin for approximately 15 h at 25 °C. Peptides were acidified with 2% trifluoroacetic acid, desalted with GL-Tip SDB and GL-Tip GC, dried and reconstituted in a solution containing 0.1% formic acid and 2% acetonitrile; 250 ng peptide was injected.

Peptides were separated with an EASY-nLC 1200 system on a 75-µm-inner-diameter, 125-mm C18 column maintained at 60 °C at 300 nL min⁻¹. Mobile phase B increased from 6% at 0 min to 23% at 74 min, 35% at 98 min, 50% at 110 min and 65% at 115 min, followed by a hold at 65% to 130 min within a 145-min method. An Orbitrap Exploris 480 mass spectrometer equipped with a FAIMS Pro interface was operated in positive-ion mode at compensation voltages of −50 and −70 V. MS1 scans covered m/z 350–1150 at 120,000 resolution. Precursors with charge states 2–5 were isolated in a 1.6-m/z window, fragmented by HCD at 28% normalized collision energy and analysed at 30,000 MS2 resolution; dynamic exclusion was 20 s.

Raw files were processed in Proteome Discoverer 2.5.0.400 using Sequest HT [21] and Percolator [22]. Searches used full tryptic specificity with proline inhibition, up to two missed cleavages, a 10-ppm precursor tolerance and a 0.02-Da fragment tolerance. Carbamidomethylation of cysteine was fixed; methionine oxidation, protein N-terminal acetylation, methionine loss and methionine loss plus acetylation were variable. The workflow used a 1% strict and a 5% relaxed false-discovery-rate threshold for peptide-spectrum matches, peptides and proteins. Peptides were at least six amino acids long, protein inference used strict parsimony and at least one peptide was required. Proteome Discoverer summed precursor-ion intensities from unique and razor peptides and used all peptides for Total Peptide Amount normalization. The analysis used the exported Abundances (Normalized) columns. The workflow also exported separate columns produced by On All Average scaling. Proteome Discoverer missing-value imputation was disabled. Supplementary Table S14 provides identification confidence, peptide counts and sequences, protein mappings, precursor charge states and coded input-file creation dates.

### 2.3 Orthogroup search database and annotation

We grouped *T. emma* and *T. occipitalis* protein sequences into orthogroups with OrthoFinder 3.0.1b1 [23]. For each orthogroup we took the first protein identifier in the OrthoFinder member list and retrieved its sequence from the input proteomes. This ordering yielded 14,345 representatives from *T. occipitalis* and 4,069 from *T. emma*. In groups containing both species the first member always came from *T. occipitalis*, so peptides that differ from the representative sequence may be missed. The resulting FASTA file contained 18,414 entries. The quantified set included 1,729 cross-species-comparable and 180 species-restricted orthogroups. We retained this distinction when interpreting the results. Functional annotation used DIAMOND 2.1.13 against curated UniProt/Swiss-Prot records [24,25], eggNOG-mapper 2.1.12 [26], InterProScan 5.75-106.0 [27] and Pfam-domain assignments derived from InterProScan outputs [28]. Protein names used in the text and figures were selected from reviewed sequence and functional annotation evidence; broader descriptions or orthogroup identifiers were retained when a specific protein name was not supported. Orthogroup strata and annotation evidence are provided in Supplementary Table S7.

### 2.4 Unified LFQ matrix and preprocessing

The starting abundance table contained 3,688 entries designated as master proteins in the Proteome Discoverer Proteins export and 48 normalized label-free quantification (LFQ) columns. Zero entries in the exported abundance table were coded as missing. Within each species-day group, all three values for an entry were set to missing when fewer than two biological pools contained valid values. A global filter required at least 34 valid measurements among 48 samples, retaining 1,909 orthogroup-level protein quantitative entries, termed protein features here. Proteome Discoverer classified 1,854, 44 and 11 of these features as High, Medium and Low confidence, respectively (Supplementary Methods). Values were log₂-transformed, and remaining missing values were sampled from N(μ − 1.8σ, (0.3σ)²), where μ and σ were the mean and sample standard deviation of all observed log₂ values in the retained matrix (seed 12345). Principal component analysis (PCA), limma and trajectory clustering used this 1,909 × 48 matrix. Functional analyses used their defined annotation-matched or cross-species-comparable subsets. We assessed sensitivity using alternative imputation parameters and seeds, complete-observation subsets and an analysis retaining missing values. Supplementary Table S11 reports missingness by pool and observation support by species and day.

### 2.5 PCA and linear modelling

PCA was performed on the centred matrix without scaling features to unit variance. Species-day centroids were evaluated in PC1–PC2 and across all 47 non-zero principal components. Distances across all 47 components preserve Euclidean distances in the centred 1,909-protein feature space. Differential abundance used R 4.3.3 and limma 3.58.1 [29] with a no-intercept design representing all 16 species-day groups. Temporal divergence was evaluated with a seven-degree-of-freedom omnibus test of the species-by-time interaction and with species-by-time interaction contrasts for each adjacent interval from D1–D2 through D7–D8. Primary interaction effects were defined as *T. emma* change minus *T. occipitalis* change. Cross-scale analyses compared the mean D5–D8 abundance between species, the species difference in change from the D1–D3 mean to the D5–D8 mean, and the species difference in net change from D1 to D8. Within-species late-versus-early and D1-versus-D8 estimates were used to decompose the interaction effects. A D3–D5 summary combined the D3–D4 and D4–D5 interaction estimates and was treated as a dependent summary. Benjamini–Hochberg (BH) adjustment was applied separately across 1,909 features for the omnibus test and each adjacent-interval contrast, and jointly across the three cross-scale contrasts (5,727 tests) [30]. Each within-species decomposition and the dependent D3–D5 summary used a separate 1,909-feature family. Supplementary Table S2 also reports pooled adjustment across adjacent contrasts and separate adjustments for each cross-scale contrast. We assessed each pool’s influence on the *T. emma* D4 and D8 centroids in the fixed PCA basis.

Cross-day comparisons evaluated all 64 pairs of species-day centroids in the full quantitative space and compared adjacent-change vectors across all 49 pairs of intervals using cosine similarity. Eight focal comparisons paired *T. emma* D4–D5 through D7–D8 with *T. occipitalis* D2–D3 and D3–D4. Per-feature contributions separated the abundance difference at a given pair of days, the relative distance advantage of *T. occipitalis* D3 over other days, and agreement between adjacent changes. Subset, preprocessing and leave-one-pool-out analyses assessed sensitivity. Definitions and complete results are provided in Supplementary Methods, Supplementary Figs. S4–S6 and Supplementary Table S12.

### 2.6 Temporal trajectory clustering

For each retained protein feature, log₂ abundances were averaged across the three pools within each species-day group. The resulting 16 means were standardized by subtracting their joint mean and dividing by their sample standard deviation. Mfuzz 2.62.0 [31] was run with c = 10, m = 1.25 and seed 123. Membership coefficients describe association with each profile; maximum membership assigned each feature to C1–C10, and membership ≥ 0.5 defined a parallel high-membership view. We evaluated c = 4–20 with 30 initializations per resolution. Compactness, separation and reproducibility metrics favoured c = 4–8. We used c = 10 to examine finer differences in timing, including the early ribosome-enriched peak in C1 and the later rise of the spliceosome-associated C4 profile in *T. occipitalis*. Comparisons with c = 6 and c = 9 assessed how group composition changed with resolution. A profile matching C1, with the early *T. emma* rise, the D3 peak and enrichment for translation and ribosome annotations, was also recovered at c = 6 and c = 9 (Supplementary Tables S4 and S5). Fixed-c = 10 analyses combined 11 imputation inputs with five initialization seeds. Cluster centres are weighted means of standardized profiles, with weights equal to membership raised to m. Clustering details are in Supplementary Methods and Supplementary Tables S4 and S11. Functional results for each profile are in Supplementary Tables S5 and S9.

### 2.7 ORA and ranked-list GSEA

For each C1–C10 maximum-membership foreground, over-representation analysis (ORA) used the annotation-matched subset of the 1,909-protein universe and the hypergeometric test. Fold enrichment was calculated as FE = kN/(nM), where k is foreground overlap, n is the annotation-mapped foreground size, M is the background overlap and N is the annotation-mapped background size. Gene Ontology (GO) biological process, molecular function and cellular component, and KEGG were analysed as separate annotation collections [32,33]. Eligible terms contained 5–500 background proteins. Benjamini–Hochberg correction pooled clusters and terms within each collection, membership layer and clustering resolution; reporting required q < 0.05 and at least two foreground proteins. Gene-set enrichment analysis (GSEA) used a separate complete protein list for each contrast, ranked by its moderated t statistic from the 16-group limma model in Section 2.5, with accession order resolving ties. Each list was analysed in decreasing statistic order using fgsea 1.28.0 via fgseaMultilevel (term size 15–500, eps = 0, scoreType = std, gseaParam = 1, nproc = 1) [34]. Within each collection, Benjamini–Hochberg correction pooled the ten primary contrasts separately from the five within-species and dependent-summary contrasts. Direction was interpreted from the normalized enrichment score together with the corresponding contrast definition. Supplementary Table S6 reports the complete GSEA results and flags 62 term–contrast records with unavailable test statistics. As an exploratory complement, we compared the median signed log₂ change of proteins annotated to each GO term with that of all other GO-mapped proteins among the 1,729 cross-species-comparable orthogroups (1,534 with GO assignments) across 24 contrasts, and assessed sensitivity to inter-protein correlation with rank-based CAMERA in limma [35]. Procedures, sign conventions and settings are described in Supplementary Methods, and results are reported in Supplementary Fig. S3 and Supplementary Tables S8 and S10.

## 3. Results

### 3.1 Proteomes change most between D1 and D2 and remain distinct at D8

PCA, temporal modelling and clustering used the same matrix of 1,909 protein features and 48 samples, with three pools per species and day. Of the quantified orthogroups, 1,729 were cross-species-comparable and 180 were species-restricted (Supplementary Table S1).

PC1 and PC2 explained 43.03% and 12.42% of variance, respectively (55.44% combined). Species-day centroids followed distinct trajectories (Fig. 1B). The largest adjacent PC1–PC2 displacement was *T. emma* D1–D2 (179.10), followed by *T. emma* D4–D5 (99.76); *T. emma* and *T. occipitalis* D3–D4 displacements were 62.19 and 47.89 (Supplementary Table S3). D1 centroids were close in PC1–PC2 (distance 8.74), but their distance across all 47 PCs was 106.75. Separation remained substantial at D8 (PC1–PC2 distance 131.45; all-PC distance 158.40). The same-day distances are shown in Fig. 1C.

The first three principal components explained 63.8% of total variance (Supplementary Fig. S4G). They accounted for 16.4–27.5% of the squared distance for the four *T. emma* D5–D8 comparisons with *T. occipitalis* D3 (Supplementary Fig. S4P). In this projection, *T. emma* D6–D8 were each closer to *T. occipitalis* D2 than to D3 (Supplementary Table S12).

For each *T. emma* centroid at D5–D8, D3 was the closest of the sampled *T. occipitalis* days in the full quantitative space (Fig. 1E). The next-closest day was 9.8–28.3% farther away. Supplementary Fig. S4Q breaks down the squared-distance advantage of D3 over D2 or D4 by PC. D3 remained closest across feature subsets, preprocessing inputs and pool deletions (Supplementary Table S12). The myotrophin-like and NT5C2-like features supported the D3 ranking and were observed in all 21 pools used in the support analysis (Supplementary Table S12). Their *T. emma* D6 and D5 means, respectively, were about 0.08 log₂ units from the *T. occipitalis* D3 means. Both features declined after earlier *T. emma* peaks and rose from D2 to D4 in *T. occipitalis* (Fig. 1F and Supplementary Fig. S6A). Three of the eight focal interval comparisons had negative whole-profile cosine similarities throughout the sensitivity analyses. The other five were near zero and sometimes changed sign (Supplementary Fig. S5D and Supplementary Table S12). GSTZ- and IGBP1-family features increased from D5 to D6 in *T. emma* and from D3 to D4 in *T. occipitalis* (Supplementary Fig. S6J, K).

In the fixed PCA basis, leave-one-pool-out analysis showed that the position of the *T. emma* D4 centroid was sensitive to individual pools, with more localized effects at D8 (Supplementary Table S3). Across all 47 components, D1–D2 was the largest adjacent-day displacement in each species (Fig. 1D).

### 3.2 Temporal abundance differences vary across intervals

The median absolute difference between the two species’ adjacent-day changes was largest at D1–D2 (3.28 log₂ units), followed by D3–D4 (2.22) and D4–D5 (1.98). This order was also observed for the 1,263 features estimable in all seven intervals without imputation (Supplementary Table S2). The species-by-time interaction was significant for 1,827 of 1,909 features at BH-adjusted P < 0.05. With BH adjustment applied separately across 1,909 features for each adjacent-day contrast, 1,157, 738 and 618 features met the adjusted P < 0.05 threshold at D1–D2, D3–D4 and D4–D5, respectively (Fig. 2A). The corresponding counts among the 1,729 cross-species-comparable features were 1,055, 656 and 573 (Supplementary Table S2). D1–D2 had the most significant features across missing-value treatments (Supplementary Table S11). Among the significant effects, the change in *T. emma* minus the change in *T. occipitalis* was positive for 1,022 of 1,157 features at D1–D2 and negative for 694 of 738 at D3–D4 and 541 of 618 at D4–D5 (Fig. 2C).

**Figure 2.**
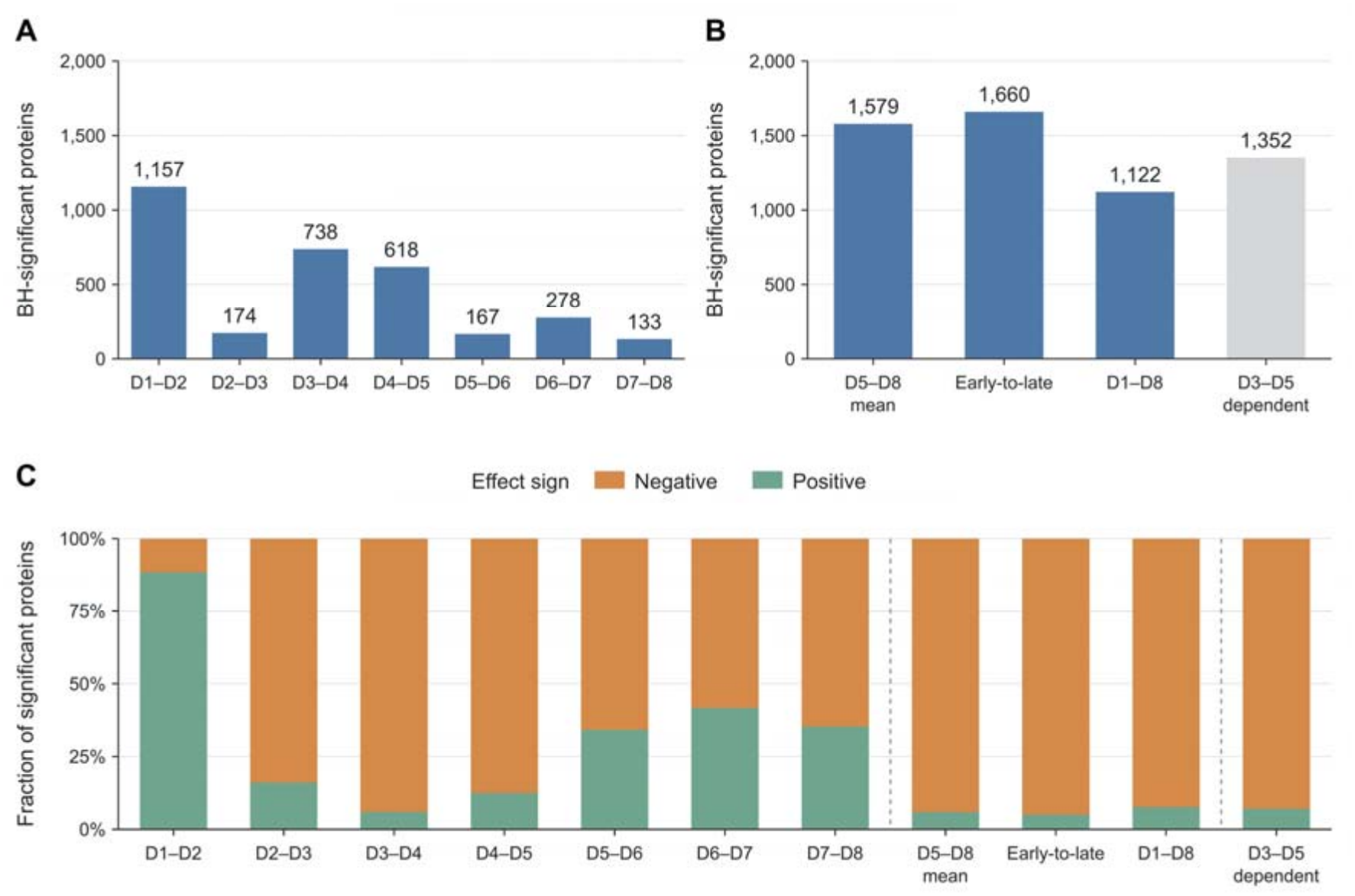
Species-by-time differences in abundance across 1,909 quantified protein features. A single linear model representing 16 species-day groups supports a seven-degree-of-freedom omnibus test of the species-by-time interaction (1,827 of 1,909 proteins at BH-adjusted P < 0.05). (A) Numbers of proteins passing Benjamini–Hochberg correction are shown for the seven adjacent-day species-by-time contrasts. (B) Significant-protein counts are shown for three cross-scale contrasts; the D3–D5 summary is displayed separately because it is a dependent combination of adjacent contrasts. (C) Positive and negative estimated effects summarize contrast direction. Multiple testing was controlled within the predefined contrast families. TE, *Teleogryllus emma*; TO, *Teleogryllus occipitalis*.

In the joint 5,727-test family, mean abundance over D5–D8 was higher in *T. occipitalis* for 1,485 of the 1,579 significant features (Fig. 2B, C). This direct comparison of abundance is sensitive to the choice of representative sequences (Section 4.4). The change from the D1–D3 mean to the D5–D8 mean was greater in *T. occipitalis* for 1,575 of 1,660 significant features, and the D1–D8 net change was greater in that species for 1,036 of 1,122. The dependent D3–D5 summary, formed by combining the D3–D4 and D4–D5 interaction estimates, contained 1,352 significant features. Supplementary Table S2 provides complete estimates and alternative adjustments.

### 3.3 Ten profiles summarize heterogeneous temporal changes

The ten profiles contained 85–278 features under maximum-membership assignment and 52–198 at membership ≥ 0.5 (Fig. 3B and Supplementary Table S4). C1, C3, C4, C5 and C8 rose early and then declined in *T. emma*. Their profiles varied in timing and amplitude in *T. occipitalis* (Fig. 3A). C7 displayed higher early *T. emma* abundance with increasing later *T. occipitalis* abundance. C9 and C10 showed stronger accumulation in *T. occipitalis*. C2 remained relatively elevated in *T. emma* after its early increase, whereas C6 combined an early decrease in *T. emma* with earlier accumulation in *T. occipitalis*. In C1, C3, C4, C5 and C8, the median TE-minus-TO change was positive at D1–D2 and negative at D3–D4 and D4–D5 (Fig. 3C).

**Figure 3.**
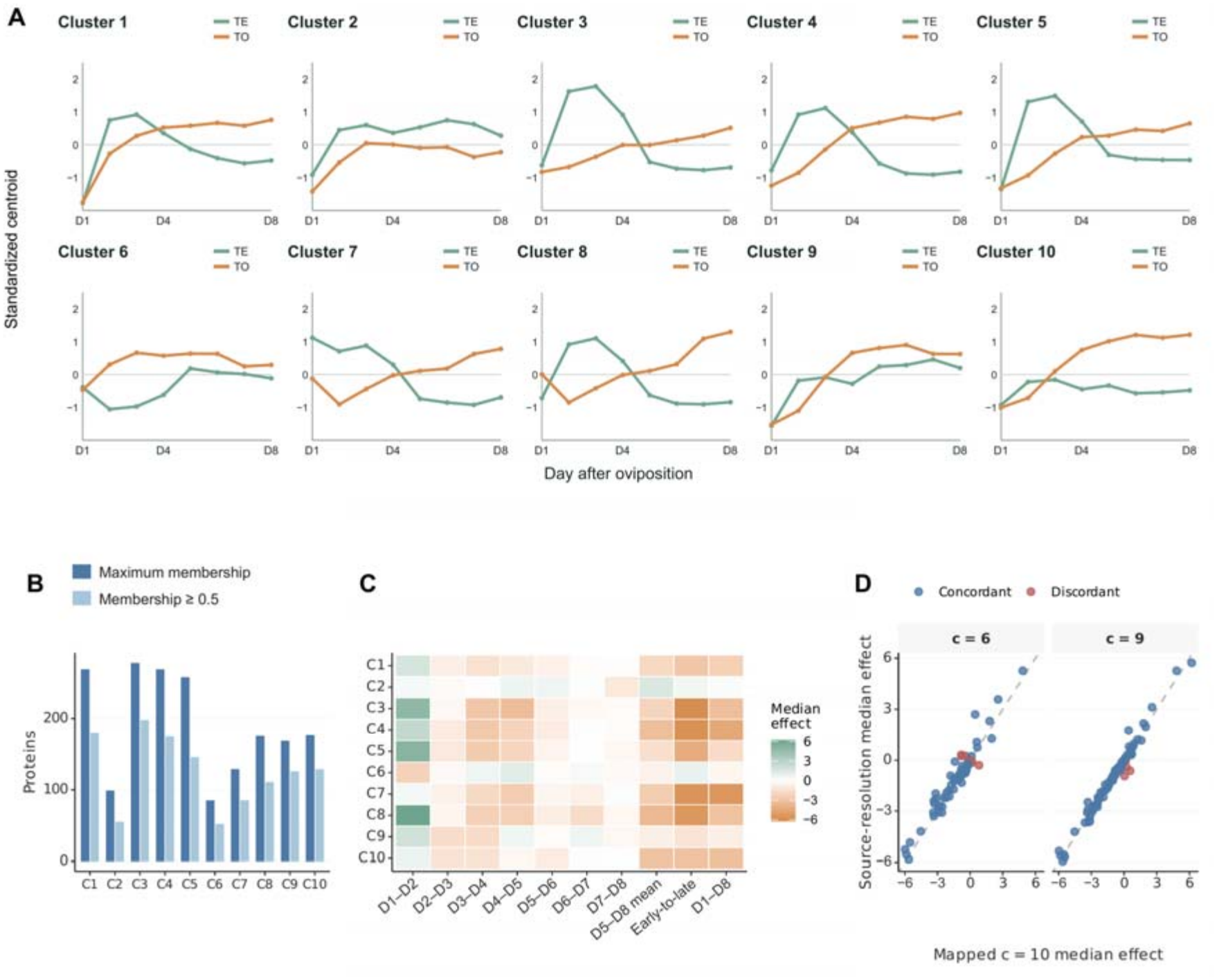
Temporal profiles and comparative effect estimates. (A) Centres of the ten fuzzy clusters, with TE in green and TO in orange in each panel. For each feature, the 16 species-day log₂ means were standardized jointly; zero is their mean and one unit is their sample standard deviation. Centres are membership-weighted profiles, with membership raised to m = 1.25. (B) Feature counts under maximum-membership assignment and membership ≥ 0.5. (C) Median estimated effects on the log₂-abundance scale for adjacent-day and cross-scale comparisons. (D) Median effects by contrast for c = 6 or 9 versus mapped c = 10 clusters. Colour marks sign agreement. TE, *Teleogryllus emma*; TO, *Teleogryllus occipitalis*.

Several profiles changed composition across resolutions (Supplementary Table S4). Fig. 3D compares median effects for the mapped clusters using maximum-membership assignments. Across 55 combinations of imputation input and initialization at c = 10, the matched C1 profile retained its early *T. emma* rise, D3 peak and subsequent decline. Maximum-membership assignments were more variable, with up to 656 of 1,909 features changing assignment and a minimum adjusted Rand index of 0.501 relative to the primary solution (Supplementary Table S11).

### 3.4 Functional annotations differ among temporal profiles

The ten profiles differed in their functional composition (Fig. 4; Supplementary Tables S5 and S9). C1 contained 57 translation-annotated and 42 ribosome-annotated proteins, with fold enrichments of 2.48 and 2.91, respectively. The C1 centroid rose rapidly in *T. emma* at D1–D2, peaked at D3 and then declined. Its rise in *T. occipitalis* was more gradual. C4, enriched in RNA-splicing annotations (31 proteins, 1.85-fold enrichment), also peaked early in *T. emma* and rose later, mainly from D2 to D4, in *T. occipitalis*.

**Figure 4.**
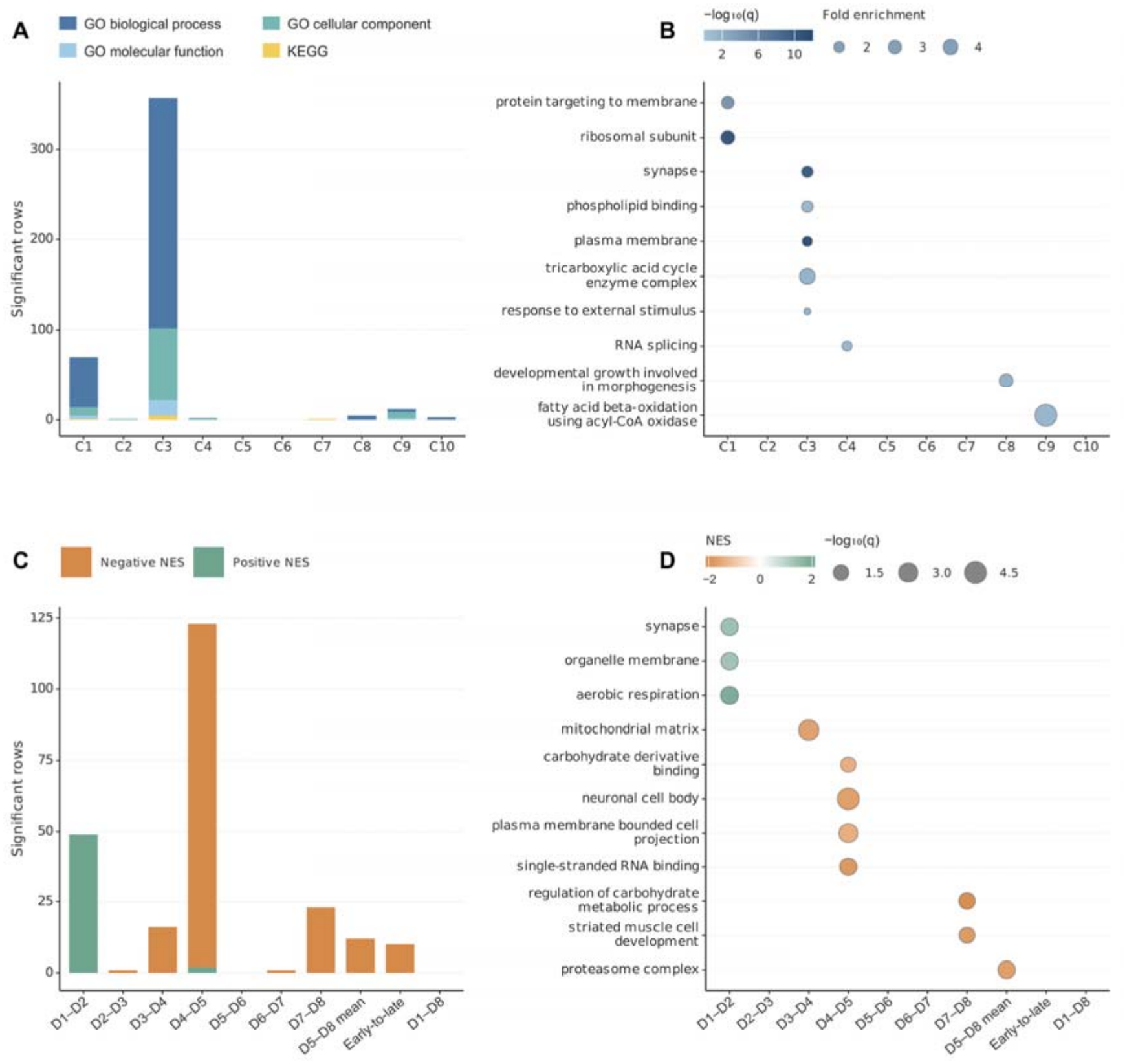
Functional annotation across the ten temporal trajectories. (A) Numbers of significant over-representation analysis (ORA) annotation rows by annotation collection and cluster. (B) Selected GO terms from ORA. Darker blue denotes larger −log₁₀(q), with the colour scale capped at 12; point size denotes fold enrichment. (C) Numbers of significant gene-set enrichment analysis (GSEA) annotation rows by temporal contrast and normalized enrichment score (NES) sign. (D) Selected GO terms from GSEA. Orange and green denote negative and positive NES, respectively; point size denotes −log₁₀(q). Each point represents one selected term-cluster record in B or term-contrast record in D. Overlapping terms and repeated contrasts are counted separately. GSEA direction follows the contrast definitions in Section 2.5. TE, *Teleogryllus emma*; TO, *Teleogryllus occipitalis*.

C3 had a broad membrane-associated composition, including plasma-membrane and cell-periphery annotations (118 and 124 proteins; fold enrichments 1.86 and 1.81). Respiration and tricarboxylic-acid-cycle enzyme-complex annotations also occurred in this profile. In C8, developmental-growth and morphogenesis-related annotations accompanied an early *T. emma* peak and pronounced late accumulation in *T. occipitalis*.

C9 showed a different pattern, with stronger later abundance in *T. occipitalis* and enrichment for extracellular space, glutathione metabolism, peroxisomal matrix and fatty-acid beta-oxidation annotations. The corresponding overlaps were 24, 8, 6 and 4 proteins. Mitochondrial-matrix GSEA was negative for the D3–D4 interaction and the dependent D3–D5 summary under the *T. emma*-minus-*T. occipitalis* sign convention (Supplementary Table S6). For D1–D2, all 49 significant GSEA term–contrast records had positive normalized enrichment scores. At D4–D5, 121 had negative scores and two had positive scores (Fig. 4C).

Functional coverage was uneven across the remaining profiles. C2 had a centriole annotation involving five proteins; C7 had a KEGG ferroptosis annotation involving five; and C10 had a methionine-salvage annotation involving four. C5 and C6 had no significant ORA terms in the primary maximum-membership analysis. Supplementary Table S9 lists all ten profiles and their annotation support.

Across 6,612 GO terms and 24 contrasts for 1,534 mapped features, none of the 158,688 tests met BH-adjusted q ≤ 0.05 when CAMERA estimated non-negative correlations among proteins within each term. Supplementary Fig. S3 shows exploratory differences in median abundance change between term members and the other mapped proteins. Its interaction contrasts use TO minus TE, opposite to the primary limma convention. Supplementary Tables S8 and S10 give the effect estimates and correlation sensitivity results.

### 3.5 Egg dimensions and representative embryonic morphology

The D1–D8 photographs show the external appearance of eggs from both species (Supplementary Fig. S1). An elongated internal shadow was visible in *T. occipitalis* from D6 and was clearest at D8. Internal structures were less clearly resolved in *T. emma* after D4. In the separate size series, daily mean width and projected area were higher on each of D5–D8 than on any of D1–D4 in *T. occipitalis*, and higher on each of D7–D8 than on any of D1–D6 in *T. emma* (Supplementary Fig. S2 and Supplementary Table S13). In *T. occipitalis*, width and area were 0.606 mm and 1.331 mm² at D4 and reached 0.826 mm and 2.034 mm² at D7 before both declined at D8. In *T. emma*, the corresponding means rose from 0.607 mm and 1.593 mm² at D6 to 0.796 mm and 2.234 mm² at D8.

In whole-egg fluorescence images, scattered puncta extended along the egg in both species at D2 (Fig. 5A).

**Figure 5.**
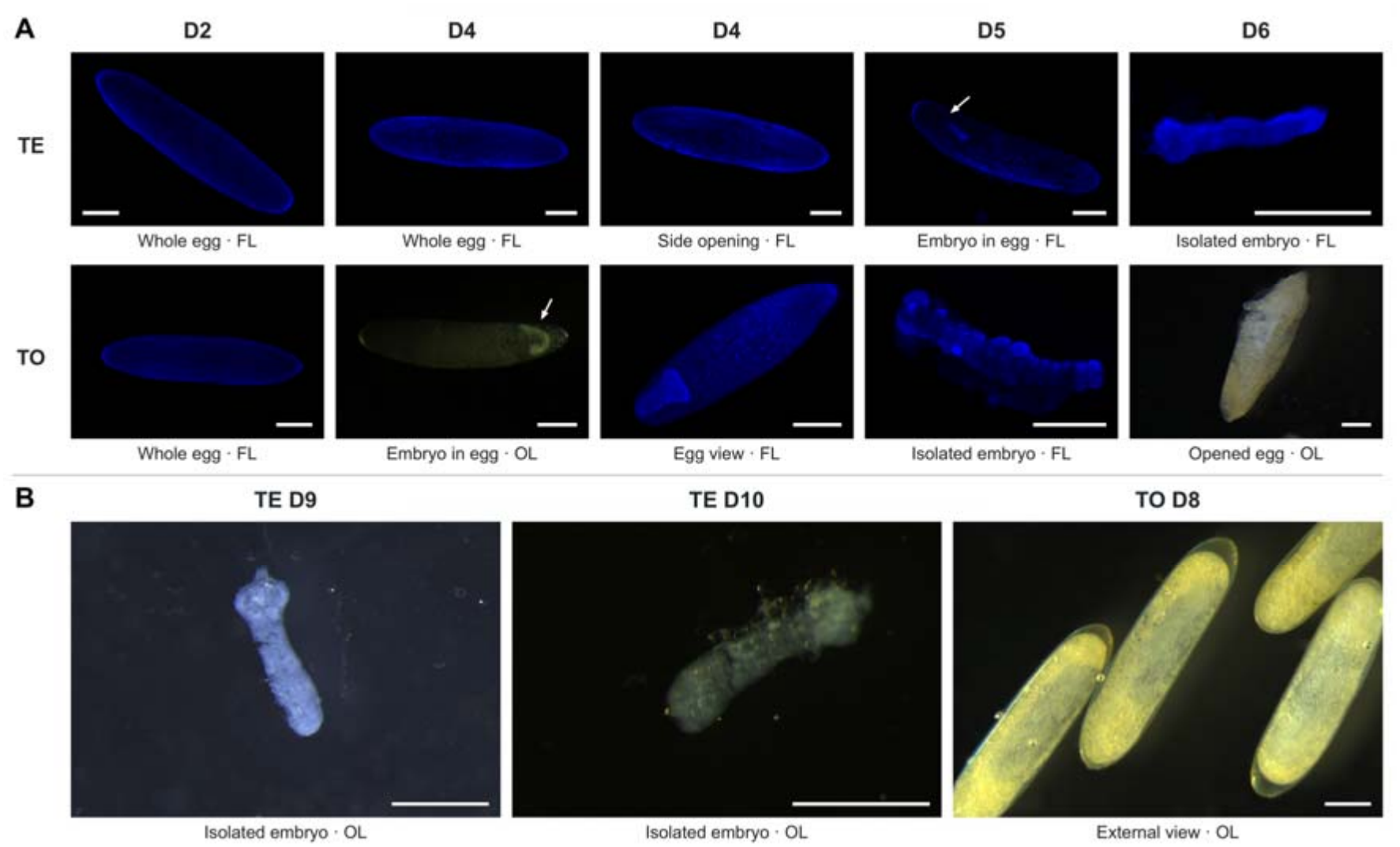
Embryo morphology by day after oviposition in *Teleogryllus emma* (TE) and *Teleogryllus occipitalis* (TO). (A) TE (top) and TO (bottom) at D2, D4, D5 and D6. The two D4 columns show different preparations or views of each species. Arrows mark the partly coiled TO embryo at D4 and the position of the TE embryo at D5. (B) Isolated TE embryos at D9 and D10 and an external view of TO eggs at D8. The TE D10 specimen is partly obscured. FL, fluorescence. OL, ordinary light. Each scale bar represents 500 µm.

In *T. occipitalis*, a partly coiled embryo at D4 gave way to paired, rounded limb buds on the isolated D5 embryo and longer appendages visible through the opening in the D6 egg. In *T. emma*, the D4 preparations showed no clear continuous embryonic outline, but localized fluorescence marked the embryo at D5, and the isolated D6 embryo had an elongated outline with broadened ends (Fig. 5A). The outline of the isolated *T. emma* embryo at D9 and the visible part of the D10 specimen resembled that at D6. An external view of *T. occipitalis* eggs at D8 is shown alongside these later specimens (Fig. 5B).

## 4. Discussion

### 4.1 Early divergence between D1 and D2

Between D1 and D2, the two species differed most in how much their protein abundances changed. D1 included eggs laid over approximately 12 h, so differences in the timing of cleavage or blastoderm formation could shift an early abundance peak into different sampling intervals. Maternal protein supply is another possible source of divergence. Earlier translation of stored transcripts or longer persistence of inherited proteins in one species could alter the protein pool available to its embryo during these first two days.

### 4.2 Translation machinery and diapause preparation

In *Dianemobius nigrofasciatus*, changes in RNA abundance and chromatin accessibility accompany maternally programmed embryonic diapause [20]. Proteins inherited by an egg may outlast their transcripts, but this could not be tested with whole-egg protein data alone. In *T. emma*, the rise and subsequent decline of ribosome-associated proteins around D3 suggest that the embryo may have its largest relative supply of these proteins early in development, before the elongated embryos with broadened ends observed from D6 in the morphological series.

The ribosome- and translation-enriched C1 profile rose to a D3 peak and then declined in *T. emma*. In *T. occipitalis* the same proteins accumulated more gradually, and the spliceosome-associated C4 profile rose later than in *T. emma*, mainly from D2 to D4. One hypothesis is that *T. emma* builds up components of the translation machinery early in preparation for diapause, whereas directly developing embryos continue to accumulate proteins involved in translation and RNA processing as organs take shape.

Cell-periphery proteins in C3 peaked early in *T. emma*, whereas growth- and morphogenesis-associated proteins in C8 accumulated late in *T. occipitalis*, when appendages were already visible. In *Drosophila* embryos, endocytic and recycling traffic contribute to cellularization and to changes in cell shape during morphogenesis [36,37]. The contrasting timing of C3 and C8 could reflect successive demands on membrane trafficking as embryonic tissues form and expand.

Respiratory and tricarboxylic-acid-cycle complexes belonged to the early C3 profile, while extracellular, peroxisomal and glutathione-related proteins followed the later C9 rise in *T. occipitalis*. In *Allonemobius socius*, diapause interrupted the developmental rise in oxygen consumption without an acute drop at arrest [38]. In *T. emma*, oxygen consumption and nucleotide triphosphate pools declined after diapause began [39]. Measuring respiration near the early C3 peak and redox state during the later C9 rise would test whether these trajectories reflect physiological changes.

### 4.3 Later proteome similarity and embryonic morphology

In the full quantitative space, *T. occipitalis* D3 was the nearest sampled reference for every *T. emma* centroid from D5 to D8. A difference in the timing of developmental events (heterochrony), including slower progression towards arrest in *T. emma*, could preserve some early abundance patterns as *T. occipitalis* proceeds through morphogenesis. Yet the three-component projection gave a different nearest day for *T. emma* D6–D8, and the focal adjacent changes were oppositely directed or weakly aligned. A fixed delay along a common trajectory therefore does not fully explain the data. The myotrophin-like and NT5C2-like features illustrate this distinction. Each reached similar abundances on particular days after following different trajectories (Fig. 1F and Supplementary Fig. S6A).

In *T. occipitalis*, the rounded limb buds at D5 and longer appendages at D6 resemble successive landmarks described in *Gryllus bimaculatus* [40] (Fig. 5A). Earlier measurements documented temperature-dependent changes in *T. emma* egg length [16]. In our series, mean *T. emma* egg width and projected area continued to increase from D6 to D8. The D6 and D9 isolated embryos and the visible part of the D10 specimen shared a similar overall outline, consistent with the dumbbell-shaped form previously described for *T. emma* [17] (Fig. 5A, B).

### 4.4 Limitations

Under common rearing conditions, the Koganei *T. emma* and Amami Oshima *T. occipitalis* populations differed in both species and geographic origin. Their trajectories can therefore reflect developmental rate and population history as well as diapause programming. Diapause status is inferred from the reported egg diapause of this univoltine species at 25 °C [15,17] and from independent embryo observations at D6, D9 and D10. The available records contain no diapause or hatching rates from a parallel cohort of the proteomic batches. A within-species comparison with verified developmental outcomes would isolate the association with diapause more closely.

All 1,729 shared quantified orthogroups were represented by *T. occipitalis* sequences, so peptides differing in *T. emma* may have been harder to detect. Comparing changes over time cancels a detection difference for a given protein that is constant on the log₂ scale. Direct comparisons of abundance retain it, including the D5–D8 species mean differences and same-day or cross-day centroid distances. Thus a nearest day describes similarity on the measured protein scale, with an unknown contribution from sequence choice, and does not establish a stage match. Abundance changes of individual proteins were not confirmed by an independent method such as immunoblotting, for which few antibodies are available for crickets. Our main conclusions rest on profile-level patterns, and the proteins named here should be regarded as candidates.

Whole-egg extracts combine embryo and yolk. With 250 ng of peptide per injection and Total Peptide Amount normalization, faster yolk consumption in directly developing eggs could increase the relative abundance of non-yolk proteins even if their amounts per egg stayed constant. These measurements describe the net result of synthesis, turnover and changing tissue proportions. The independent size series likewise describes the ten eggs present per species each day. Deteriorated eggs were replaced, and incomplete replacement records limit the precision with which the onset of widening can be dated.

## 5. Conclusions

The largest difference in day-to-day protein accumulation occurred between D1 and D2. By D3, the ribosome-enriched profile had peaked in diapause-prone *T. emma* and was still rising in directly developing *T. occipitalis*. Although the *T. emma* D5–D8 proteomes most closely resembled *T. occipitalis* D3 across all quantified features, changes around those days were weakly aligned or opposed. These differences were observed between one population of each species and may reflect population history as well as species identity or diapause. Following embryos of one species to verified developmental outcomes would test whether the early difference in protein accumulation precedes the slowing of morphogenesis.

## Supporting information

Supplementary_Table_Guide

Source_data_Cross_day_cell_means

Source_data_Cross_day_pool_values

Source_data_Embryo_calibration_metadata

Source_data_Embryo_image_panel_sources

Source_data_Embryo_microscopy_source_data

Source_data_Figure_1B_PCA_centroids

Source_data_Figure_1B_PCA_scores

Source_data_Figure_1C_interspecies_distance

_Source_data_Figure_1D_adjacent_displacement

Source_data_Figure_1E_cross_day_distances

Source_data_Figure_2_omnibus_summary

Source_data_Figure_2A_adjacent_counts

Source_data_Figure_2B_cross_scale_counts

Source_data_Figure_2C_sign_composition

Source_data_Figure_3A_c10_centroids

Source_data_Figure_3B_membership_counts

Source_data_Figure_3C_cluster_estimand_atlas

Source_data_Figure_3D_resolution_sensitivity

Source_data_Figure_4A_ORA_significant_row_counts

Source_data_Figure_4B_ORA_context_representatives

Source_data_Figure_4C_GSEA_significant_row_counts

Source_data_Figure_4D_GSEA_context_representatives

Source_data_P3_DIRECTIONAL_GO_CONTEXT_ALL_v003

Source_data_P3_DIRECTIONAL_GO_CONTEXT_Q05_v003

Source_data_Protein_abundance_group_summary

Source_data_Supplementary_Figure_S2_daily_summary

Source_data_Supplementary_Figure_S2_egg_day_measurements

Source_data_Supplementary_Figure_S3_plot_data

Supplementary_materials_reading_guide

## Ethics statement

This study did not involve human participants, human data or human biological material. The research used the invertebrate insects *Teleogryllus emma* and *T. occipitalis*; no vertebrate animals were involved. The institutional regulations on animal experiments apply to experiments using live mammals, birds and reptiles. Experiments with insects are outside the scope of these regulations, and approval from the institutional animal experiment committee was therefore not required.

## Declaration of generative AI and AI-assisted technologies in the manuscript preparation process

During the preparation of this work the authors used generative AI tools from OpenAI and Anthropic for language editing, translation assistance and code drafting. Consensus was used for literature discovery. After using these tools, the authors reviewed and verified the analyses, interpretation, citations and manuscript text and take full responsibility for the content. No generative image tools were used.

## Data availability

The mass spectrometry proteomics data have been deposited to the ProteomeXchange Consortium via the MassIVE partner repository with dataset identifier PXD079322 and MassIVE accession MSV000102063. The deposit includes raw Thermo RAW files, processed Proteome Discoverer outputs, processed LFQ matrices, the orthogroup-level search database, source protein FASTA files, sample metadata and search-parameter files. The matrices, contrast definitions, clustering and functional-analysis results used in this manuscript are provided in Supplementary Tables S1–S14, Supplementary Methods and the accompanying source data. The source JPEGs displayed in Fig. 5, panel mappings and scale records accompany the image source data.

## FASTA and search-database resources

The final orthogroup-level search database and its source protein FASTA files accompany the proteomics deposit for search-database reproducibility. The *T. occipitalis* protein resource derives from the published *T. occipitalis* genome resource [19]. The *T. emma* protein FASTA derives from an unpublished genome assembly; permission has been granted for deposition of the protein FASTA for reproducibility.

## Acknowledgements

The authors thank the members of the laboratory for assistance with insect maintenance, egg collection and helpful discussions. We thank Drs. Taishi Umezawa and Hinano Takase (Tokyo University of Agriculture and Technology) for technical support with LC–MS/MS acquisition and for advice on the proteomics workflow. We are also grateful to the laboratory staff for advice and support related to cricket genome and protein resources. Finally, we thank Dr. Makio Takeda (Kobe University) for valuable advice.

## CRediT authorship contribution statement

**Hao Pan** Conceptualization, Investigation, Methodology, Data curation, Formal analysis, Software, Visualization, Validation, Writing – original draft, Writing – review & editing.

**Naoki Takeda** Methodology, Investigation.

**Kohyoh Murata** Resources, Investigation, Methodology.

**Kosuke Kataoka** Resources, Data curation.

**Takeshi Suzuki** Conceptualization, Supervision, Project administration, Resources, Funding acquisition, Writing – review & editing.

## Supplementary table captions

**Supplementary Table S1.** Sample metadata and the unified 1,909 × 48 LFQ matrix. Supplied as a ZIP collection of CSV/TSV files with a guide and file-level checksum index. The accompanying source data (Protein_abundance_group_summary.tsv) give the mean and sample standard deviation of processed log₂ abundance for each feature and species-day group, with observed and imputed pool counts.

**Supplementary Table S2.** Definitions and complete results for the omnibus, adjacent-interval, cross-scale, within-species and D3–D5 summary contrasts, including effect estimates, uncertainty and BH-adjusted P values. Adjacent-interval significance counts are also reported by feature stratum under the original multiple-testing adjustment. Supplied as a ZIP collection of CSV/TSV files with a guide and file-level checksum index.

**Supplementary Table S3.** PCA centroid coordinates, adjacent displacements and D4/D8 influence summaries. Supplied as a ZIP collection of CSV/TSV files with a guide and file-level checksum index.

**Supplementary Table S4.** C1–C10 memberships and centroids for the 1,909 proteins, with c = 6 and c = 9 resolution-sensitivity mappings. Supplied as a ZIP collection of CSV/TSV files with a guide and file-level checksum index.

**Supplementary Table S5.** All-cluster ORA results with corrected fold enrichment and annotation-matched backgrounds. Supplied as a ZIP collection of CSV/TSV files with a guide and file-level checksum index.

**Supplementary Table S6.** Complete ranked-list GSEA results, including explicit unavailable-statistic rows. Supplied as a ZIP collection of CSV/TSV files with a guide and file-level checksum index.

**Supplementary Table S7.** Orthogroup strata, annotation coverage, term mappings and evidence supporting protein names. Supplied as a ZIP collection of CSV/TSV files with a guide and file-level checksum index.

**Supplementary Table S8.** Original exploratory direction-resolved GO results. The workbook preserves the guide, manuscript-focused terms, 2,384 Mann–Whitney records with BH-adjusted q ≤ 0.05 and contrast-level summaries. Tests use the 1,534 GO-mapped members of the 1,729 cross-species-comparable orthogroups across 24 signed contrasts. The complete 158,688-row result is supplied as a TSV. These original q values do not account for inter-protein correlation; the completed sensitivity comparison is in Supplementary Table S10.

**Supplementary Table S9.** Functional composition and temporal profiles of all ten clusters. The summary identifies the principal annotation contexts and their evidence limits; the accompanying complete primary ORA table and centroid table preserve the underlying values from Supplementary Tables S4 and S5. This table brings together the existing trajectory and enrichment results.

**Supplementary Table S10.** GO correlation-sensitivity analysis. The ZIP contains all 476,064 CAMERA records (158,688 per setting), 216 family summaries, the three-setting summary, a 144-row side-by-side comparison for the six illustrated GO terms, and implementation notes. Original Mann–Whitney effects and q values are shown alongside CAMERA results for the same 1,534-feature GO-mapped universe. The notes describe the different ranked statistics and the reference degrees of freedom: 32 for estimated correlation and an infinite-df reference for fixed correlations. A separate table documents 54 exact-centre probability normalizations, with all BH-adjusted values preserved.

**Supplementary Table S11.** Preprocessing, observed-data support and clustering sensitivity. The ZIP contains missingness counts and masks, imputation settings, geometry and limma summaries with their tested denominators, fixed-membership complete-observation profiles, 55 aligned c = 10 fits and the c = 4–20 multistart comparison. The README identifies the comparison represented by each file.

**Supplementary Table S12.** Cross-day state, direction and protein contributions. The ZIP contains all 64 state and 49 direction comparisons, per-PC and per-feature decompositions, preprocessing and pool-influence results, the 323-entry display union, the 51-entry relative-proximity support set, representative selection, annotation review and selected source checks. Signed abundance differences and relative distance advantages are reported separately.

**Supplementary Table S13.** Egg-size measurements and calibration. The ZIP provides per-egg measurements by observation day, means and sample standard deviations, ruler coordinates and scale estimates, repeated-image comparisons and finite scale/outline perturbations. Identity across days is recorded as unavailable; primary and repeated images are distinguished.

**Supplementary Table S14.** Proteome Discoverer identification evidence: protein confidence and peptide counts, peptide sequences and protein mappings, precursor charge states, and coded input-file dates for the 48 samples.

---

**Supplementary Figure S1.**
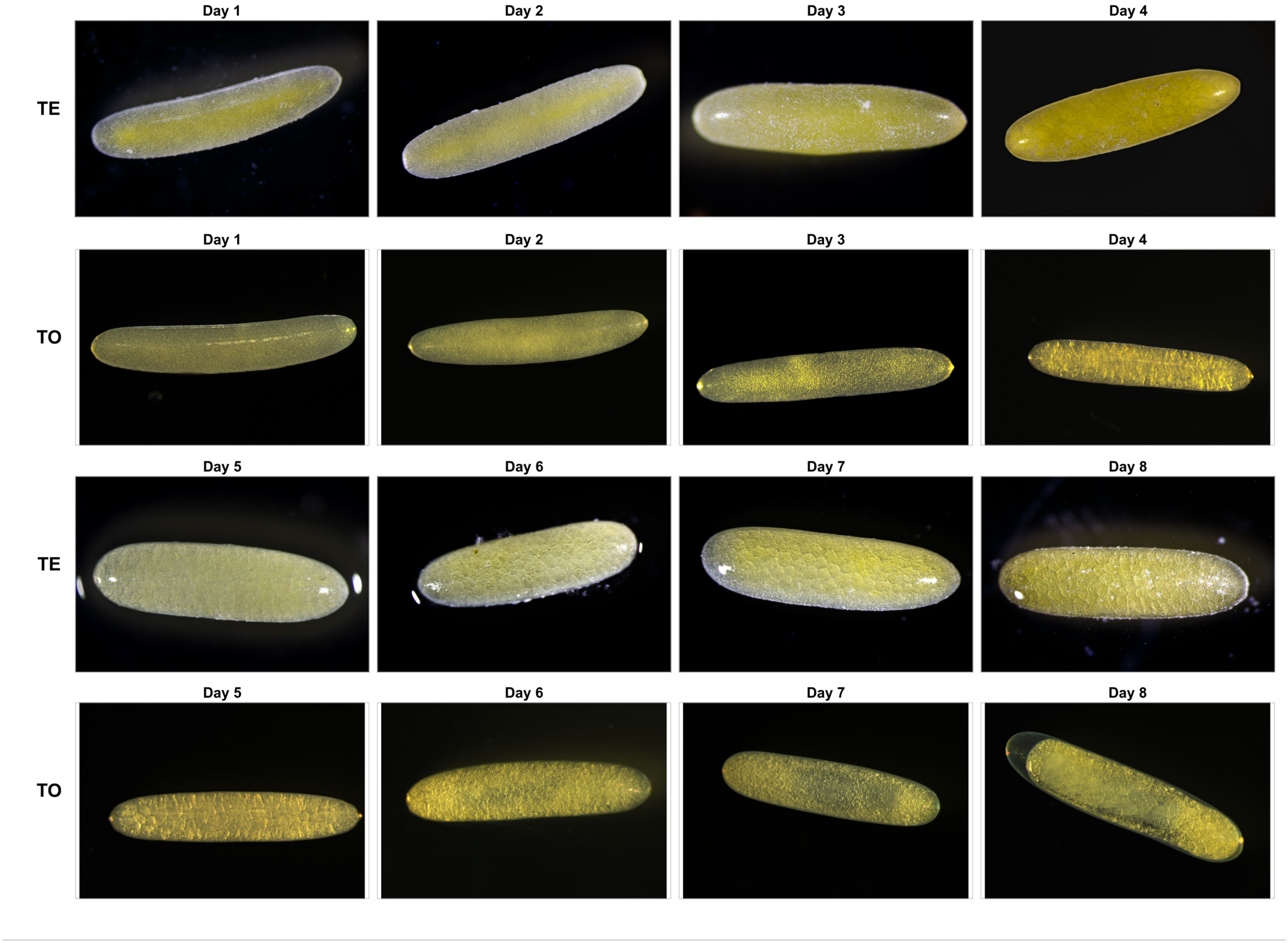
External appearance of *Teleogryllus emma* (TE) and *Teleogryllus occipitalis* (TO) eggs from D1 to D8. Columns align the species by day, with TE above TO for D1–D4 and again for D5–D8. The photographs provide qualitative observations without a common calibrated scale.

**Supplementary Figure S2.**
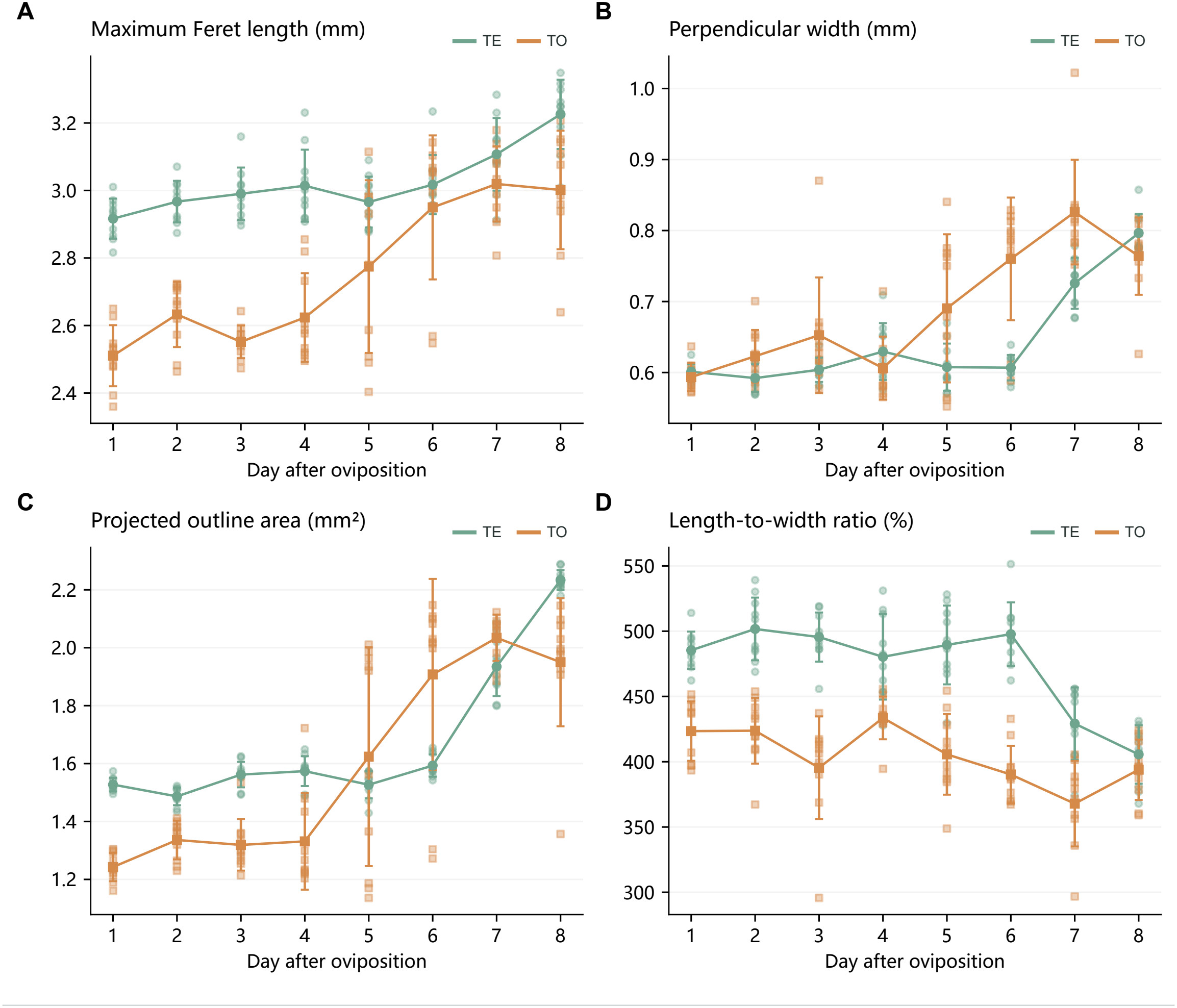
External egg dimensions in *Teleogryllus emma* (TE) and *Teleogryllus occipitalis* (TO) across eight observation days. (A) Maximum Feret length; (B) perpendicular width; (C) projected outline area; (D) length-to-width ratio (100 × length/width, %). Points show the ten eggs present each day; lines and error bars show the daily mean and sample standard deviation. Each species series followed the same group with replacement of deteriorated eggs. Egg age was assigned using the same D1–D8 schedule as for proteomics, and measurements were summarized by egg age. Millimetre rulers calibrated the two-dimensional measurements. The outlines, calibration and finite measurement perturbations are documented in Supplementary Methods and Supplementary Table S13.

**Supplementary Figure S3.**
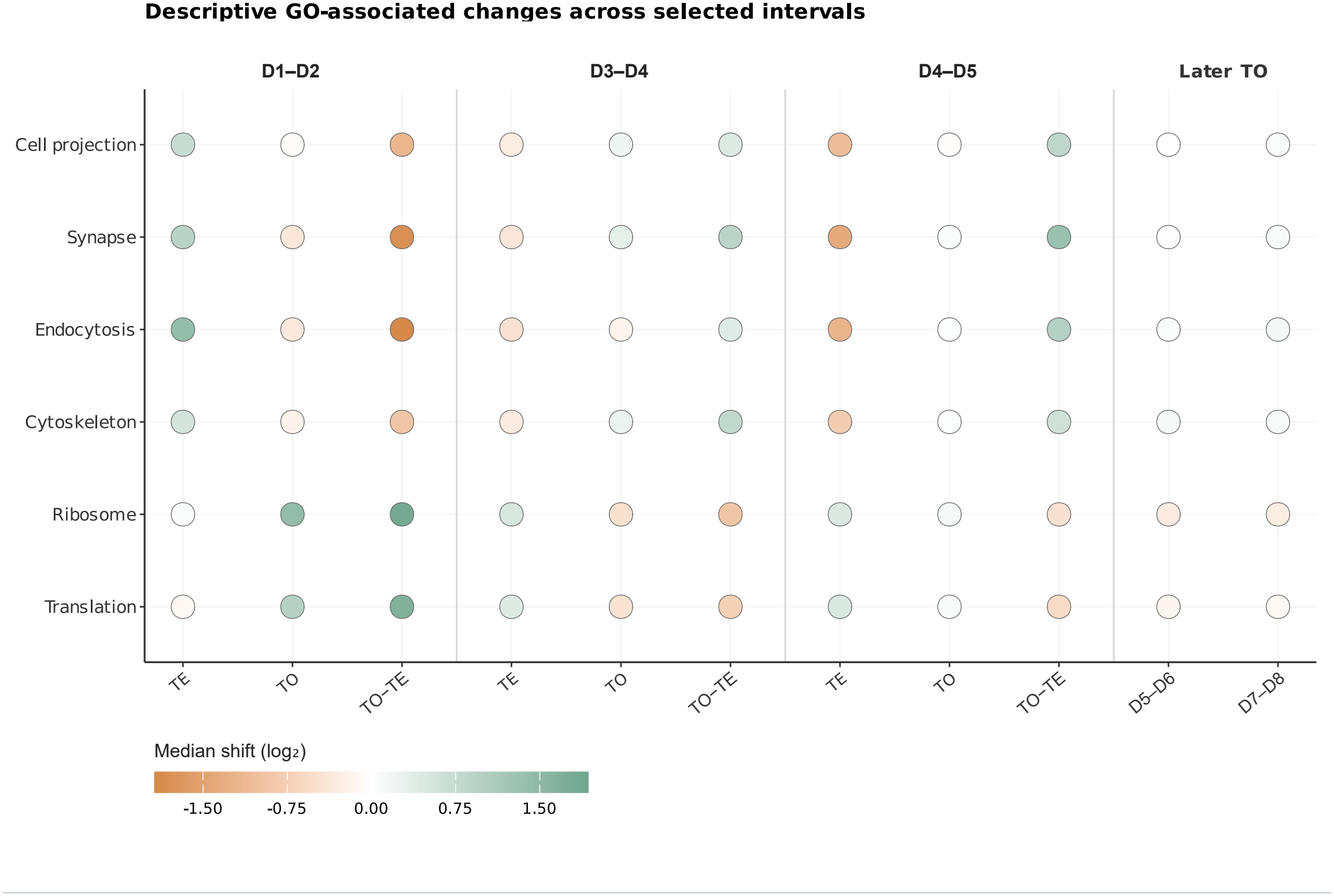
Descriptive GO-associated median shifts across selected intervals. Point colour shows the median signed log₂ change among proteins annotated to a GO term minus the median among all other GO-mapped cross-species-comparable proteins; green indicates a positive and orange a negative shift. All points have the same size and opacity; neither encodes statistical significance. TO−TE denotes TO change minus TE change for the same interval, opposite to the primary limma interaction convention. The six terms illustrate how median shifts varied across intervals. The estimated-correlation CAMERA analysis yielded no significant GO-by-contrast records at q ≤ 0.05. Original effects and full sensitivity results are supplied in Supplementary Tables S8 and S10. TE, *Teleogryllus emma*; TO, *Teleogryllus occipitalis*.

**Supplementary Figure S4.**
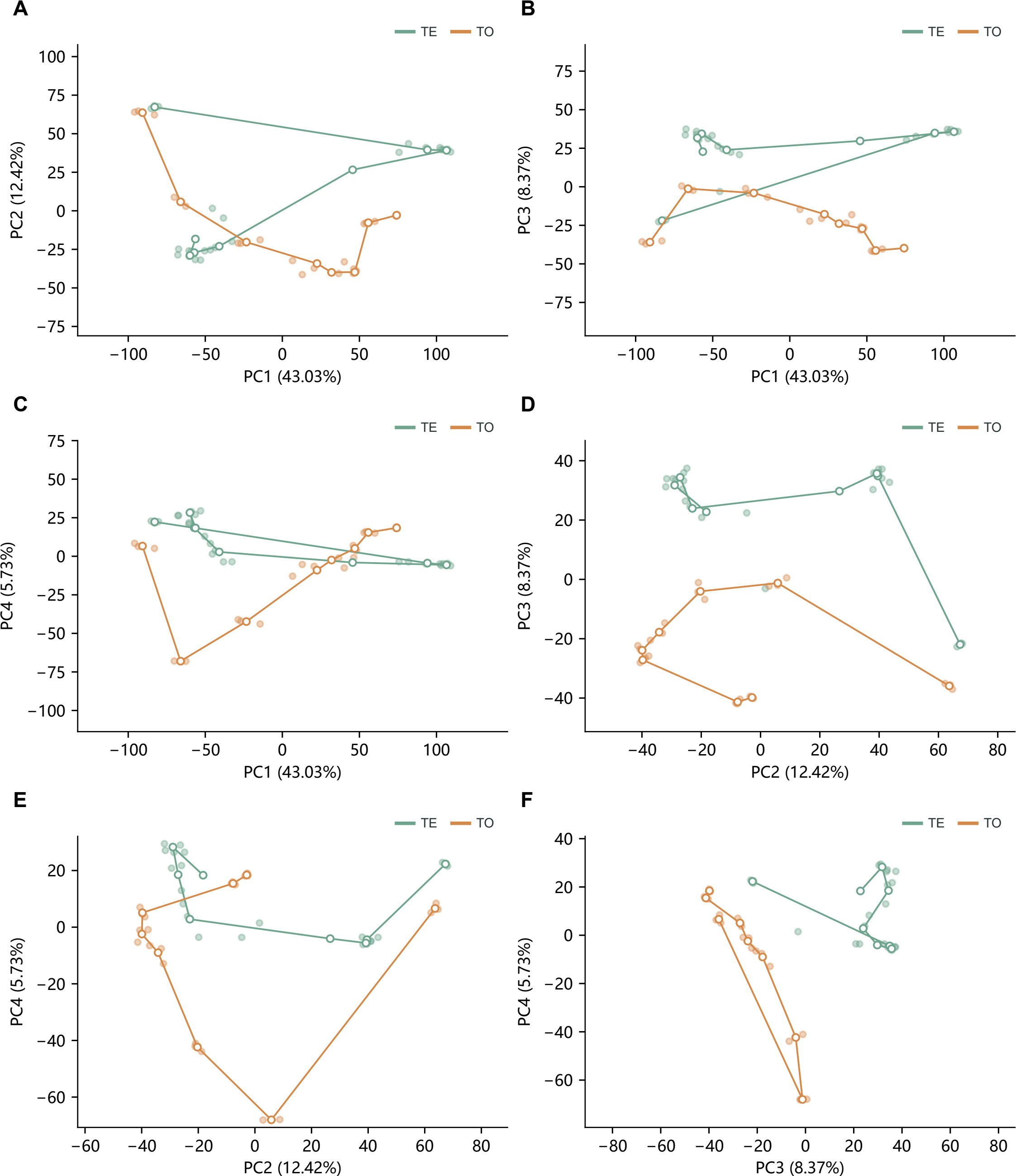
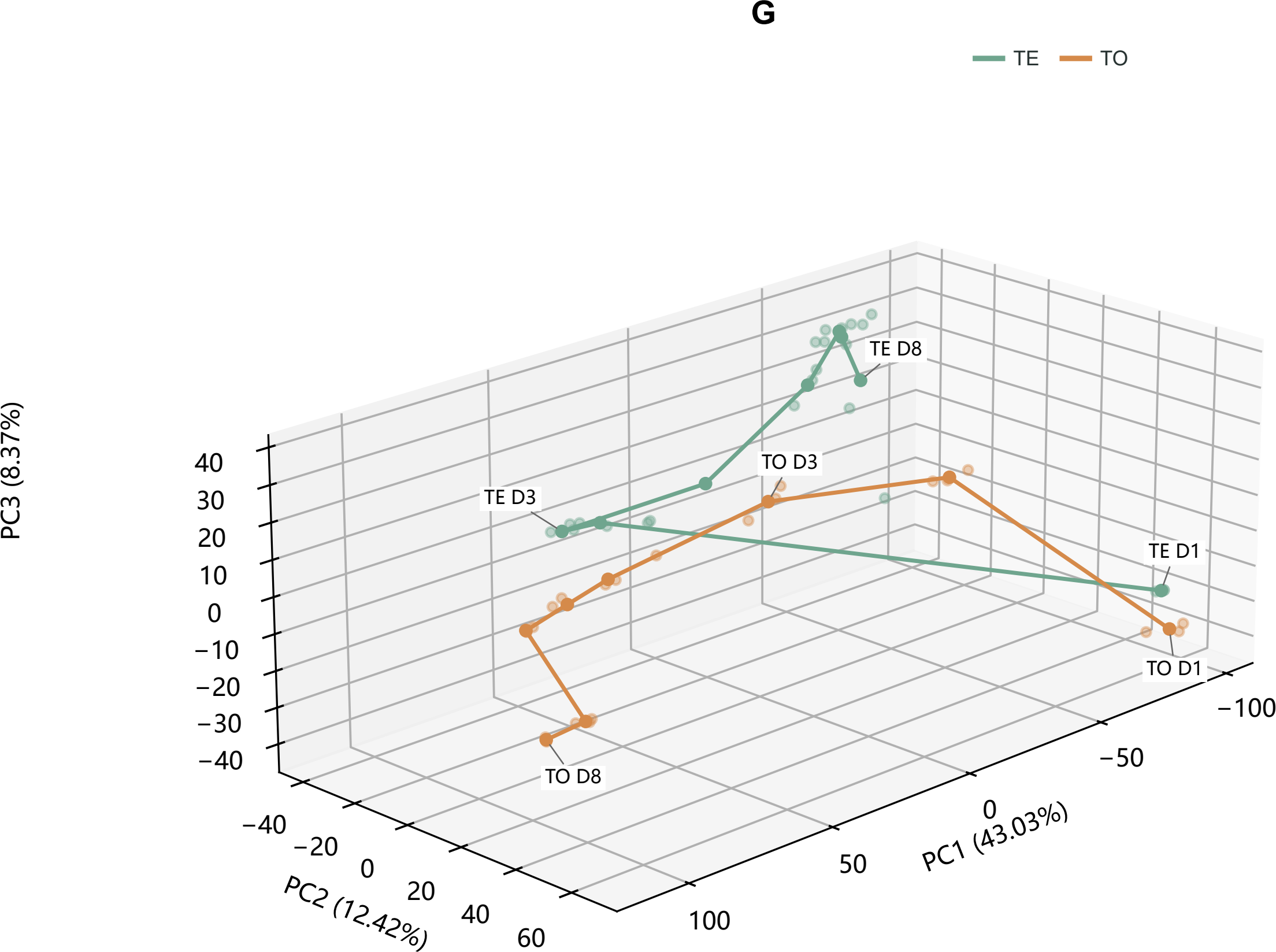
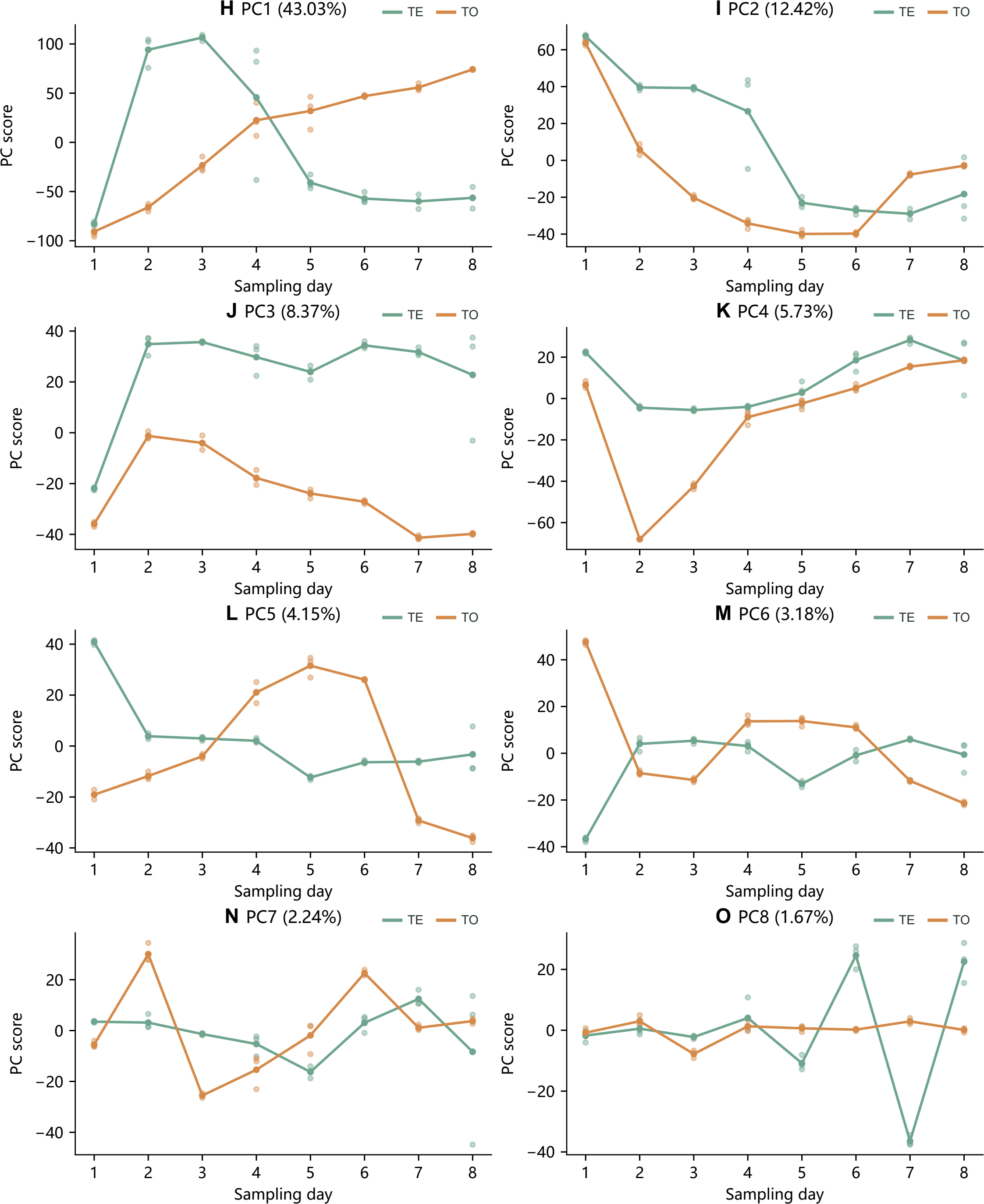
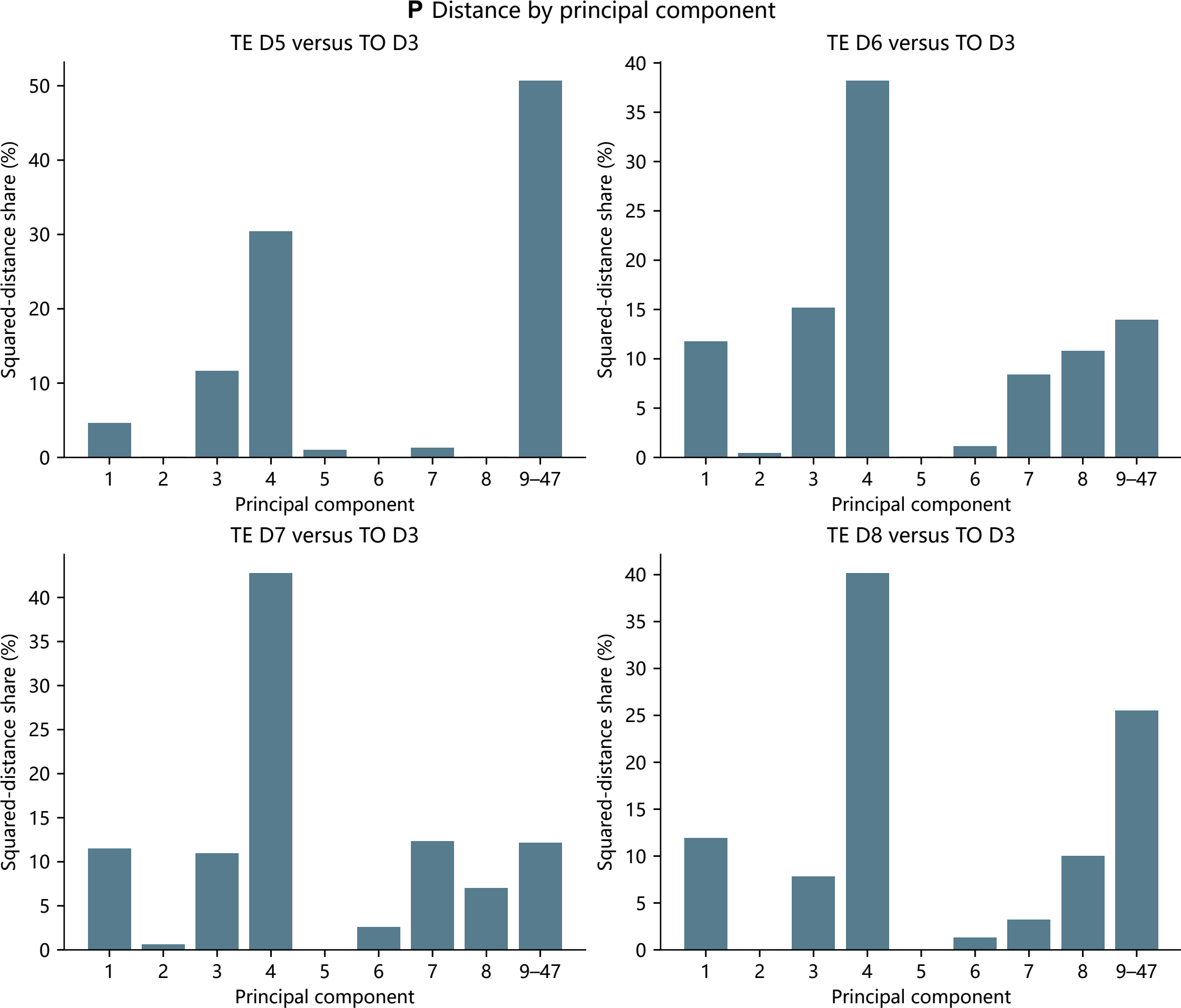
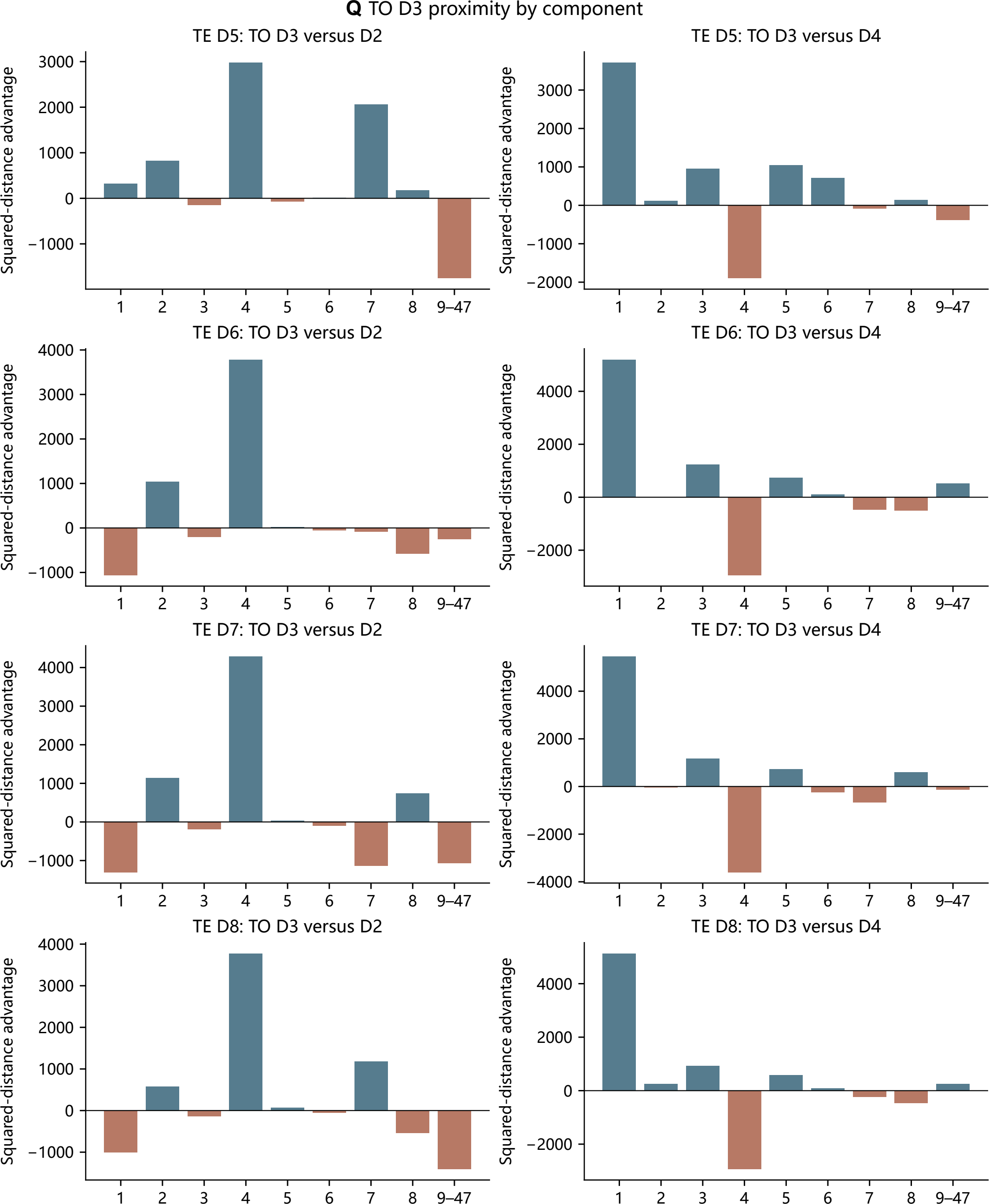
Cross-day geometry across principal components. (A–F) All pairs of PC1–PC4; small points denote pools and lines connect daily centroids. (G) PC1–PC3 projection, with D1, D3 and D8 labelled. (H–O) Daily scores on PC1–PC8. (P) Fractions of squared TE D5–D8 versus TO D3 distances attributable to each PC; PC9–PC47 are summed. (Q) Per-PC squared-distance advantages of TO D3 relative to TO D2 or D4. Positive bars (blue) favour D3, negative bars (brown) D2 or D4. In A–O, TE is green and TO orange. Full-space results appear in Supplementary Table S12.

**Supplementary Figure S5.**
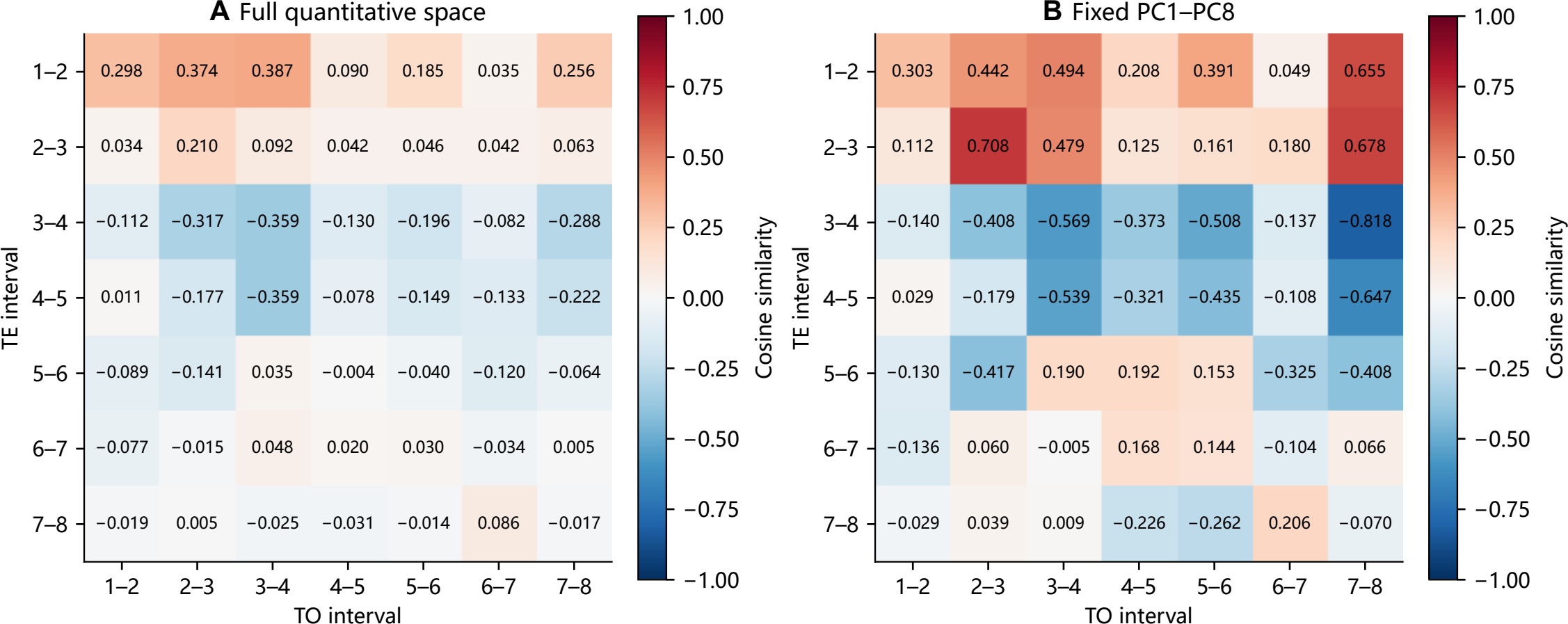
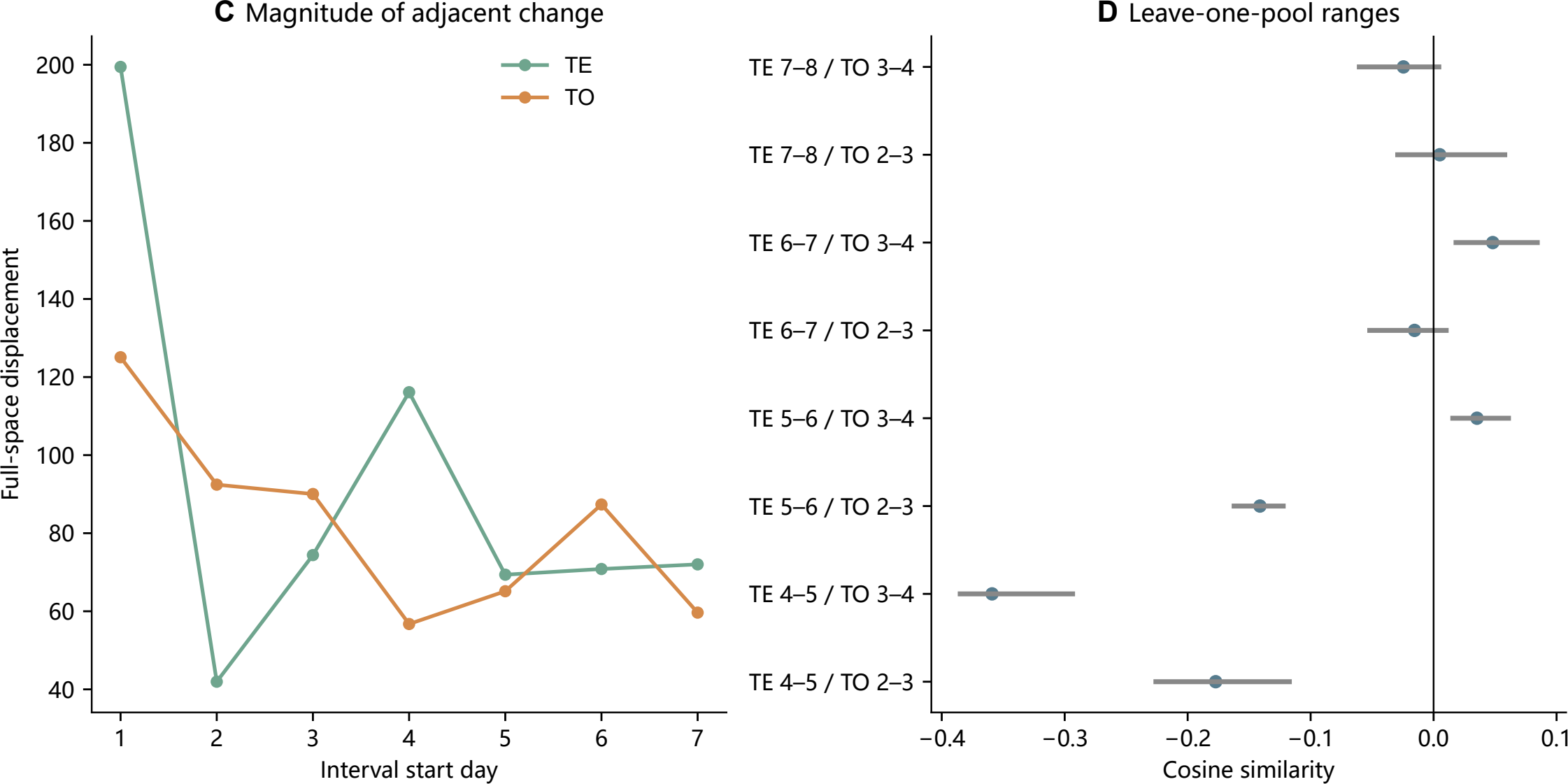
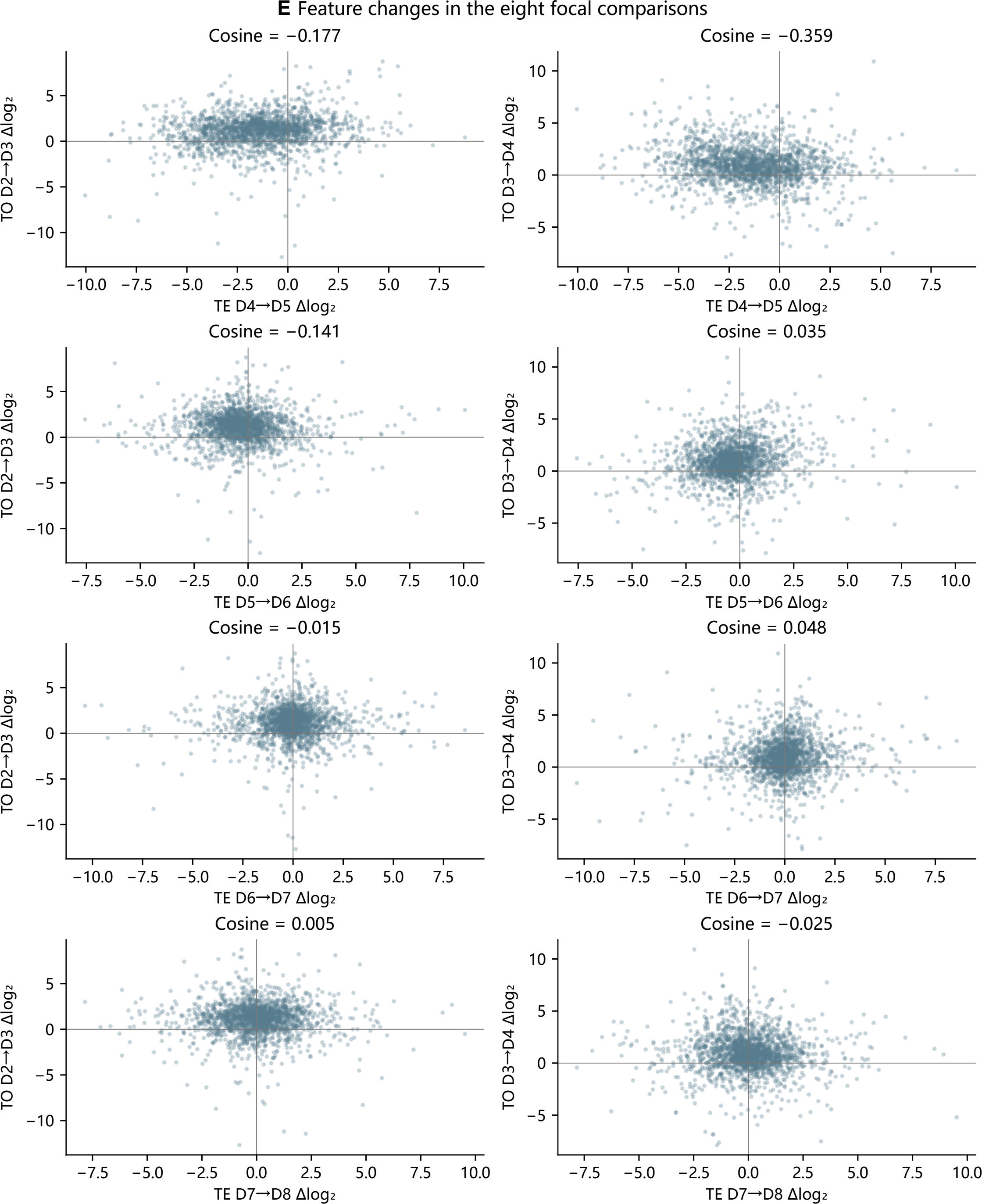
Magnitude and direction of adjacent changes. (A, B) Cosine similarity for all 49 interval pairs in the full quantitative space and fixed PC1–PC8 projection. (C) Full-space vector lengths for each adjacent interval. (D) Original cosine estimates (points) and ranges after leaving out one of the 12 pools involved in each focal comparison (lines). (E) Per-feature Δlog₂ abundances for the eight focal interval pairs. Positive cosine indicates concordant aggregate direction, negative cosine indicates opposing aggregate direction, and values near zero indicate weak directional alignment. Definitions and complete contributions are in Supplementary Methods and Supplementary Table S12.

**Supplementary Figure S6.**
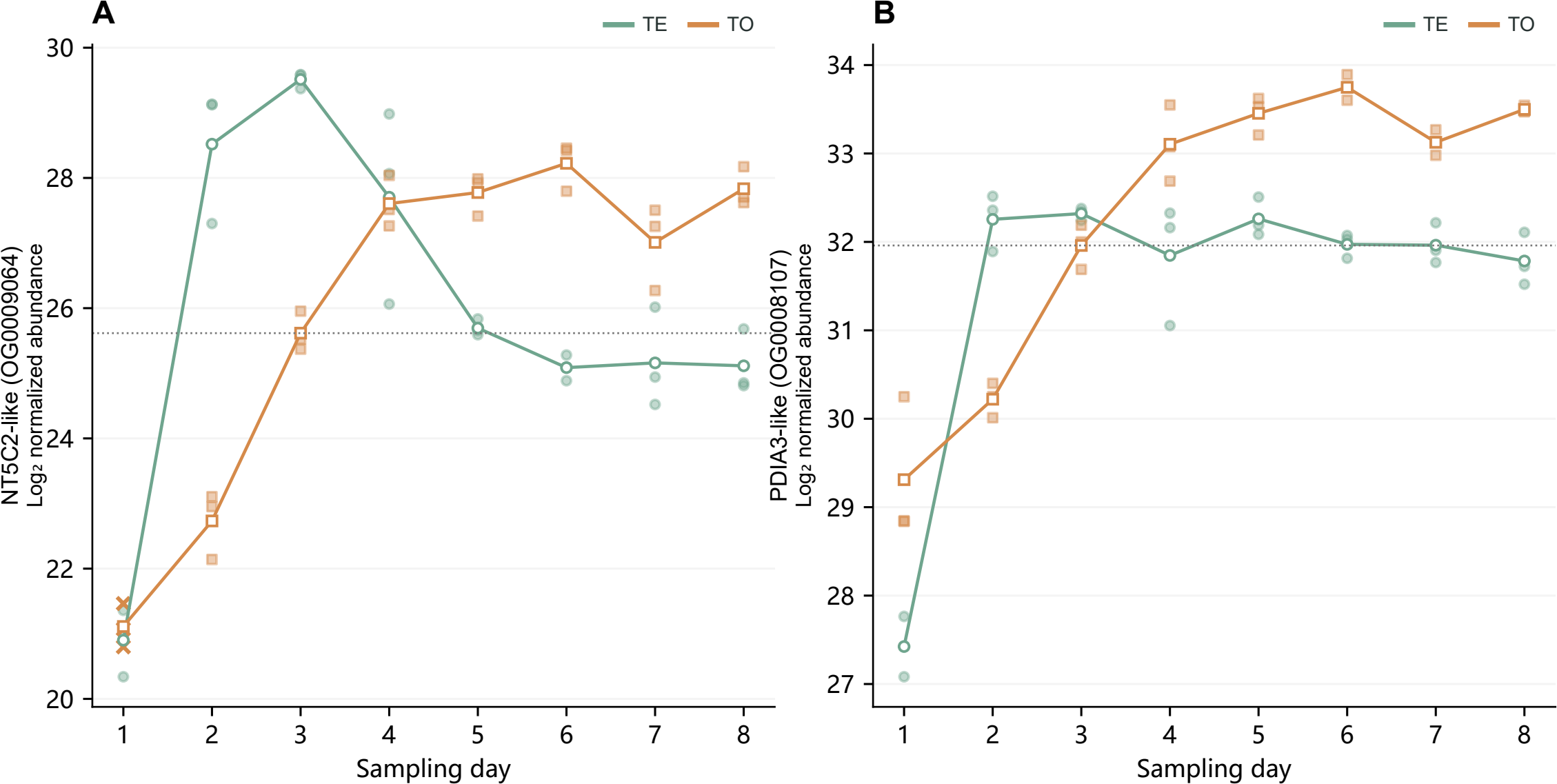
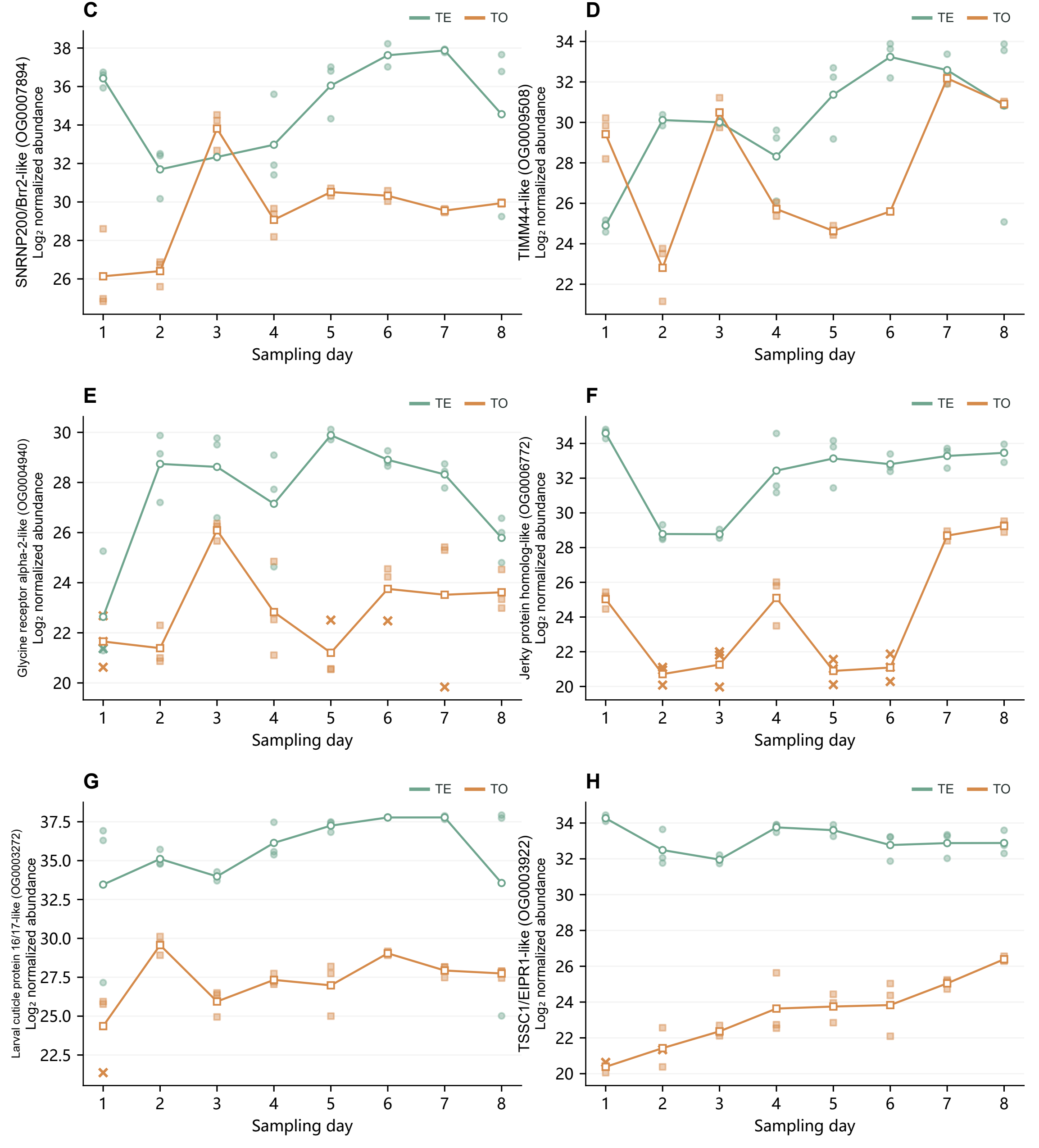
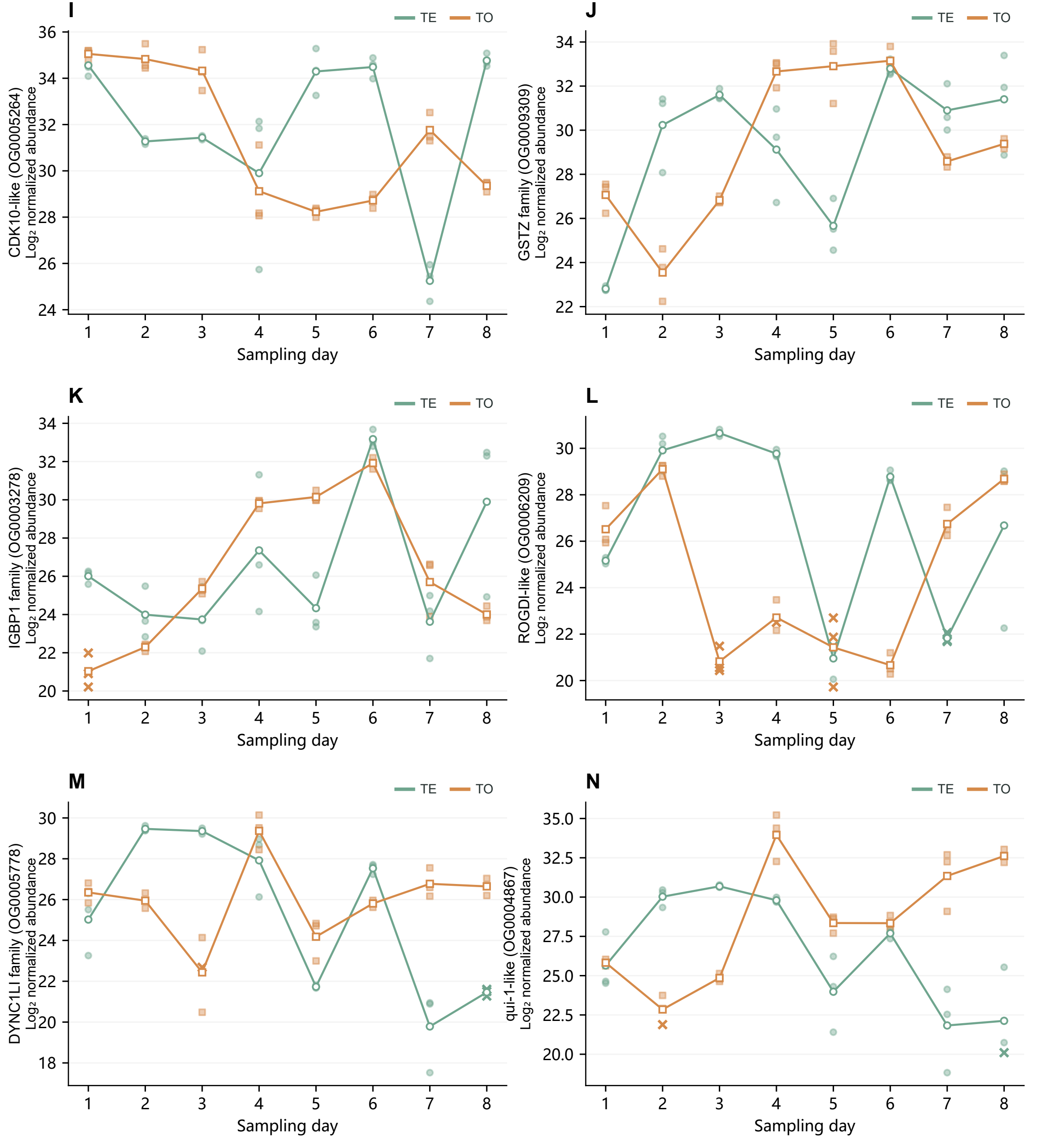
Protein-entry trajectories underlying cross-day comparisons. (A, B) NT5C2-like and PDIA3-like examples; dotted lines mark TO D3. (C–N) Twelve representatives selected by a fixed contribution-ranking rule: three relative-proximity, three residual-difference, three positive-direction and three negative-direction examples. Points show individual pools, crosses mark imputed values and lines connect the three-pool log₂ means. All panels use processed normalized abundance. Names denote reviewed homologous or family annotations of the quantified orthogroup entries. C–N are ordered as listed in representative_features.tsv in Supplementary Table S12; annotation and source checks accompany that table. TE, *Teleogryllus emma*; TO, *Teleogryllus occipitalis*.

