## Supplementary_Methods for "Embryonic proteome trajectories diverge early between a diapausing and a non-diapausing *Teleogryllus* cricket"

Embryonic proteome trajectories diverge early between a diapausing and a non-diapausing *Teleogryllus* cricket. These methods accompany Supplementary Tables S1, S2, S4, S8 and S10–S14, Fig. 5 and Supplementary Figs. S2–S6. TE denotes *Teleogryllus emma* and TO denotes *Teleogryllus occipitalis*.

**1. Quantification and missing-value audit**

The saved Proteome Discoverer 2.5.0.400 consensus workflow specifies Intensity, Summed Abundances, Unique + Razor peptides, protein-group-level peptide uniqueness, Total Peptide Amount normalization, Use All Peptides for normalization, On All Average scaling and no missing-value imputation. Under Total Peptide Amount normalization, Sᵢ is the sum of peptide-group abundances within the normalization node's processing scope in sample i, Smax is the largest sample sum, and the factor is fᵢ = Sᵢ/Smax. Normalized abundance is A_norm,g_ᵢ = A_g_ᵢ/fᵢ. Protein abundance sums the peptide groups used for quantification. On All Average separately rescales each entry to an across-sample mean of 100. The matrix extraction used Abundances (Normalized). Algorithm descriptions follow the Proteome Discoverer 2.5 User Guide, pp. 687–689; the project settings were verified against the saved workflow. Supplementary Table S14 links each of the 48 samples to the coded calendar date of the InputFiles Creation Date field.

The 3,688 × 48 source table contained 56,305 missing cells. The zero-to-missing rule converted zero additional cells in this export. Requiring at least two observed pools per species-day group introduced 4,823 additional missing cells across the source table. Requiring at least 34 of 48 valid measurements retained 1,909 entries, including 5,630 missing cells. The observed log₂ cells in this retained matrix had mean μ = 27.1648248805 and sample standard deviation σ = 3.2449874879. Missing cells were sampled using NumPy default_rng(12345) from N(μ − dσ, (wσ)²), with d = 1.8 and w = 0.3; thus the imputation mean and standard deviation were 21.3238474022 and 0.9734962464. The missingness mask records which values were observed before imputation. The Proteins export classified the 1,909 retained features as High (1,854), Medium (44) or Low (11) confidence. The exported combined protein q-values for the 11 Low-confidence features ranged from 0.053 to 0.075 (Supplementary Table S14). For each species and day, the source data report the mean and sample standard deviation (denominator n − 1) of the three processed log₂ abundances per feature. The accompanying counts identify how many values were observed or imputed. For groups with all three values imputed, these summaries describe the imputed values alone.

**2. Preprocessing and observed-data sensitivity**

Eleven imputed inputs comprised the nine combinations of w = 0.2, 0.3 or 0.4 and d = 1.5, 1.8 or 2.1 with seed 12345, plus seeds 12346 and 12347 at the reference parameters. Geometry was also examined in the 1,729 cross-species-comparable entries, 960 entries observed in all 48 pools and their 888-entry intersection. The full and cross-species-comparable sets each used all 11 inputs; each complete-observation set has one unique numeric input, giving 24 unique configurations. All comparisons retain the original sample design and feature identities.

In the primary model, 48 pools and 16 group means left 32 residual degrees of freedom. The moderated omnibus F test used 7 numerator and 36.0351 denominator degrees of freedom (Supplementary Table S2). The 16-group limma model and original contrast families were evaluated across the 11 imputed inputs. A parallel fit retained NA and reported the number of estimable features for each contrast alongside its BH-significant count. D1–D2 contained 1,110–1,162 significant features across imputed inputs; the NA-preserving analysis contained 829 significant features among 1,397 estimable entries. Supplementary Table S11 reports all intervals and denominators. Within-species full-space displacement was largest at D1–D2 in the examined geometry configurations. These two summaries describe different quantities: the magnitude of within-species movement and the statistical species difference in adjacent change.

For each adjacent interval, the interaction estimate is the change in TE log₂ abundance minus the change in TO log₂ abundance. We summarized the median and interquartile range of the absolute estimates across all estimable features with non-placeholder P values. We also compared the imputed and observed-data estimates for the same 1,263 features that met these conditions in all seven observed-data contrasts. Supplementary Table S2 reports these summaries with the median signed estimate, median moderated standard error and the count passing the original reporting rule. The table also tallies the original significant calls separately for the 1,729 cross-species-comparable and 180 species-restricted features. The calls retain the original 1,909-feature adjustment.

**3. Standardized profiles and fuzzy clustering**

Let y_gjr_ be processed log₂ abundance for feature g, species-day cell j and pool r. Cell means are x_gj_ = (1/3)Σᵣy_gjr_. With x̄_g_ = (1/16)Σⱼx_gj_ and s_g_² = Σⱼ(x_gj_ − x̄_g_)²/15, the clustering input is z_gj_ = (x_gj_ − x̄_g_)/s_g_. Both species share the same feature-specific centre and scale. A unit on this axis is one sample standard deviation of the 16 means. A log₂ difference of one between two abundances corresponds to a twofold ratio; a one-unit z difference has a feature-specific log₂ magnitude s_g_.

Fuzzy c-means iteratively estimates memberships u_gk_ and centres c_k_ to minimize J_m_ = Σ_g_Σ_k_ u_gk_^m^ ||z_g_ − c_k_||², subject to Σ_k_ u_gk_ = 1. Each centre coordinate is c_kj_ = Σ_g_(u_gk_^m^ z_gj_)/Σ_g_ u_gk_^m^. The primary solution uses c = 10, m = 1.25 and seed 123. Cluster counts use argmax_k_ u_gk_; for example, 269 entries have their largest membership in C1. The membership ≥ 0.5 view is reported separately. Saved iterative centres are retained; recomputation using the final exported memberships differed by at most 0.000237 standardized units.

The resolution scan tested c = 4–20 with 30 seeds (101–129 and 211), m = 1.25 and a maximum of 1,000 iterations. Metrics included within-cluster objective, partition coefficient, partition entropy, Xie–Beni index, minimum centre separation, matched-centre correlations, high-membership Jaccard indices and adjusted Rand indices. Centre matching used the Hungarian assignment. For each resolution, the six lowest-objective runs formed the best quintile; all 7,395 within-resolution pairs were retained. The multi-metric shortlist comprised c = 4–8. The c = 10 seed-123 solution was among the six lowest-objective runs at that resolution and was retained for finer profile description; c = 6 and c = 9 comparisons describe how profiles join at coarser resolution.

At fixed c = 10, 11 imputation inputs were combined with seeds 123, 101, 102, 103 and 104 (55 fits), retaining m = 1.25 and the 1,000-iteration limit. Centres were aligned to the primary solution before comparing shapes and assignments. Complete-observation profiles were also summarized using original memberships and weights. Those rows covered approximately 40–62% of the primary maximum-membership assignments by cluster; the C6 TE peak shifted from D5 to D6 in this restricted summary. Supplementary Table S11 separates fixed-membership summaries, refitted profiles, member changes and observed support.

**4. Cross-day distance and principal-component decomposition**

For each feature set, the reference PCA was centred across the 48 pools without feature-wise variance scaling. Fixed reference loadings were used to project perturbed inputs. The full 1,909-entry reference has 47 non-zero PCs; all-PC distances equal distances between cell means in the quantitative space. The first K PCs explaining at least 80% of reference variance give K = 8, 8, 6 and 6 for the 1,909-, 1,729-, 960- and 888-entry sets, respectively. All 64 TE-day/TO-day pairs were evaluated. For TE day t and TO day j, D²(t,j) = Σ_g_[x_TE,t,g_ − x_TO,j,g_]² and q_k_(t,j) = [PC_TE,t,k_ − PC_TO,j,k_]². Per-PC squared-distance fractions use q_k_/D². Perturbation projections additionally report squared distance outside the reference PC span.

For TE D5–D8 relative to TO D3, the signed feature difference is r_g_(t) = x_TE,t,g_ − x_TO,3,g_. For each competing TO day j ≠ 3, a_g_(t,j) = [x_TE,t,g_ − x_TO,j,g_]² − r_g_(t)²; summing a_g_ gives D²(t,j) − D²(t,3). Positive a_g_ supports the relative proximity of TO D3. Actual r_g_ and r_g_² are retained alongside this advantage. The analogous difference of squared PC distances identifies dimensions contributing to the relative ranking. In the reference data, PC1–PC2 retained approximately 4.7–12.3% of the squared distances for TE D5–D8 versus TO D3 (Supplementary Fig. S4).

For each of the 28 reference comparisons of TE D5–D8 with an alternative TO day, we compared the net squared-distance advantage of TO D3 with the sum of the 20 largest absolute feature contributions to that advantage. In the fixed feature space, this sum bounds the change in the advantage after omitting any set of up to 20 features. We also calculated the margin to the next-closest TO day, expressed relative to the distance to TO D3. The next-closest day was 9.8–28.3% farther from the corresponding TE centroid. The contribution bound was smaller than the net advantage in all 28 comparisons (Supplementary Table S12).

**5. Adjacent-change directions and individual contributions**

For species s and interval t to t + 1, Δ_s,t,g_ = x_s,t+1,g_ − x_s,t,g_ and L_s,t_ = √Σ_g_Δ_s,t,g_². The cosine similarity for TE interval t and TO interval u is C(t,u) = Σ_g_Δ_TE,t,g_Δ_TO,u,g_/(L_TE,t_ L_TO,u_). All 49 pairs were reported; the eight focal pairs use t = 4, 5, 6, 7 and u = 2, 3. Per-feature contributions are b_g_(t,u) = Δ_TE,t,g_Δ_TO,u,g_/(L_TE,t_ L_TO,u_), with Σ_g_b_g_ = C. Positive contributions indicate changes in the same direction, and negative contributions indicate changes in opposite directions. The sign of each change identifies whether abundance rose or fell in that interval. If either vector length is at most 10⁻¹² × max(1, the largest of the 14 vector lengths), its cosine is recorded as unavailable. This numerical criterion is applied separately in the full and fixed-PC spaces.

For a or b contributions, absolute shares use Σ|a_g_| or Σ|b_g_| as denominator. Positive, negative and net contributions are reported separately; remaining squared differences use Σr_g_². Leave-one-pool-out analyses omit one pool at a time and recalculate the affected cell mean from the remaining two: nine relevant pools for a state-advantage comparison and 12 for a direction comparison. Geometry rankings were also updated after each of 48 pool omissions. These ranges describe influence on the estimates. Reference-pool checks and input perturbations were evaluated separately. Fixed removal of the largest one or five absolute reference contributors recalculated distances or vector lengths on the remaining entries. The feature list for removal was fixed before the check.

**6. Candidate display, annotation and source support**

The display union contains the top 20 positive and negative a contributions for each of 28 comparisons, the top 20 positive and negative b contributions for each of eight focal pairs, and the top 20 r² contributions for each of four late TE days, yielding 323 distinct entries. Ties follow the original matrix order. Twelve non-duplicated representatives were selected: three relative-proximity candidates ranked by the minimum normalized a across the four late TE days versus TO D2/D4, three residual-difference examples ranked by mean r² share, three positive-direction examples ranked by their largest focal b, and three negative-direction examples ranked by their most negative focal b. Better-supported entries were prioritized for proximity and positive-direction examples; the full selection record is included in Supplementary Table S12.

A separate relative-proximity support set starts from all 1,909 entries. Of 219 entries with positive a in all eight TE-late versus TO D2/D4 comparisons, 76 retained the sign after relevant pool omissions; 51 also had both-species orthogroup support and observed values in all 21 relevant pools. Signed abundance differences are supplied for these entries. The set records support for a relative-neighbour relationship. Protein names were reviewed against the existing annotation evidence and are presented at homologous or family level. GO summaries describe candidate composition. Selected strong-change examples were traced to 48 relevant normalized-abundance endpoints and saved Proteome Discoverer protein-group fields: the CDK10-like and qui-1-like entries belong to groups containing six and two members, respectively; GSTZ- and IGBP1-family examples each belong to a one-member group. The generic Contaminant field in those exports is retained with its custom-database context in the table README.

**7. Egg-size calibration and descriptive summaries**

Both species were photographed with a ruler holding the eggs flat. Each series followed one group over eight observation days, with replacement of deteriorated eggs and ten eggs present per day. The series comprise 80 primary egg-day measurements per species; eight additional TE photographs provide 80 repeated-image measurements. Egg age was assigned using the same D1–D8 schedule as for proteomics. Each age-specific summary uses ten measurements, with sample standard deviation describing the observed spread. The photographs share scale and imaging conditions within each image.

TE measurements used the camera-embedded 4,096 × 3,072 JPEGs from the DNG files. Four ruler ticks spanning 15 mm defined three 5-mm segments. A two-coordinate linear fit against tick position provided the pixel-per-millimetre scale as the norm of the fitted slope vector. Scales were approximately 50.2–51.2 pixels/mm. TE outlines were threshold-assisted and visually checked; TO measurements retained the previously traced manual outlines and calibration. Maximum Feret length is the maximum distance between convex-hull points. For TE perpendicular width, filled pixels were assigned to rounded one-pixel bins along the major axis; sections with at least four pixels were ranked by perpendicular span. The nearest-rank 99th percentile was used with at least 50 sections, otherwise the maximum. TO perpendicular caliper widths follow the existing manual-outline measurements. Filled pixel count gives projected area. Pixel lengths were divided by scale, area by scale squared, and aspect ratio was calculated per egg before averaging. Supplementary Fig. S2D expresses this ratio as a percentage (100 × length/width).

Finite sensitivity checks compared repeated TE images, local ruler-segment scales and one-pixel erosion or dilation of the outline with a 3 × 3 elliptical structuring element. The largest daily-mean differences between primary and repeated images were 1.34% for length, 3.40% for width, 3.58% for area and 2.10% for aspect ratio. Local scale variation changed length and width by up to 1.12% each and projected area by up to 2.22%; one-pixel outline changes affected width and area by up to 8.43% and 8.07%. These are separate finite perturbations. Flattening, perspective, outline method and replacement history affect the measured dimensions, so the series are reported descriptively by observation day (Supplementary Table S13).

**8. Internal embryo images and calibration**

For D2–D6, early specimens were prepared as whole eggs by brief heat treatment (99 °C, 90 s) and two changes of methanol, and embryos that could be isolated were dissected in phosphate-buffered saline (PBS). Specimens were fixed in 4% paraformaldehyde at 4 °C for 24 h. They were washed three times for 10 min each in PBS containing 0.1% Tween 20, stained with 5 µg/mL Hoechst 33342 for 24 h at room temperature in the dark, and washed again under the same conditions. Specimens were then immersed in 25% glycerol for 30 min and in 50% glycerol for 24 h at room temperature, and mounted in 50% glycerol for imaging.

Figure 5 shows the full fields of 13 original 3,200 × 2,200 JPEG exports in native RGB, without cropping, rotation or brightness adjustment. The arrows indicate the embryo in TO at D4 and TE at D5. Each JPEG was matched by image content to a single frame in the original Leica LAS X acquisition files. The records identify a Leica M205 FA stereomicroscope with a K7 camera and an ET DAPI filter set for fluorescence. We divided the recorded horizontal span of each field by 3,199 interpixel intervals to obtain its pixel size and scaled the 500 µm bar to the displayed width. The vertical calibration was checked independently using 2,199 intervals. The microscopy source archive provides the displayed JPEGs, field assignments, preparation and illumination records, and calibration metadata for each image.

**9. Direction-resolved GO summaries and correlation sensitivity**

To complement ORA and GSEA, we summarized signed protein changes for members of each eligible GO term relative to all other GO-mapped proteins. This analysis was restricted to the 1,729 cross-species-comparable orthogroups; 1,534 had at least one GO assignment in the same consolidated annotation table used for the other functional analyses, while 195 remained unmapped. We evaluated 24 signed contrasts: seven adjacent intervals within each species, seven *T. occipitalis*-minus-*T. emma* adjacent-change interactions, and the D1–D8 endpoint contrast within each species and as a *T. occipitalis*-minus-*T. emma* interaction. Terms contained at least three proteins and no more than 80% of the mapped universe. For each term, we reported the median signed log₂ change among term members, the median among all other mapped proteins and their difference. The initial exploratory analysis used two-sided asymptotic Mann–Whitney U tests, with Benjamini–Hochberg correction within each contrast-by-GO-namespace family (biological process, molecular function or cellular component; 72 families). These tests did not model inter-protein correlation. Interactions here and in Supplementary Fig. S3 use TO minus TE. Reverse the interaction sign when comparing them with Section 2.5 of the main text; within-species changes retain their original direction.

Rank-based CAMERA in limma 3.58.1 (main text, ref. [35]) assessed correlation sensitivity using the same 1,534-feature matrix, 48 samples, 16-group design, GO sets and 24 contrasts (use.ranks = TRUE; trend.var = FALSE). The primary setting estimated residual inter-protein correlation within each term, with negative estimates set to zero (allow.neg.cor = FALSE); fixed correlations of 0 and 0.01 provided a statistic control and a sensitivity comparison. Each setting used BH adjustment within the same 72 contrast-by-namespace families. CAMERA ranks moderated statistics, and its estimated- and fixed-correlation settings use different reference distributions; Supplementary Table S10 reports all settings and their implementation details.
