## Supplementary_Figures_and_Legends for "Embryonic proteome trajectories diverge early between a diapausing and a non-diapausing *Teleogryllus* cricket"

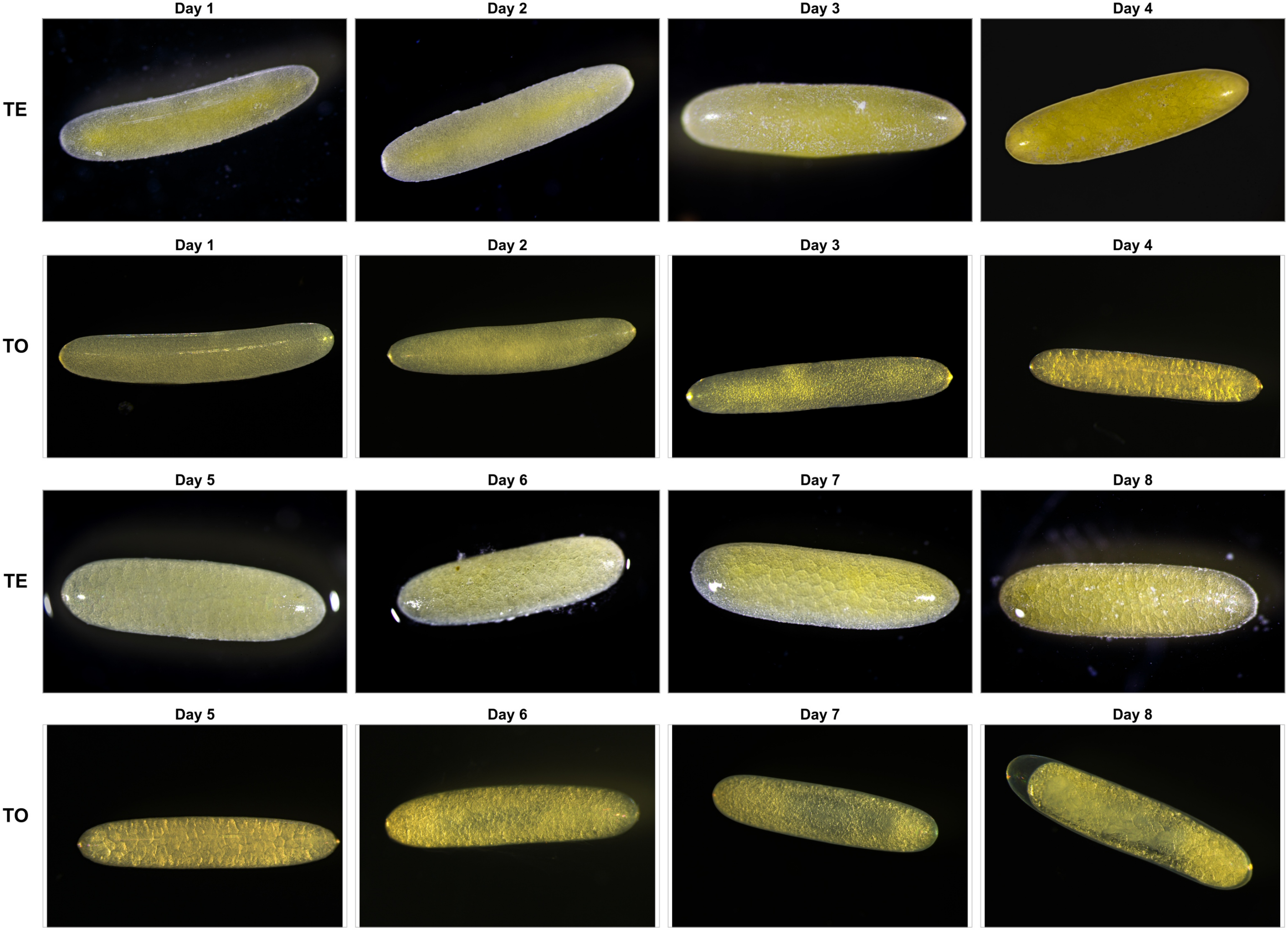


**Supplementary Figure S1.** External appearance of *Teleogryllus emma* (TE) and *Teleogryllus occipitalis* (TO) eggs from D1 to D8. Columns align the species by day, with TE above TO for D1–D4 and again for D5–D8. The photographs provide qualitative observations without a common calibrated scale.

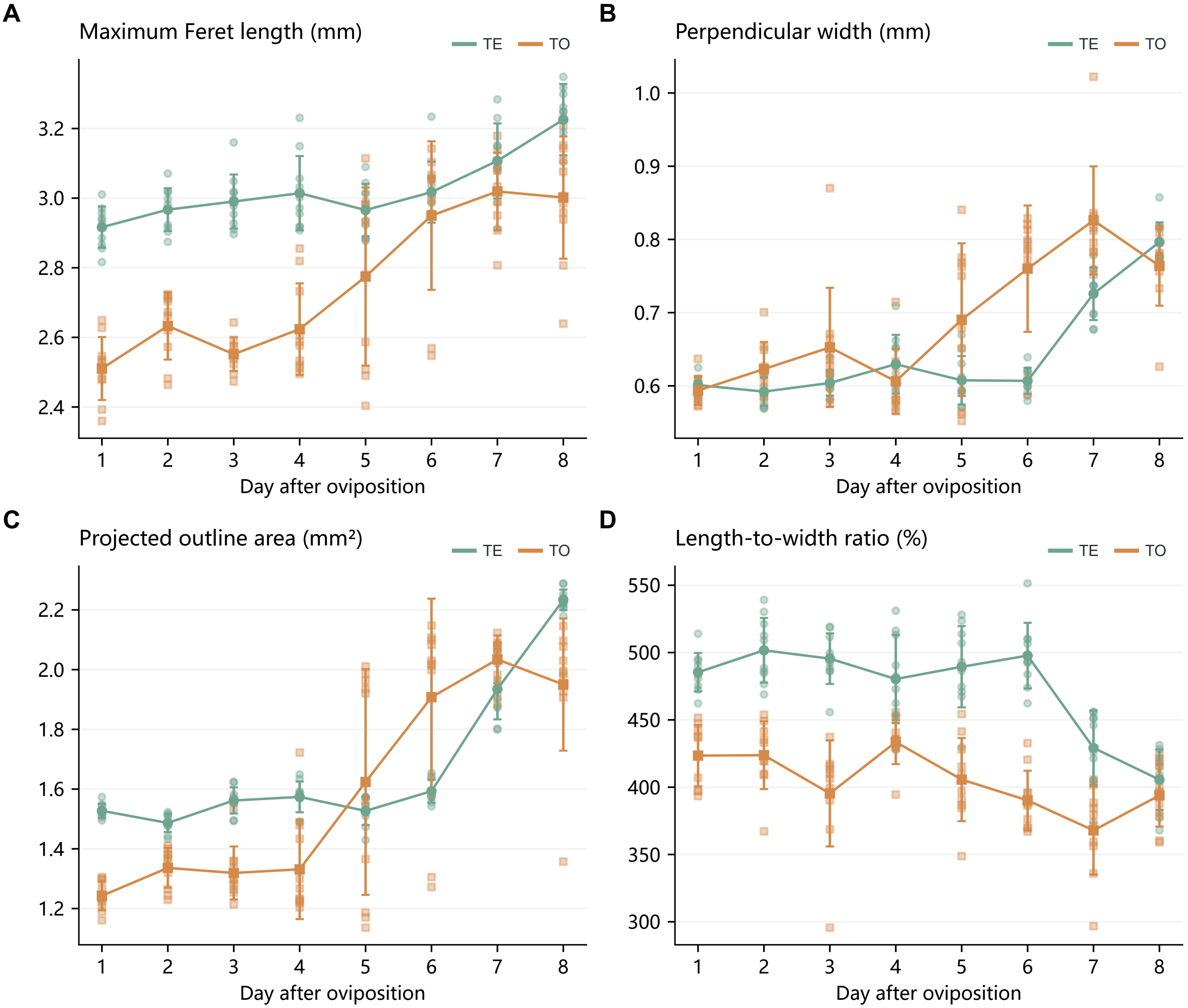


**Supplementary Figure S2.** External egg dimensions in *Teleogryllus emma* (TE) and *Teleogryllus occipitalis* (TO) across eight observation days. (A) Maximum Feret length; (B) perpendicular width; (C) projected outline area; (D) length-to-width ratio (100 × length/width, %). Points show the ten eggs present each day; lines and error bars show the daily mean and sample standard deviation. Each species series followed the same group with replacement of deteriorated eggs. Egg age was assigned using the same D1–D8 schedule as for proteomics, and measurements were summarized by egg age. Millimetre rulers calibrated the two-dimensional measurements. The outlines, calibration and finite measurement perturbations are documented in Supplementary Methods and Supplementary Table S13.

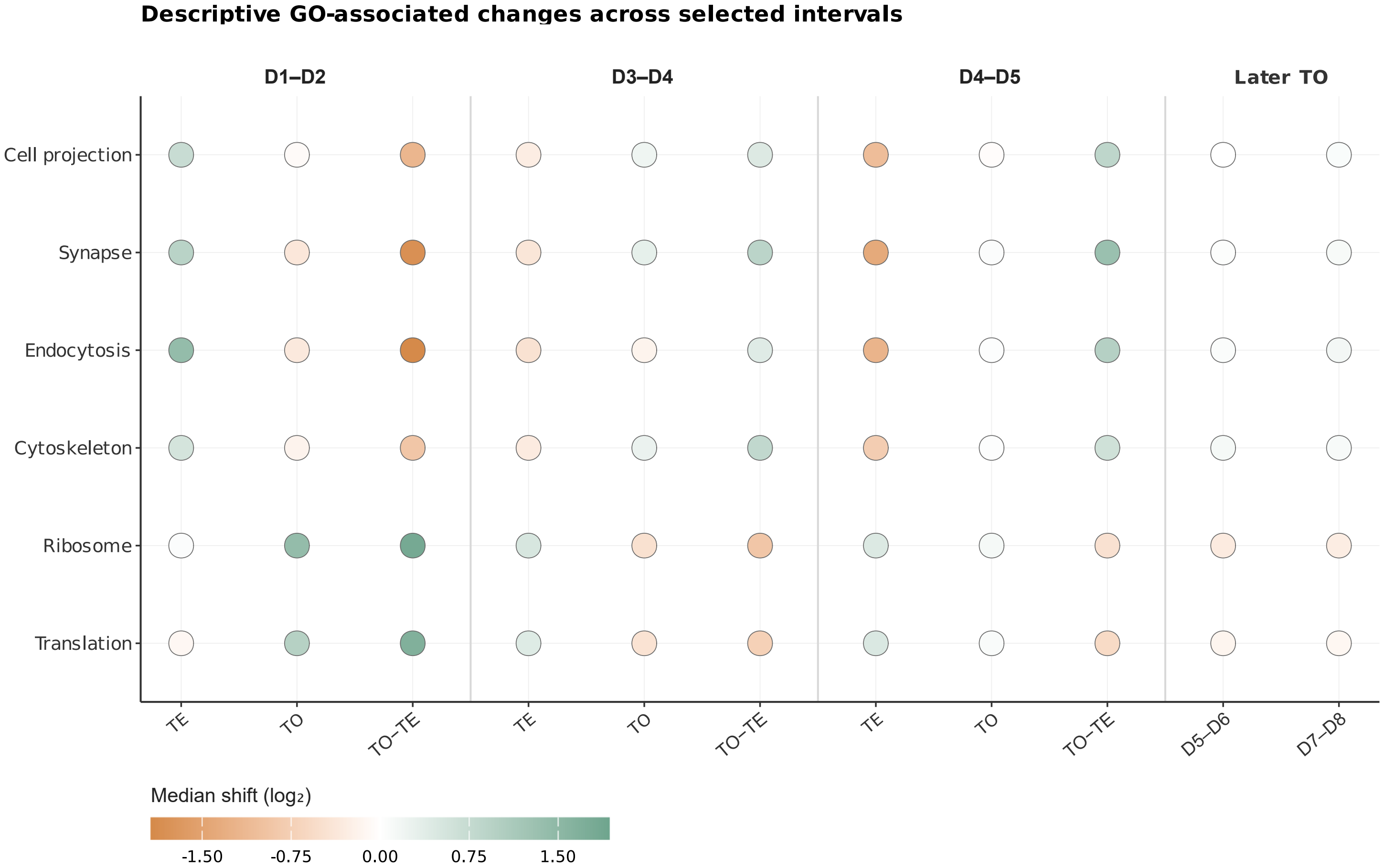


**Supplementary Figure S3.** Descriptive GO-associated median shifts across selected intervals. Point colour shows the median signed $log_2$ change among proteins annotated to a GO term minus the median among all other GO-mapped cross-species-comparable proteins; green indicates a positive and orange a negative shift. All points have the same size and opacity; neither encodes statistical significance. TO−TE denotes TO change minus TE change for the same interval, opposite to the primary limma interaction convention. The six terms illustrate how median shifts varied across intervals. The estimated-correlation CAMERA analysis yielded no significant GO-by-contrast records at $q \leq 0.05$. Original effects and full sensitivity results are supplied in Supplementary Tables S8 and S10. TE, *Teleogryllus emma*; TO, *Teleogryllus occipitalis*.

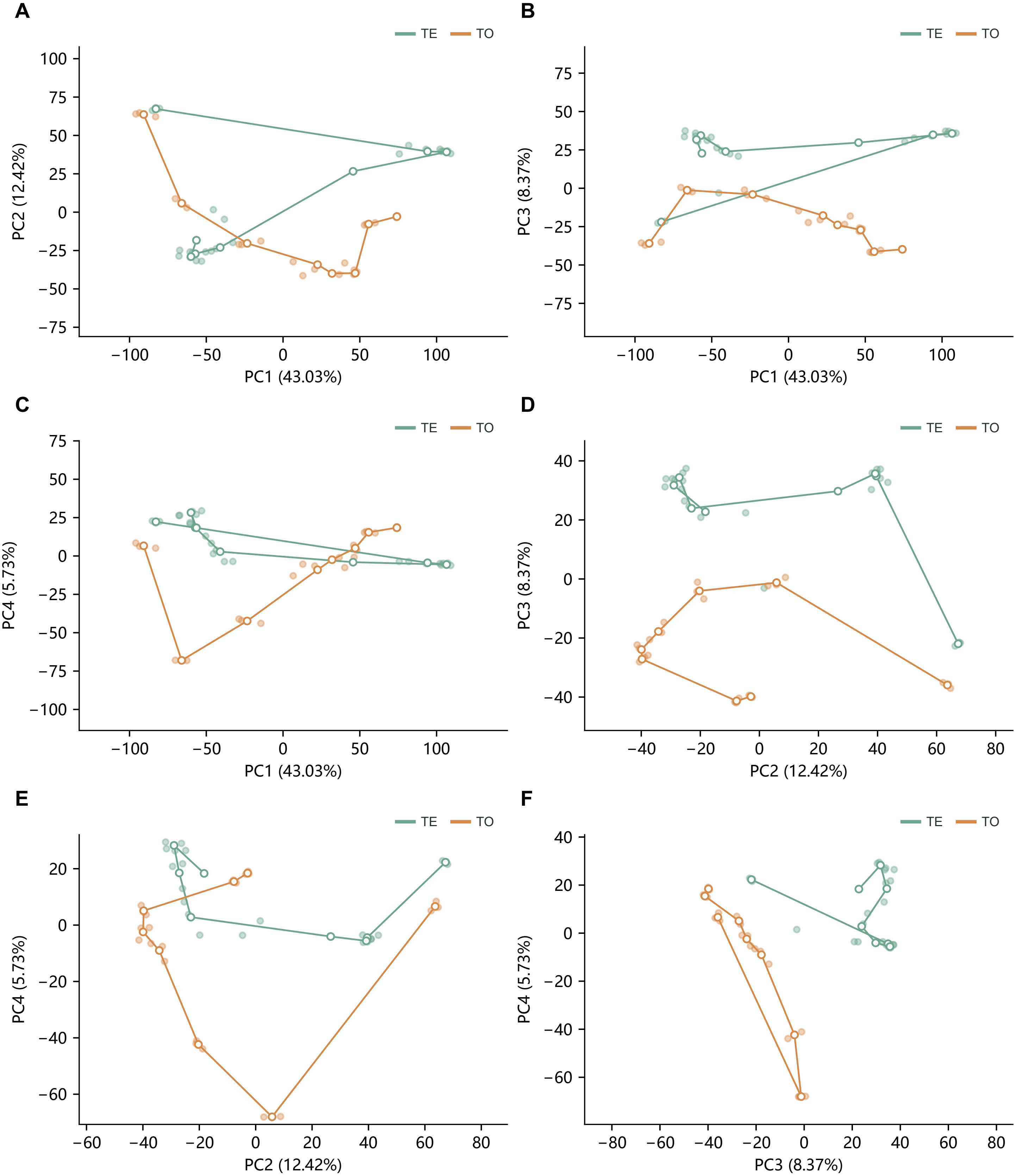


**Panels A–F · 1 of 5**

**Supplementary Figure S4.** Cross-day geometry across principal components. (A–F) All pairs of PC1–PC4; small points denote pools and lines connect daily centroids. (G) PC1–PC3 projection, with D1, D3 and D8 labelled. (H–O) Daily scores on PC1–PC8. (P) Fractions of squared TE D5–D8 versus TO D3 distances attributable to each PC; PC9–PC47 are summed. (Q) Per-PC squared-distance advantages of TO D3 relative to TO D2 or D4. Positive bars (blue) favour D3, negative bars (brown) D2 or D4. In A–O, TE is green and TO orange. Full-space results appear in Supplementary Table S12.

# G

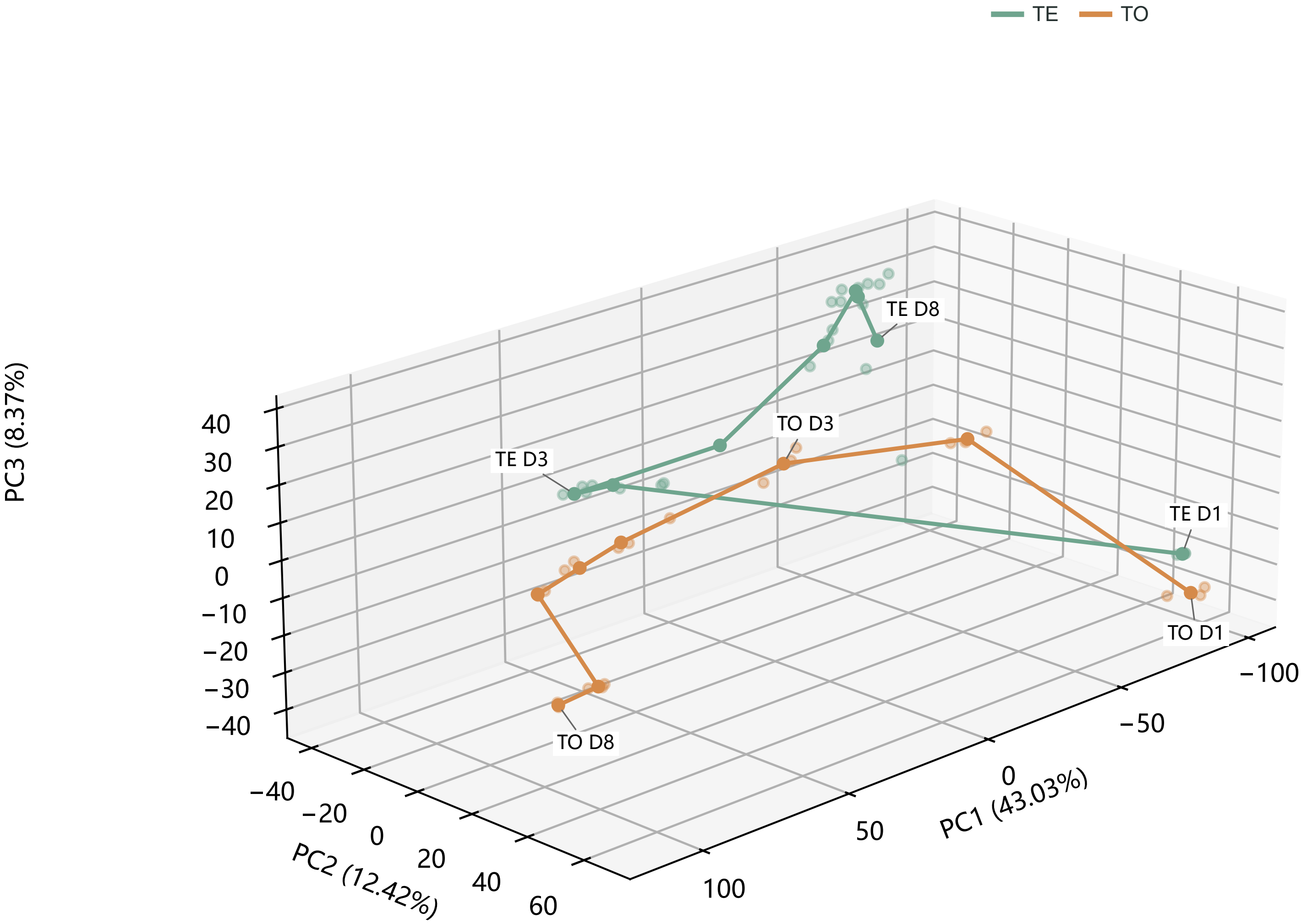



**Panel G · 2 of 5**

**Supplementary Figure S4.** Cross-day geometry across principal components. (A–F) All pairs of PC1–PC4; small points denote pools and lines connect daily centroids. (G) PC1–PC3 projection, with D1, D3 and D8 labelled. (H–O) Daily scores on PC1–PC8. (P) Fractions of squared TE D5–D8 versus TO D3 distances attributable to each PC; PC9–PC47 are summed. (Q) Per-PC squared-distance advantages of TO D3 relative to TO D2 or D4. Positive bars (blue) favour D3, negative bars (brown) D2 or D4. In A–O, TE is green and TO orange. Full-space results appear in Supplementary Table S12.

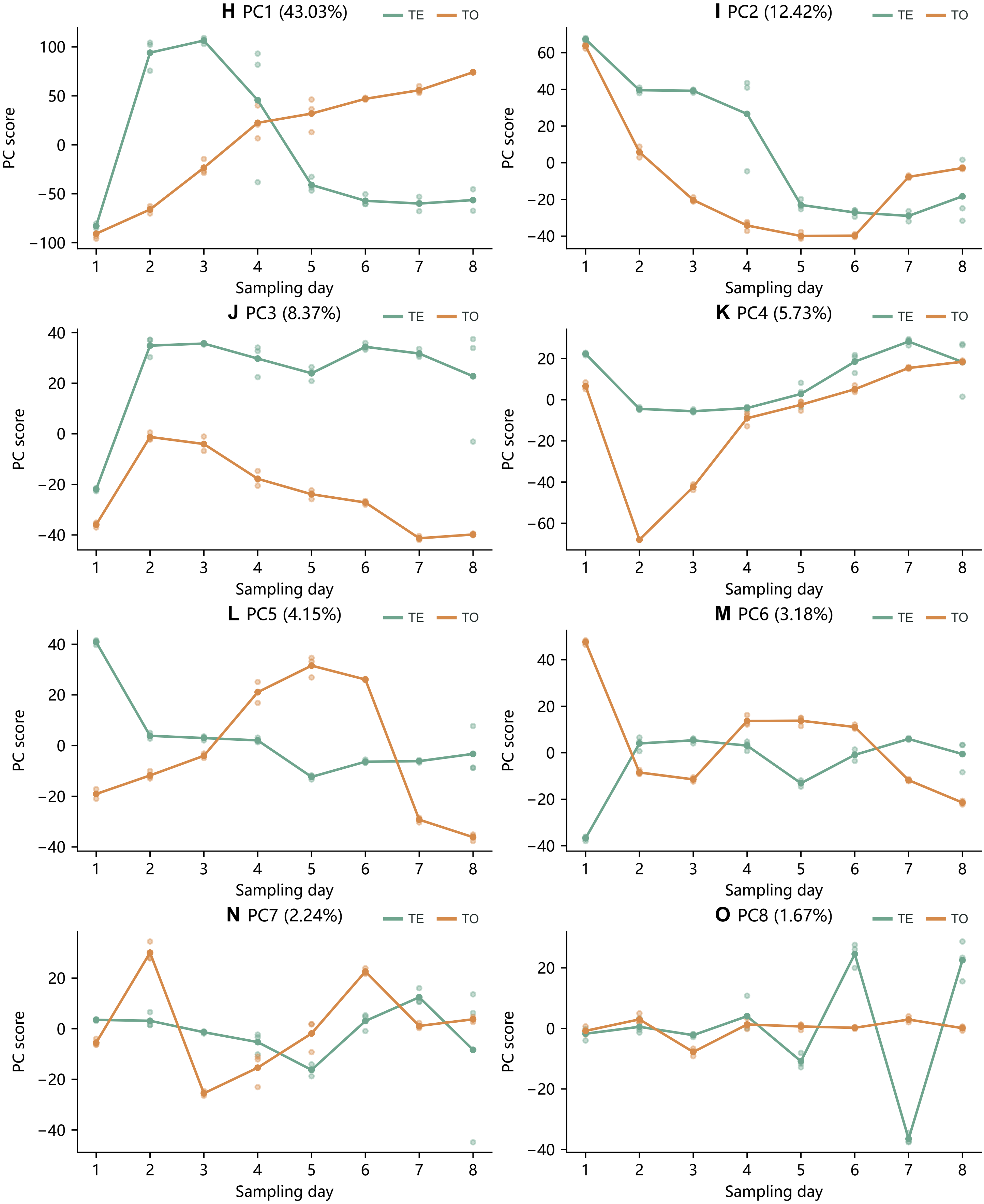


**Panels H–O · 3 of 5**

**Supplementary Figure S4.** Cross-day geometry across principal components. (A–F) All pairs of PC1–PC4; small points denote pools and lines connect daily centroids. (G) PC1–PC3 projection, with D1, D3 and D8 labelled. (H–O) Daily scores on PC1–PC8. (P) Fractions of squared TE D5–D8 versus TO D3 distances attributable to each PC; PC9–PC47 are summed. (Q) Per-PC squared-distance advantages of TO D3 relative to TO D2 or D4. Positive bars (blue) favour D3, negative bars (brown) D2 or D4. In A–O, TE is green and TO orange. Full-space results appear in Supplementary Table S12.

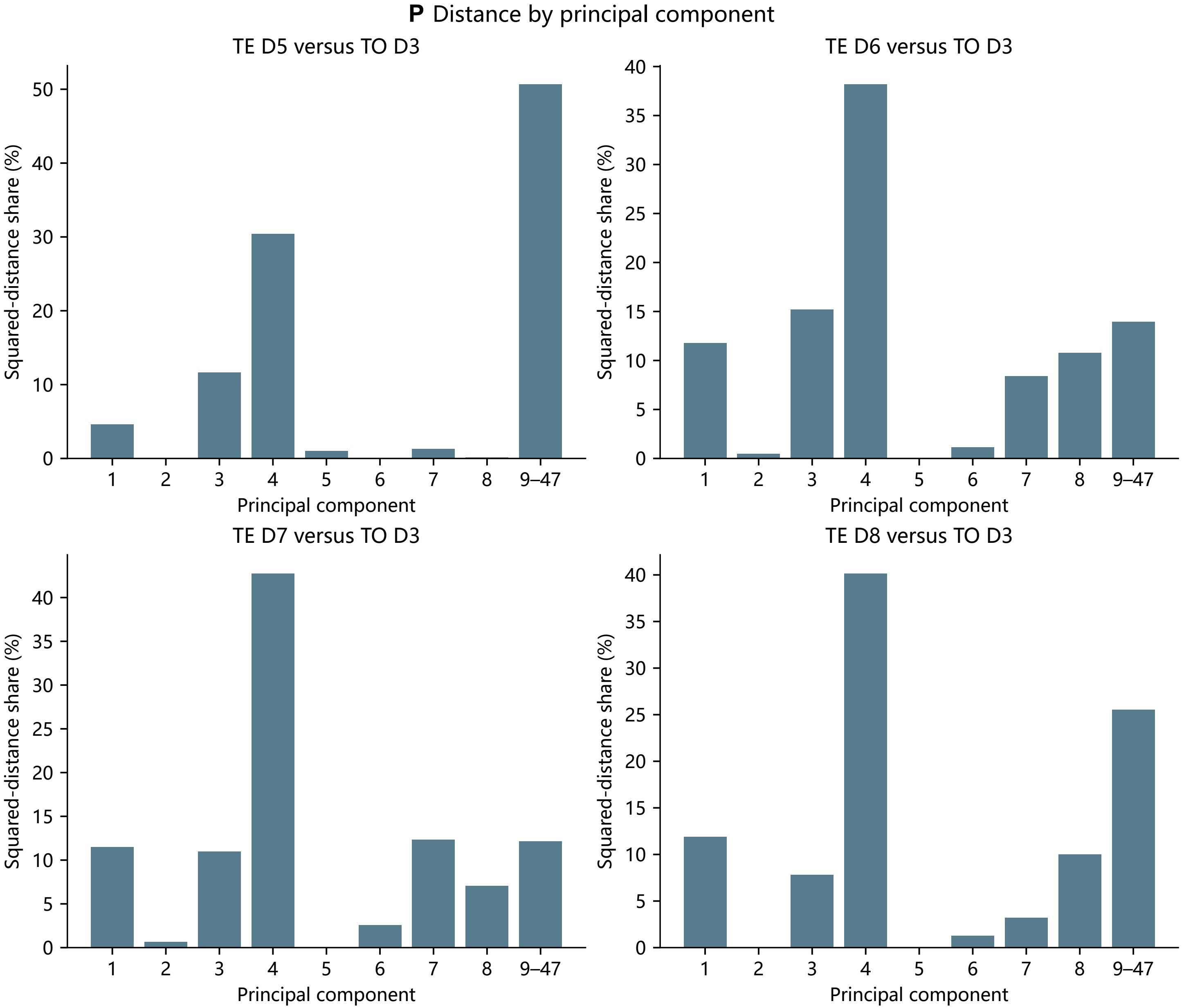


**Panel P · 4 of 5**

**Supplementary Figure S4.** Cross-day geometry across principal components. (A–F) All pairs of PC1–PC4; small points denote pools and lines connect daily centroids. (G) PC1–PC3 projection, with D1, D3 and D8 labelled. (H–O) Daily scores on PC1–PC8. (P) Fractions of squared TE D5–D8 versus TO D3 distances attributable to each PC; PC9–PC47 are summed. (Q) Per-PC squared-distance advantages of TO D3 relative to TO D2 or D4. Positive bars (blue) favour D3, negative bars (brown) D2 or D4. In A–O, TE is green and TO orange. Full-space results appear in Supplementary Table S12.

**Q** TO D3 proximity by component

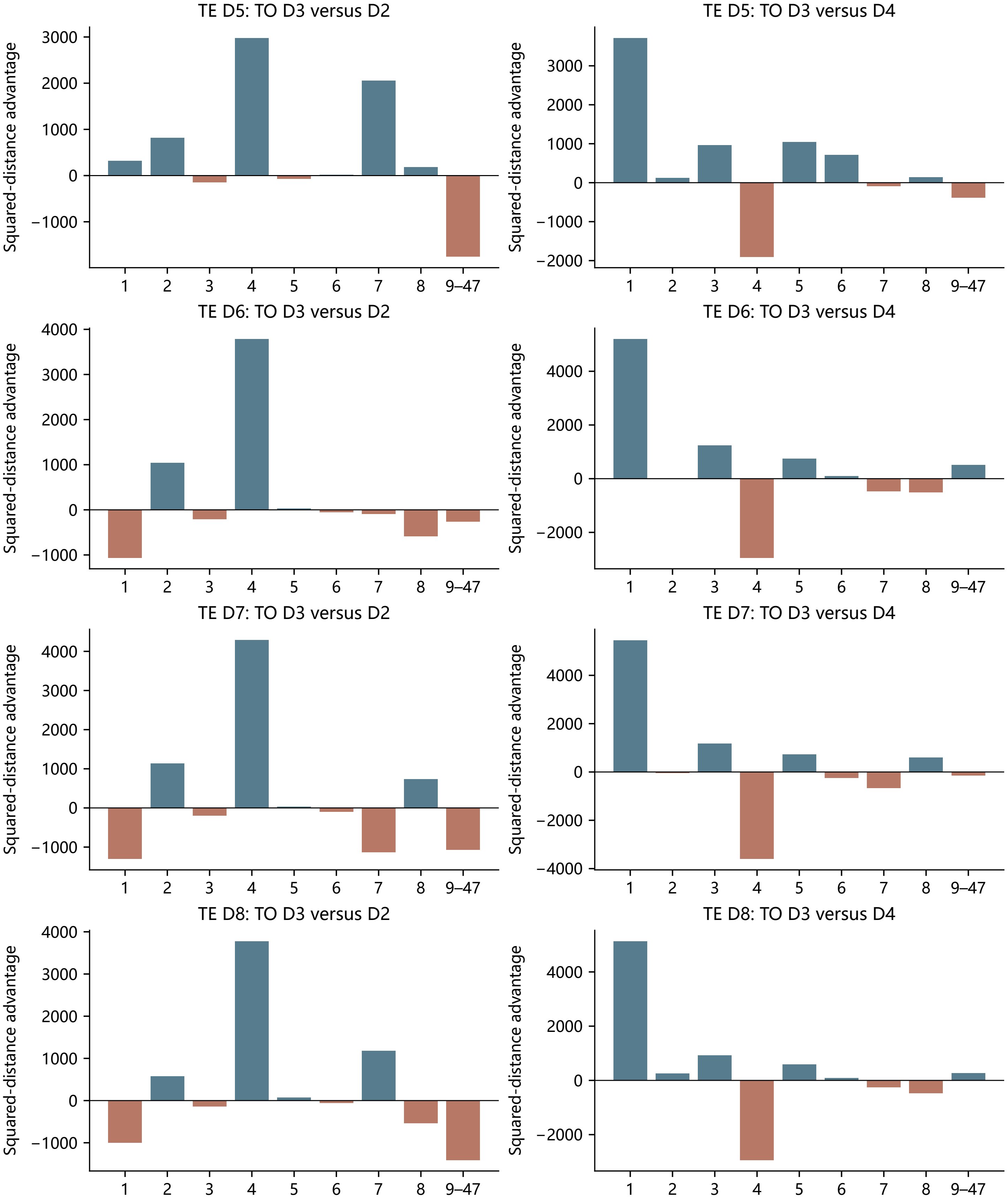



**Panel Q · 5 of 5**

**Supplementary Figure S4.** Cross-day geometry across principal components. (A–F) All pairs of PC1–PC4; small points denote pools and lines connect daily centroids. (G) PC1–PC3 projection, with D1, D3 and D8 labelled. (H–O) Daily scores on PC1–PC8. (P) Fractions of squared TE D5–D8 versus TO D3 distances attributable to each PC; PC9–PC47 are summed. (Q) Per-PC squared-distance advantages of TO D3 relative to TO D2 or D4. Positive bars (blue) favour D3, negative bars (brown) D2 or D4. In A–O, TE is green and TO orange. Full-space results appear in Supplementary Table S12.

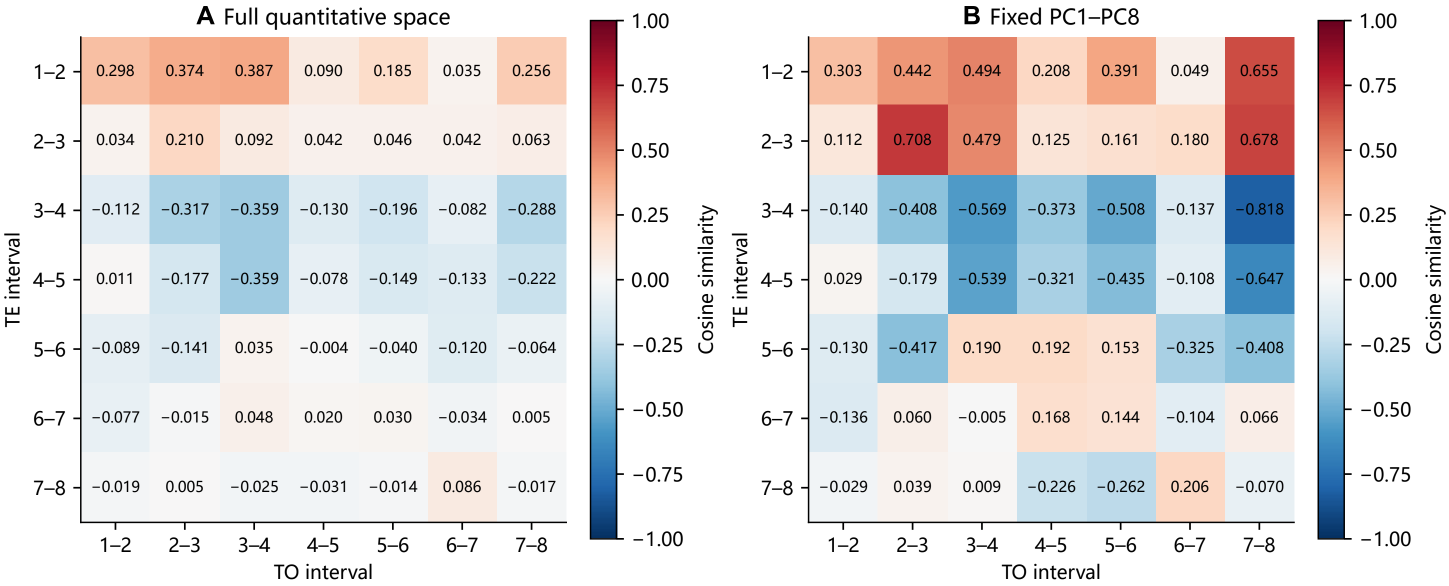



**Panels A, B · 1 of 3**

**Supplementary Figure S5.** Magnitude and direction of adjacent changes. (A, B) Cosine similarity for all 49 interval pairs in the full quantitative space and fixed PC1–PC8 projection. (C) Full-space vector lengths for each adjacent interval. (D) Original cosine estimates (points) and ranges after leaving out one of the 12 pools involved in each focal comparison (lines). (E) Per-feature $\Delta\log_2$ abundances for the eight focal interval pairs. Positive cosine indicates concordant aggregate direction, negative cosine indicates opposing aggregate direction, and values near zero indicate weak directional alignment. Definitions and complete contributions are in Supplementary Methods and Supplementary Table S12.

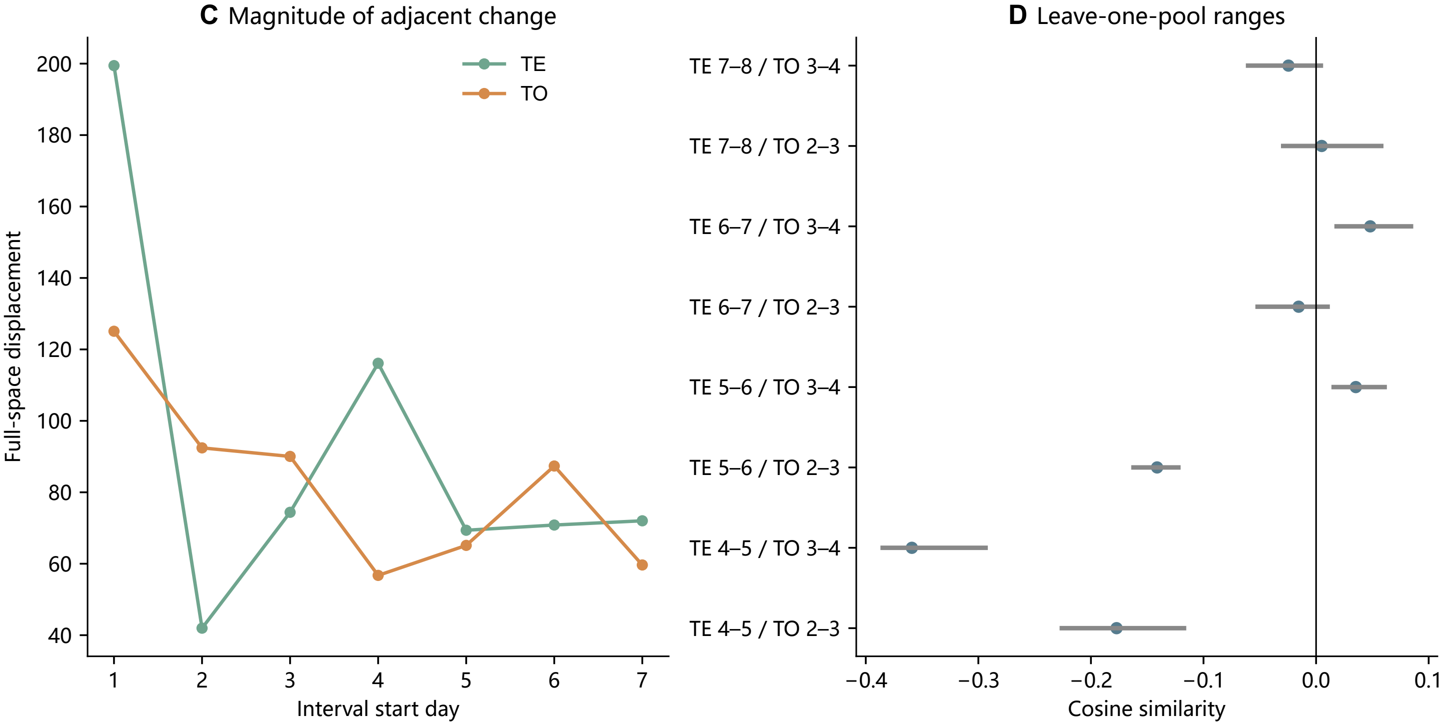


**Panels C, D · 2 of 3**

**Supplementary Figure S5.** Magnitude and direction of adjacent changes. (A, B) Cosine similarity for all 49 interval pairs in the full quantitative space and fixed PC1–PC8 projection. (C) Full-space vector lengths for each adjacent interval. (D) Original cosine estimates (points) and ranges after leaving out one of the 12 pools involved in each focal comparison (lines). (E) Per-feature $\Delta\log_2$ abundances for the eight focal interval pairs. Positive cosine indicates concordant aggregate direction, negative cosine indicates opposing aggregate direction, and values near zero indicate weak directional alignment. Definitions and complete contributions are in Supplementary Methods and Supplementary Table S12.

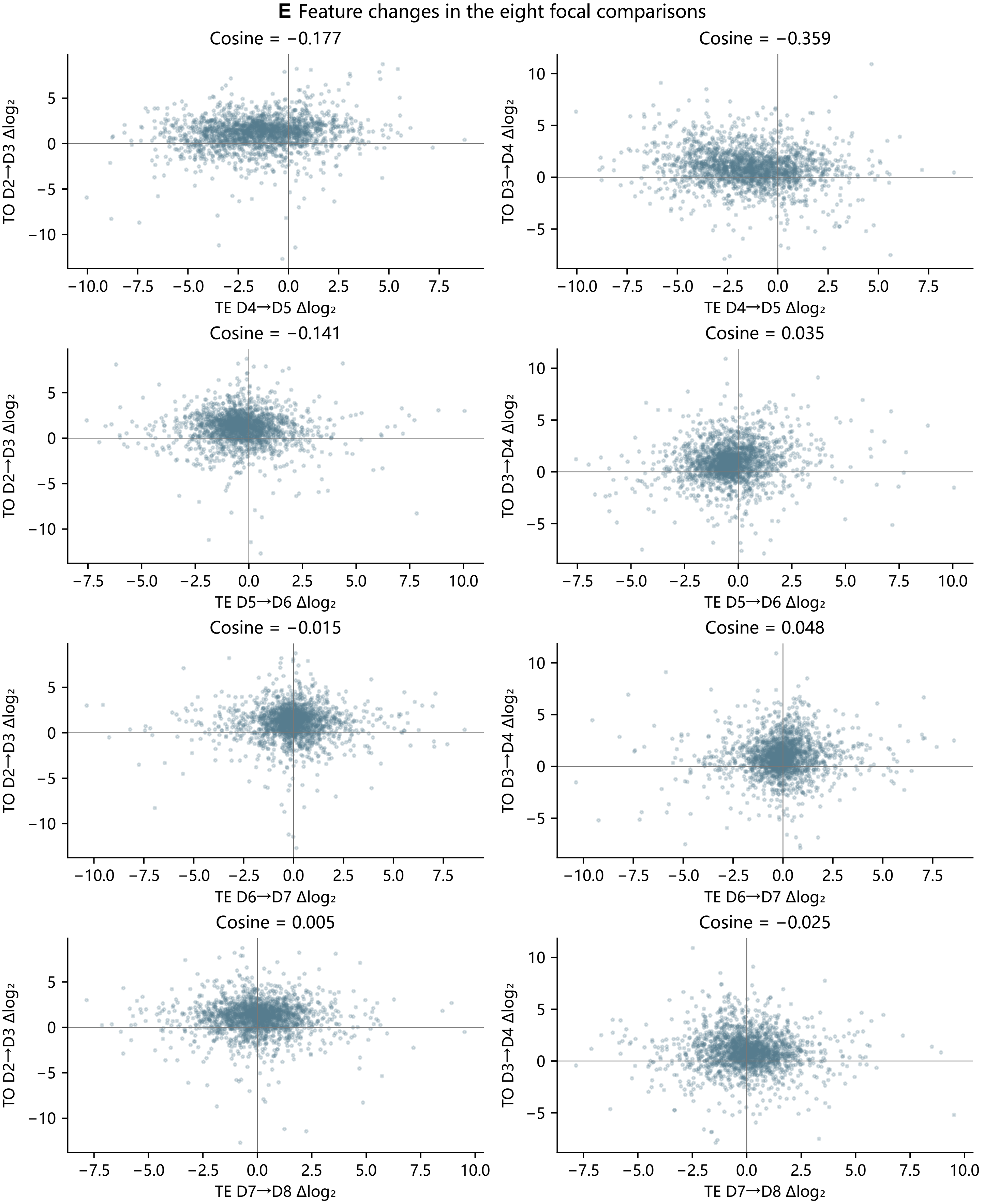


**Panel E · 3 of 3**

**Supplementary Figure S5.** Magnitude and direction of adjacent changes. (A, B) Cosine similarity for all 49 interval pairs in the full quantitative space and fixed PC1–PC8 projection. (C) Full-space vector lengths for each adjacent interval. (D) Original cosine estimates (points) and ranges after leaving out one of the 12 pools involved in each focal comparison (lines). (E) Per-feature $\Delta\log_2$ abundances for the eight focal interval pairs. Positive cosine indicates concordant aggregate direction, negative cosine indicates opposing aggregate direction, and values near zero indicate weak directional alignment. Definitions and complete contributions are in Supplementary Methods and Supplementary Table S12.

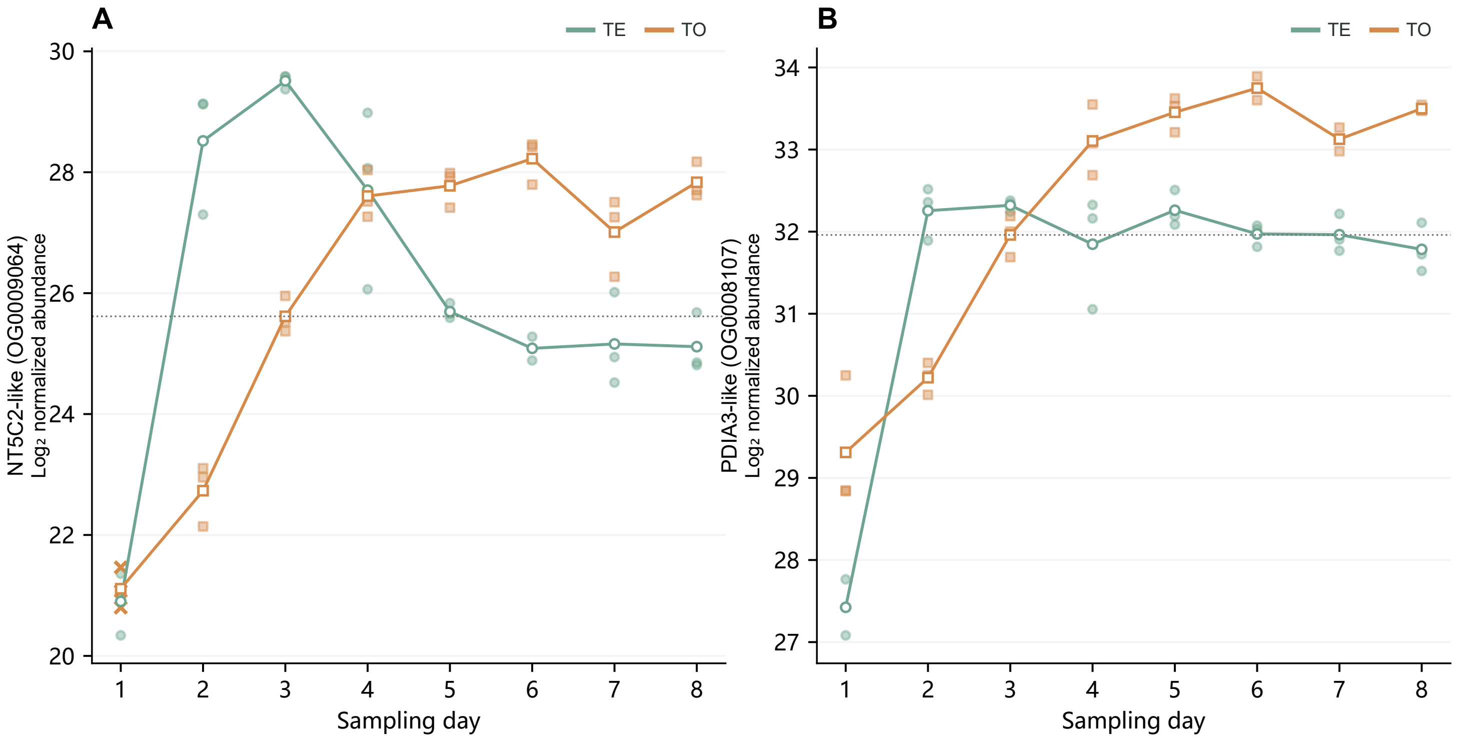


**Panels A, B · 1 of 3**

**Supplementary Figure S6.** Protein-entry trajectories underlying cross-day comparisons. (A, B) NT5C2-like and PDIA3-like examples; dotted lines mark TO D3. (C–N) Twelve representatives selected by a fixed contribution-ranking rule: three relative-proximity, three residual-difference, three positive-direction and three negative-direction examples. Points show individual pools, crosses mark imputed values and lines connect the three-pool $log_2$ means. All panels use processed normalized abundance. Names denote reviewed homologous or family annotations of the quantified orthogroup entries. C–N are ordered as listed in representative_features.tsv in Supplementary Table S12; annotation and source checks accompany that table. TE, *Teleogryllus emma*; TO, *Teleogryllus occipitalis*.

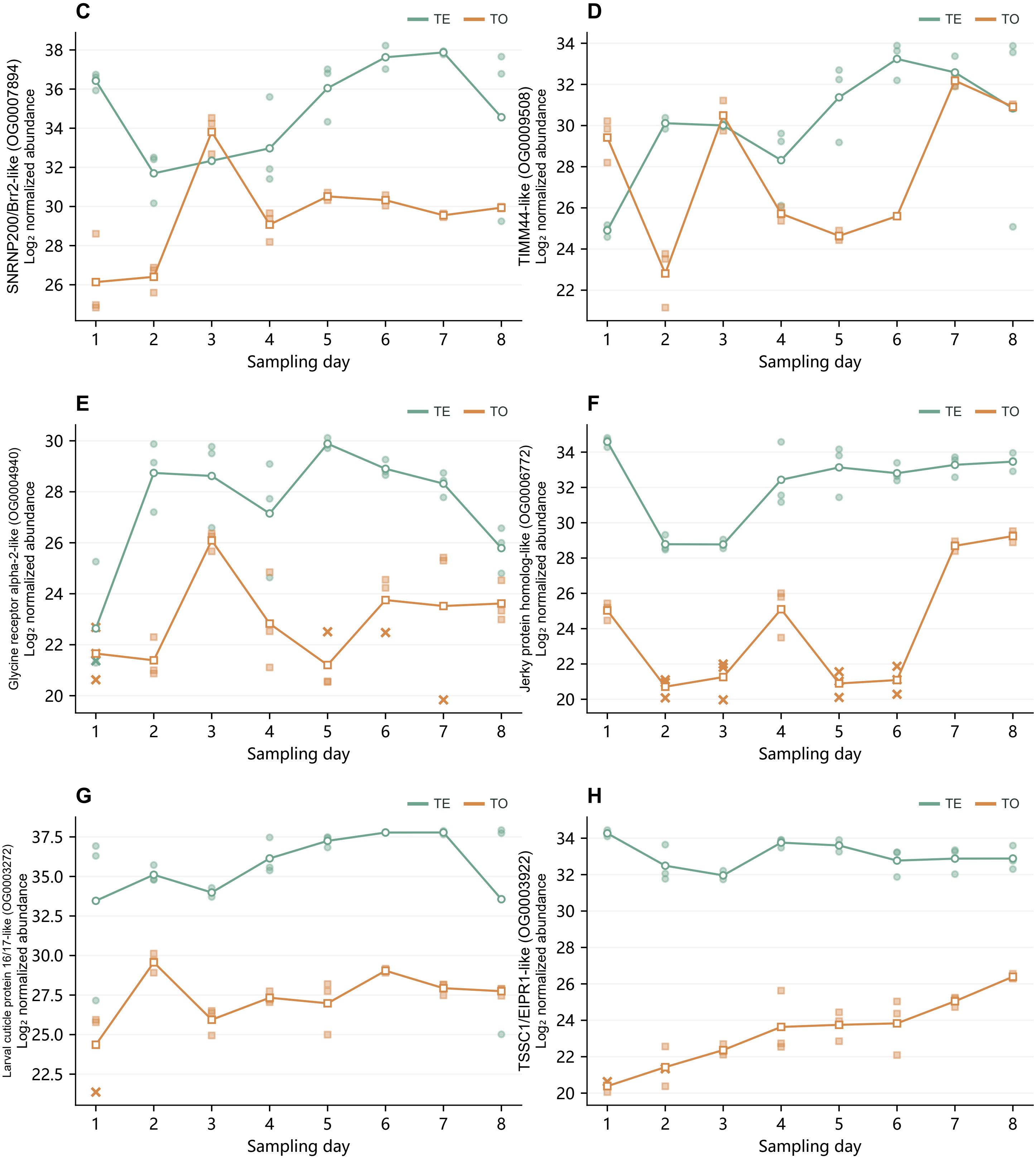


**Panels C–H · 2 of 3**

**Supplementary Figure S6.** Protein-entry trajectories underlying cross-day comparisons. (A, B) NT5C2-like and PDIA3-like examples; dotted lines mark TO D3. (C–N) Twelve representatives selected by a fixed contribution-ranking rule: three relative-proximity, three residual-difference, three positive-direction and three negative-direction examples. Points show individual pools, crosses mark imputed values and lines connect the three-pool $\log_2$ means. All panels use processed normalized abundance. Names denote reviewed homologous or family annotations of the quantified orthogroup entries. C–N are ordered as listed in representative_features.tsv in Supplementary Table S12; annotation and source checks accompany that table. TE, *Teleogryllus emma*; TO, *Teleogryllus occipitalis*.

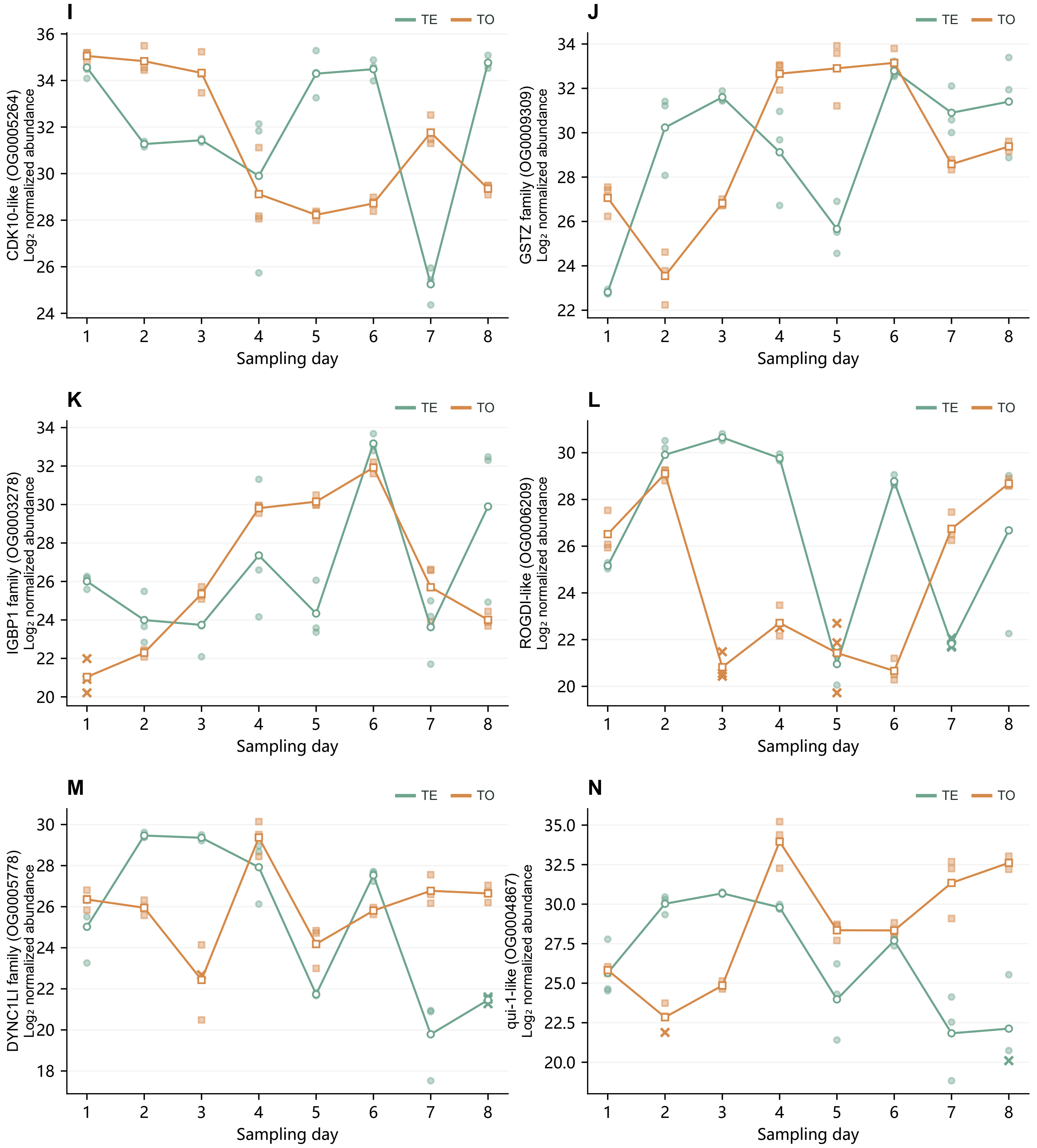



**Panels I–N · 3 of 3**

**Supplementary Figure S6.** Protein-entry trajectories underlying cross-day comparisons. (A, B) NT5C2-like and PDIA3-like examples; dotted lines mark TO D3. (C–N) Twelve representatives selected by a fixed contribution-ranking rule: three relative-proximity, three residual-difference, three positive-direction and three negative-direction examples. Points show individual pools, crosses mark imputed values and lines connect the three-pool $\log_2$ means. All panels use processed normalized abundance. Names denote reviewed homologous or family annotations of the quantified orthogroup entries. C–N are ordered as listed in representative_features.tsv in Supplementary Table S12; annotation and source checks accompany that table. TE, *Teleogryllus emma*; TO, *Teleogryllus occipitalis*.
