## Supplementary_Table_Guide for "Embryonic proteome trajectories diverge early between a diapausing and a non-diapausing *Teleogryllus* cricket"

Supplementary Tables S1–S14
Embryonic proteome trajectories diverge early between a diapausing and a non-diapausing Teleogryllus cricket

Extract the outer ZIP first. S8 opens in Excel. Extract each of the other 13 ZIP files separately to keep its data files and notes together.

S1    05_Supplementary_Table_S01_data_collection_bioRxiv.zip
      Sample metadata and the unified 1,909 × 48 LFQ matrix.
S2    05_Supplementary_Table_S02_data_collection_bioRxiv.zip
      Definitions and complete results for the omnibus, adjacent-interval, cross-scale, within-species and D3–D5 summary contrasts, including effect estimates, uncertainty and BH-adjusted P values. Adjacent-interval significance counts are also reported by feature stratum under the original multiple-testing adjustment.
S3    05_Supplementary_Table_S03_data_collection_bioRxiv.zip
      PCA centroid coordinates, adjacent displacements and D4/D8 influence summaries.
S4    05_Supplementary_Table_S04_data_collection_bioRxiv.zip
      C1–C10 memberships and centroids for the 1,909 proteins, with c = 6 and c = 9 resolution-sensitivity mappings.
S5    05_Supplementary_Table_S05_data_collection_bioRxiv.zip
      All-cluster ORA results with corrected fold enrichment and annotation-matched backgrounds.
S6    05_Supplementary_Table_S06_data_collection_bioRxiv.zip
      Complete ranked-list GSEA results, including explicit unavailable-statistic rows.
S7    05_Supplementary_Table_S07_data_collection_bioRxiv.zip
      Orthogroup strata, annotation coverage, term mappings and evidence supporting protein names.
S8    05_Supplementary_Table_S08_GO_shifts_bioRxiv.xlsx
      Original exploratory direction-resolved GO results.
S9    05_Supplementary_Table_S09_clusters_bioRxiv.zip
      Functional composition and temporal profiles of all ten clusters.
S10    05_Supplementary_Table_S10_CAMERA_bioRxiv.zip
      GO correlation-sensitivity analysis.
S11    05_Supplementary_Table_S11_sensitivity_bioRxiv.zip
      Preprocessing, observed-data support and clustering sensitivity.
S12    05_Supplementary_Table_S12_cross_day_bioRxiv.zip
      Cross-day state, direction and protein contributions.
S13    05_Supplementary_Table_S13_egg_size_bioRxiv.zip
      Egg-size measurements and calibration.
S14    05_Supplementary_Table_S14_MS_evidence_bioRxiv.zip
      Proteome Discoverer identification evidence: protein confidence and peptide counts, peptide sequences and protein mappings, precursor charge states, and coded input-file dates for the 48 samples.

Read the original indexes and notes inside each collection. Identifiers and field names in source files are retained for matching. The primary interaction is the TE change minus the TO change. The descriptive GO results in S8 and the corresponding sensitivity comparisons in S10 use the opposite interaction orientation. Within-species changes retain their original sign.
