## Supplementary_Table_S01 for "Embryonic proteome trajectories diverge early between a diapausing and a non-diapausing *Teleogryllus* cricket": README.txt

Supplementary Table S1: file collection

Sample metadata and the log2, filtered and imputed 1,909-feature by 48-sample analysis matrix. These are processed abundances, not raw LFQ intensities. Each proteomics sample contains five pooled eggs.

Data files are exact byte copies of the established analysis outputs. Source file names and technical identifiers are retained to support joins and reproducibility. Historical computation/adoption fields, where present, record source provenance and are not new manuscript claims. No scientific values were recalculated for this package. Read the manuscript Methods and this guide when selecting primary versus secondary statistics.
