## Supplementary_Table_S02 for "Embryonic proteome trajectories diverge early between a diapausing and a non-diapausing *Teleogryllus* cricket": README.txt

Supplementary Table S2: file collection

Complete omnibus and contrast results. public_term and formula define each contrast; source role IDs are technical join keys, not biological findings. adj.P.Val_family is the primary correction. The omnibus and each adjacent contrast use 1,909 tests separately; the three cross-scale contrasts are adjusted jointly across 5,727 tests. Pooled adjacent and per-cross-scale detail adjustments are secondary, not interchangeable with the primary values. The D3-D5 estimate is dependent on the adjacent contrasts.

Data files are exact byte copies of the established analysis outputs. Source file names and technical identifiers are retained to support joins and reproducibility. Historical computation/adoption fields, where present, record source provenance and are not new manuscript claims. No scientific values were recalculated for this package. Read the manuscript Methods and this guide when selecting primary versus secondary statistics.

Adjacent effect magnitude summary: absolute and signed TE-minus-TO log2 interval interaction estimates, using all estimable rows with non-placeholder P values. Reference and observed matched analyses use the same 1,263 features estimable across the seven observed-data intervals. Quartiles use linear interpolation. Counts retain the reporting decisions from the corresponding original models.

Adjacent significance by stratum tabulates the original full-matrix reporting flags by the sequence-comparability stratum in Supplementary Table S7. The original 1,909-feature BH families are retained. No subset model was fitted.
