## Supplementary_Table_S03 for "Embryonic proteome trajectories diverge early between a diapausing and a non-diapausing *Teleogryllus* cricket": README.txt

Supplementary Table S3: file collection

Descriptive PCA scores, variance, centroids and distances, with the existing fixed-basis/fixed-fit pool influence analyses. These are not new leave-one-out model refits or independent validation.

Data files are exact byte copies of the established analysis outputs. Source file names and technical identifiers are retained to support joins and reproducibility. Historical computation/adoption fields, where present, record source provenance and are not new manuscript claims. No scientific values were recalculated for this package. Read the manuscript Methods and this guide when selecting primary versus secondary statistics.
