## Supplementary_Table_S04 for "Embryonic proteome trajectories diverge early between a diapausing and a non-diapausing *Teleogryllus* cricket": README.txt

Supplementary Table S4: file collection

The c=10 maximum-membership partition, all memberships, centroids and standardized effect summaries. Resolution comparison files retain additional evaluated resolutions for transparency; c=6 and c=9 are the manuscript comparisons. A mathematical cluster is not an independently validated biological module.

Data files are exact byte copies of the established analysis outputs. Source file names and technical identifiers are retained to support joins and reproducibility. Historical computation/adoption fields, where present, record source provenance and are not new manuscript claims. No scientific values were recalculated for this package. Read the manuscript Methods and this guide when selecting primary versus secondary statistics.
