## Supplementary_Table_S05 for "Embryonic proteome trajectories diverge early between a diapausing and a non-diapausing *Teleogryllus* cricket": README.txt

Supplementary Table S5: file collection

Complete and thresholded ORA results. Foreground and background sizes are annotation matched. Fold enrichment is kN/(nM). ORA has no direction, and overlapping terms do not represent independent biological processes.

Data files are exact byte copies of the established analysis outputs. Source file names and technical identifiers are retained to support joins and reproducibility. Historical computation/adoption fields, where present, record source provenance and are not new manuscript claims. No scientific values were recalculated for this package. Read the manuscript Methods and this guide when selecting primary versus secondary statistics.
