## Supplementary_Table_S06 for "Embryonic proteome trajectories diverge early between a diapausing and a non-diapausing *Teleogryllus* cricket": README.txt

Supplementary Table S6: file collection

Complete GSEA results, signed rankings and the corrected TRUE-only significant subset. The complete table preserves unavailable-statistic rows. The superseded significant export that included unavailable rows is deliberately not distributed. NES must be read with the contrast formula.

Data files are exact byte copies of the established analysis outputs. Source file names and technical identifiers are retained to support joins and reproducibility. Historical computation/adoption fields, where present, record source provenance and are not new manuscript claims. No scientific values were recalculated for this package. Read the manuscript Methods and this guide when selecting primary versus secondary statistics.
