## Supplementary_Table_S07 for "Embryonic proteome trajectories diverge early between a diapausing and a non-diapausing *Teleogryllus* cricket": README.txt

Supplementary Table S7: file collection

Orthogroup structure, annotation coverage, term-to-orthogroup mappings and naming evidence. The identity master includes evidence/proposal and disposition columns; it is NOT a declaration that every proposed display name is approved. Sequence opportunity is not observed peptide-level validation.

Data files are exact byte copies of the established analysis outputs. Source file names and technical identifiers are retained to support joins and reproducibility. Historical computation/adoption fields, where present, record source provenance and are not new manuscript claims. No scientific values were recalculated for this package. Read the manuscript Methods and this guide when selecting primary versus secondary statistics.
