## Supplementary_Table_S09 for "Embryonic proteome trajectories diverge early between a diapausing and a non-diapausing *Teleogryllus* cricket": README.md

# Supplementary Table S9

All ten existing profiles are accounted for. The 451 primary significant ORA rows are annotation records, not independent processes. The two profiles with no primary ORA term retain their temporal descriptions. Counts and centroids are copied from existing sources; no new clustering or enrichment was run. Fields containing source adoption labels preserve provenance rather than new adoption decisions.
