## Supplementary_Table_S10 for "Embryonic proteome trajectories diverge early between a diapausing and a non-diapausing *Teleogryllus* cricket": README.md

# Supplementary Table S10 — GO correlation sensitivity

## Analysis basis
The common LFQ basis is 1,909 orthogroups x 48 samples. The cross-species-comparable stratum contains 1,729 orthogroups; its GO-mapped subset contains 1,534. These are nested sets, not competing protein totals. The same existing imputed log2 abundances, GO mapping, eligible sets and contrasts were retained. No additional imputation or exclusion was made.

There are 6,612 GO terms and 24 signed contrasts, hence 158,688 records per policy. Term membership is at least 3 and at most 80% of the 1,534 mapped features. BH is applied within each contrast x namespace family: 72 families per policy, 216 across three policies. Counts below are GO-term-by-contrast records, not unique or independent biological processes.

## Method and interpretation
R 4.3.3; limma 3.58.1; 16-group design; 32 residual degrees of freedom; rank CAMERA with use.ranks=TRUE, trend.var=FALSE, allow.neg.cor=FALSE. The primary setting estimates non-negative residual inter-protein correlation per set. fixed_0 is a statistic control; fixed_0.01 is a sensitivity comparison. The latter is not promoted to primary because it retains significance.

The original Mann-Whitney procedure ranks signed log2 abundance changes. CAMERA ranks moderated statistics. In this implementation the estimated-correlation rank test uses df=32, whereas fixed-correlation tests use df=Inf. Thus the policies and original test are not identical estimands or a pure correlation-only isolation experiment.

At BH q <= 0.05, the original test has 2,384 records. CAMERA has 0 under estimated_nonnegative, 1,458 under fixed_0, and 170 under fixed_0.01. The latter two retain 1,021 and 169 original significant records, respectively, with matching median-shift signs. The estimated analysis limits GO-level inference, but does not invalidate the observed medians or prove absence of biology. This check does not test or validate the separate cluster ORA and GSEA analyses.

## Files
- GO_CAMERA_COMPLETE.tsv: all 476,064 test records, including original effects/q and policy-specific CAMERA results.
- GO_CAMERA_FAMILY_SUMMARY.tsv: all 216 BH families.
- POLICY_SUMMARY.tsv: three policy totals and intersections with the original results.
- SIX_CONTEXT_COMPARISON.tsv: 144 term x contrast rows; original effect/q and all three CAMERA q values side by side.
- GO_CAMERA_SIX_MANUSCRIPT_CONTEXTS.tsv: the same six terms in long format, 432 rows.
- CENTERED_PROBABILITY_NORMALIZATION.tsv: 54 technical probability-normalization records.
- FILE_INDEX.tsv: file bytes and SHA-256, excluding the index itself.

## Exact-centre two-sided probability normalization
The installed rank-test helper applies continuity correction to its two one-sided tails. For U exactly equal to m(N-m)/2, both tails can exceed 0.5, so the unbounded expression 2*min(tails) can exceed 1. We used min(1,2*min(tails)) only after verifying exact equality at the null centre, finite valid one-sided tails and exact reconstruction of the original probability. This is not an empirical numerical tolerance or a change in the significance threshold. All other probabilities remain unchanged. The 54 affected records (18 per policy) have normalized P=1. Independent checking confirmed that no BH-adjusted value changed (maximum difference zero); independent BH recomputation agreed within 4.6e-15.

Reference: Wu D, Smyth GK. Camera: a competitive gene set test accounting for inter-gene correlation. Nucleic Acids Res. 2012;40:e133. doi:10.1093/nar/gks461. This is reference 33 in the manuscript.

## English reader export
The redundant Chinese translation column was omitted from SIX_CONTEXT_COMPARISON.tsv. GO identifiers, English term names, row order and all numerical/status tokens remain unchanged.
