## Supplementary_Table_S11 for "Embryonic proteome trajectories diverge early between a diapausing and a non-diapausing *Teleogryllus* cricket": README.txt

Supplementary Table S11 — preprocessing, observed support and clustering
Read Supplementary Methods sections 1–3.
preprocessing_audit: counts and global imputation distribution.
sample_missingness_decomposition / missing_mask_1909: sample-level provenance and retained-cell mask.
variant_manifest: 11 input settings; REF_OFFICIAL is the primary input.
limma_all_summary / limma_count_ranges: estimable denominators and BH-significant counts. L01–L07 = D1–D2 through D7–D8 TE-change minus TO-change; L08 = late TE minus TO mean; L09 = TE-minus-TO late-versus-early change; L10 = TE-minus-TO D1–D8 change; OMNIBUS_7DF = species-by-time omnibus test. Retained-NA rows use their own estimable denominator; contrast definitions and adjustment families are in the manuscript and Table S2.
D1D2_geometry_claim_check: within-species displacement, separately from interaction tests.
late_vs_TO3 files: previously completed full-space nearest-neighbour summaries; expanded comparisons in Table S12.
complete_cluster_coverage / frozen_membership_complete_curves: complete observations with original memberships; these are not new fitted clusters.
comparison_metrics / cluster_correspondence / aligned_center_shapes / changed_assignments: 55 fixed-c=10 fits, aligned to the primary solution. Shape and member assignment are separate summaries.
cluster_observed_support / cell_support_summary / feature_contrast_estimability: observed support and estimability.
multistart_run_metrics / pairwise_stability / per_resolution_summary / resolution_shortlist / adjacent_resolution_flow: 510 fits for c=4–20 and 7,395 within-resolution pairs; best quintile is six starts. Smaller c values provide a coarse-resolution shortlist. The manuscript uses c=10 for finer description.
selected_annotation_cohort_observed_support: 17 previously named annotation cohorts; this is a targeted coverage summary, not a rerun of ORA.
Column names, row counts and file hashes are in SCHEMA.tsv and FILE_MANIFEST.tsv.
