## Supplementary_Table_S12 for "Embryonic proteome trajectories diverge early between a diapausing and a non-diapausing *Teleogryllus* cricket": Candidate_profile_heatmaps.pdf

Candidate rows 1-40; shared 16-cell z scale

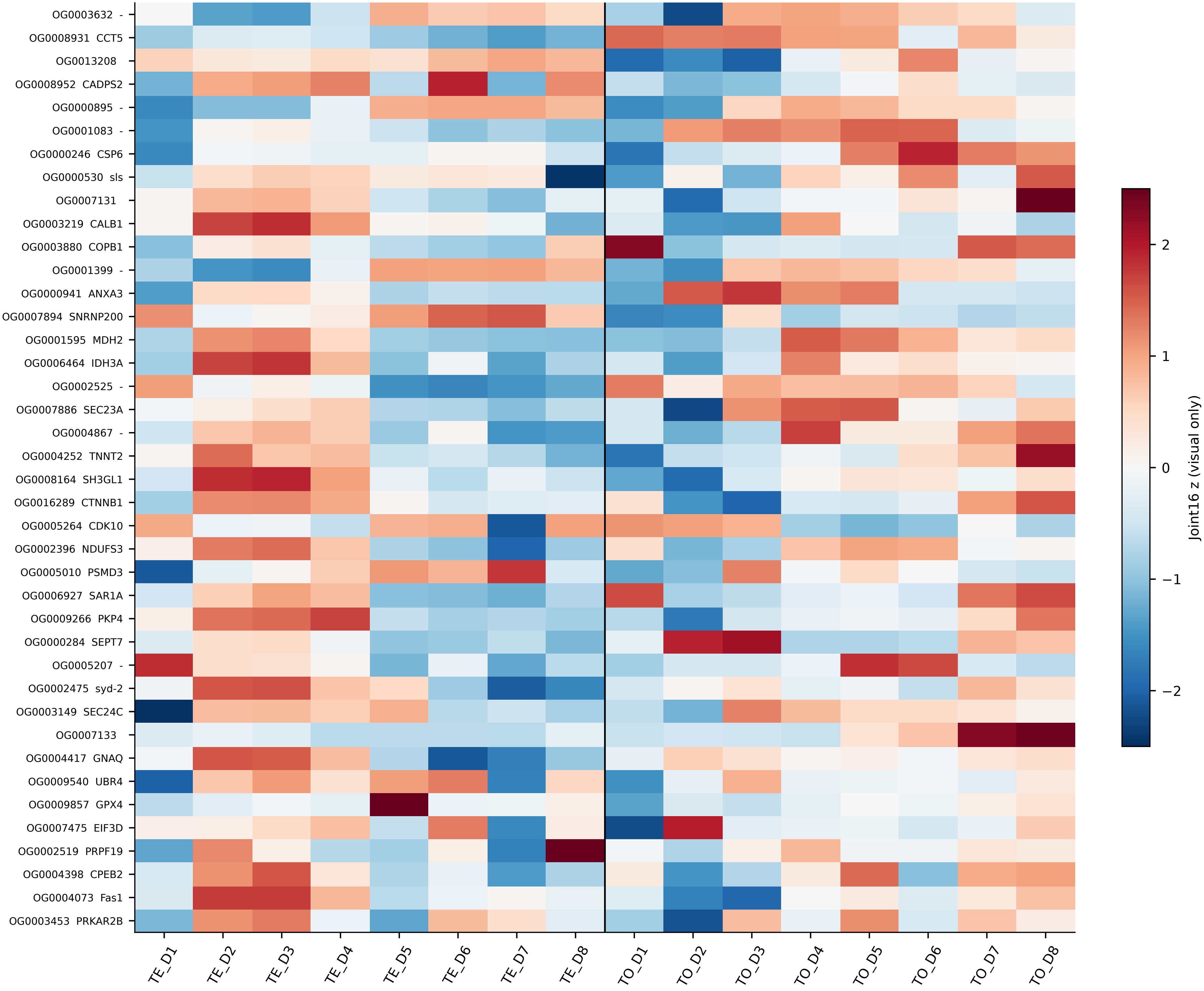

Candidate rows 41-80; shared 16-cell z scale

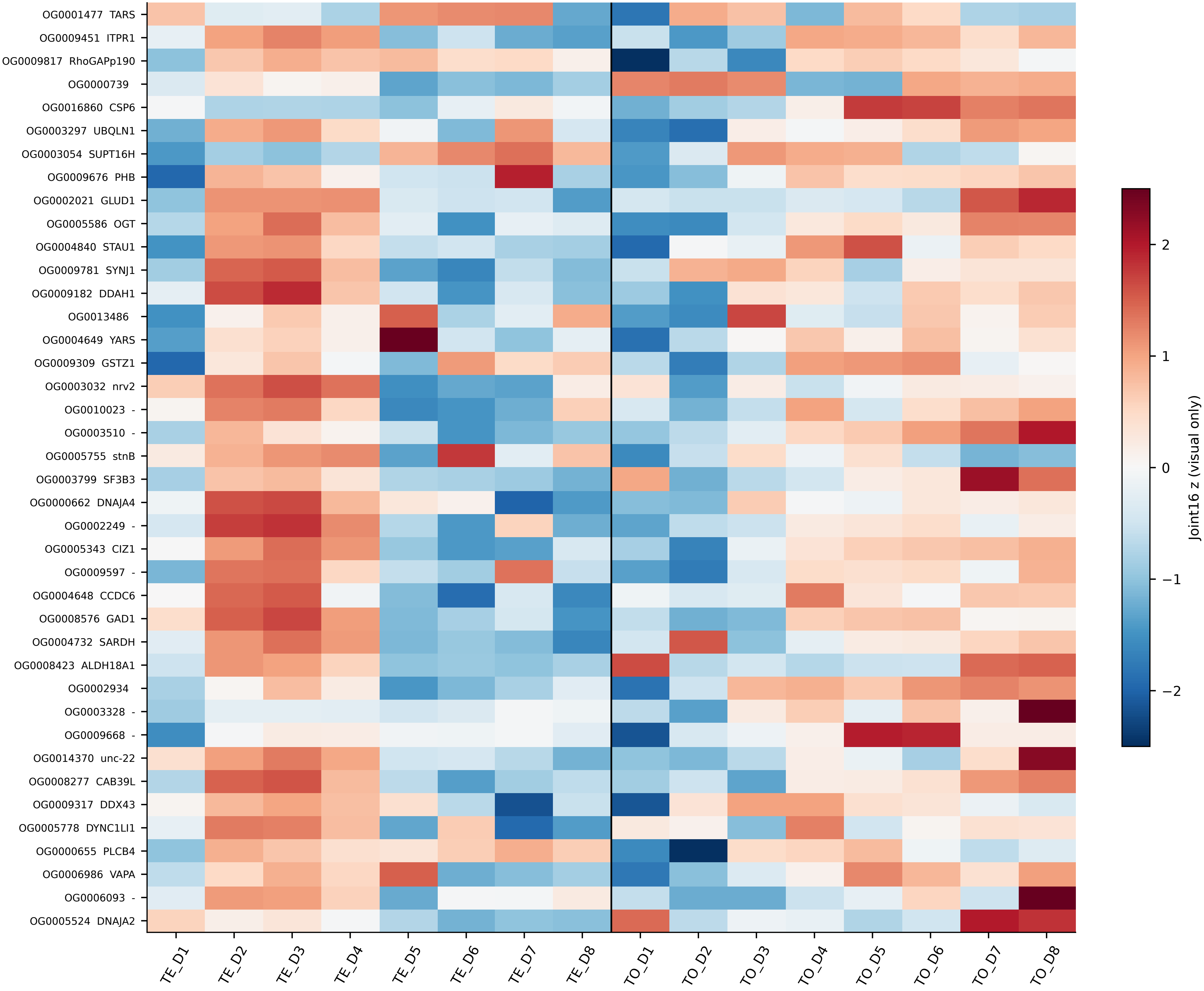

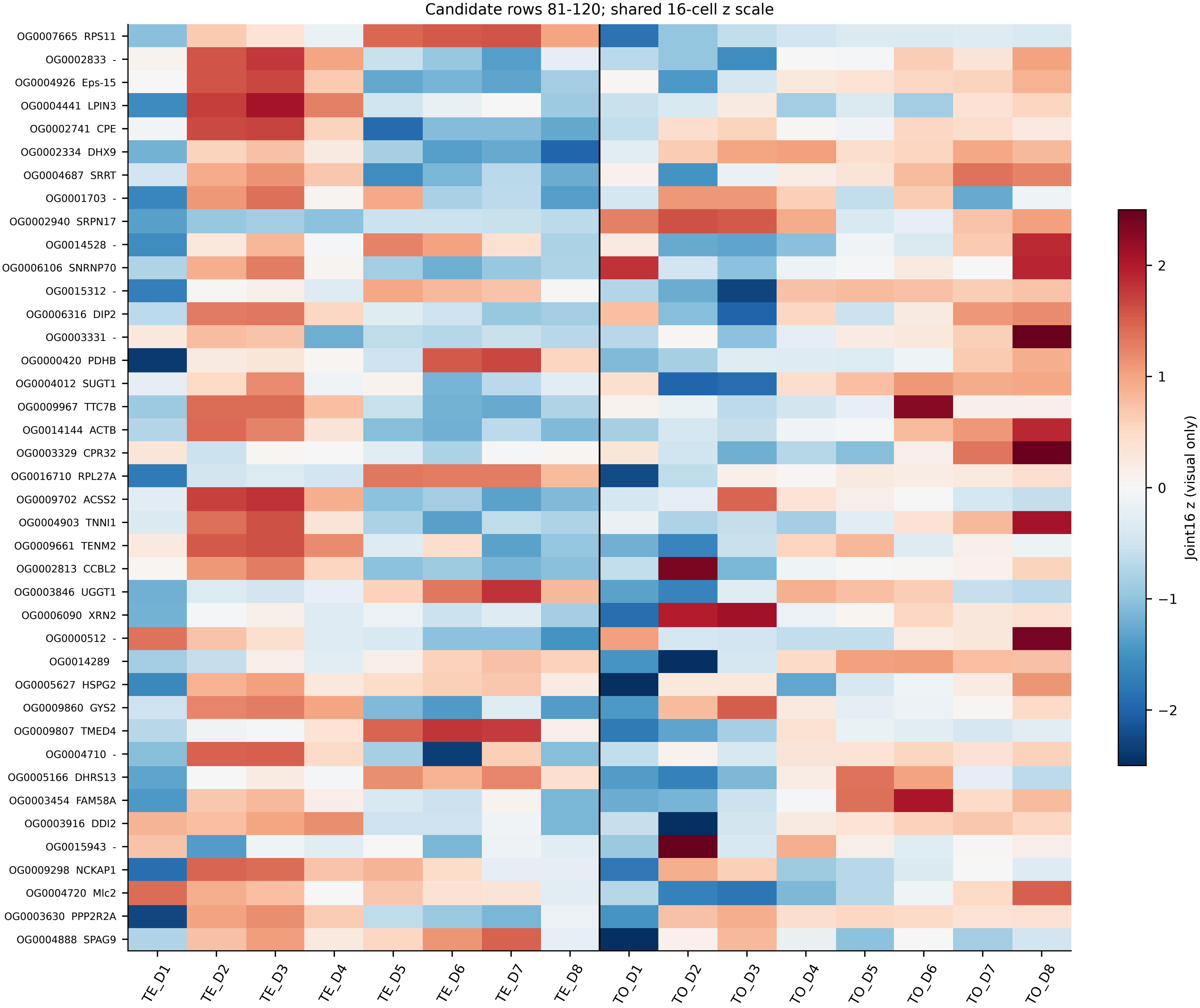

Candidate rows 81-120; shared 16-cell z scale
OG0007665 RPS11
OG0002833 -
OG0004926 Eps-15
OG0004441 LPIN3
OG0002741 CPE
OG0002334 DHX9
OG0004687 SRRT
OG0001703 -
OG0002940 SRPN17
OG0014528 -
OG0006106 SNRNP70
OG0015312 -
OG0006316 DIP2
OG0003331 -
OG0000420 PDHB
OG0004012 SUGT1
OG0009967 TTC7B
OG0014144 ACTB
OG0003329 CPR32
OG0016710 RPL27A
OG0009702 ACSS2
OG0004903 TNNI1
OG0009661 TENM2
OG0002813 CCBL2
OG0003846 UGGT1
OG0006090 XRN2
OG0000512 -
OG0014289
OG0005627 HSPG2
OG0009860 GYS2
OG0009807 TMED4
OG0004710 -
OG0005166 DHRS13
OG0003454 FAM58A
OG0003916 DDI2
OG0015943 -
OG0009298 NCKAP1
OG0004720 Mlc2
OG0003630 PPP2R2A
OG0004888 SPAG9
TE_D1
TE_D2
TE_D3
TE_D4
TE_D5
TE_D6
TE_D7
TE_D8
TO_D1
TO_D2
TO_D3
TO_D4
TO_D5
TO_D6
TO_D7
TO_D8
2
1
0
−1
−2
Joint16 z (visual only)

Candidate rows 121-160; shared 16-cell z scale

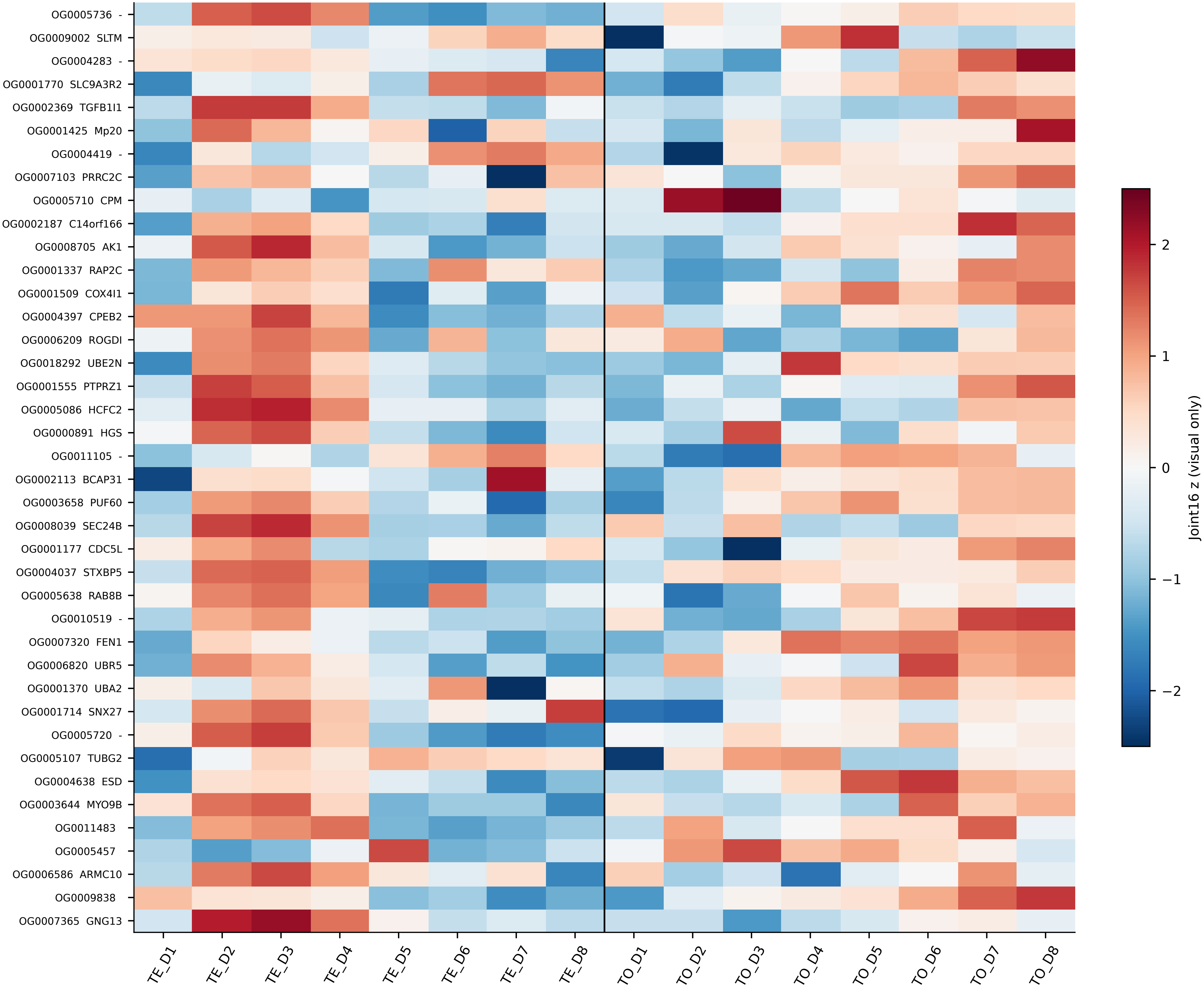

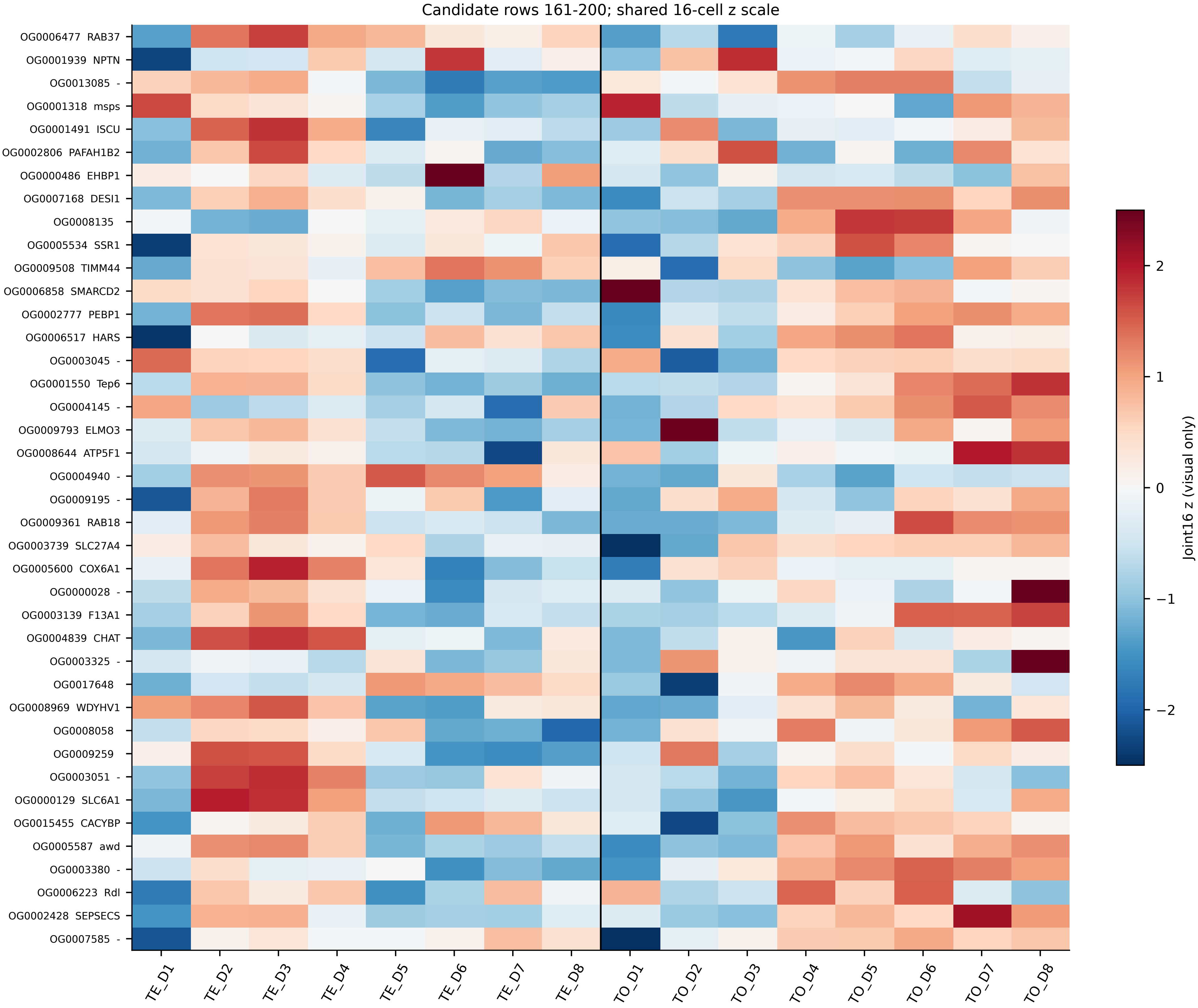

Candidate rows 161-200; shared 16-cell z scale
OG0006477 RAB37
OG0001939 NPTN
OG0013085 -
OG0001318 msps
OG0001491 ISCU
OG0002806 PAFAH1B2
OG0000486 EHBP1
OG0007168 DESI1
OG0008135
OG0005534 SSR1
OG0009508 TIMM44
OG0006858 SMARCD2
OG0002777 PEBP1
OG0006517 HARS
OG0003045 -
OG0001550 Tep6
OG0004145 -
OG0009793 ELMO3
OG0008644 ATP5F1
OG0004940 -
OG0009195 -
OG0009361 RAB18
OG0003739 SLC27A4
OG0005600 COX6A1
OG0000028 -
OG0003139 F13A1
OG0004839 CHAT
OG0003325 -
OG0017648
OG0008969 WDYHV1
OG0008058
OG0009259
OG0003051 -
OG0000129 SLC6A1
OG0015455 CACYBP
OG0005587 awd
OG0003380 -
OG0006223 Rdl
OG0002428 SEPSECS
OG0007585 -
TE_D1
TE_D2
TE_D3
TE_D4
TE_D5
TE_D6
TE_D7
TE_D8
TO_D1
TO_D2
TO_D3
TO_D4
TO_D5
TO_D6
TO_D7
TO_D8
2
1
0
−1
−2
Joint16 z (visual only)

Candidate rows 201-240; shared 16-cell z scale

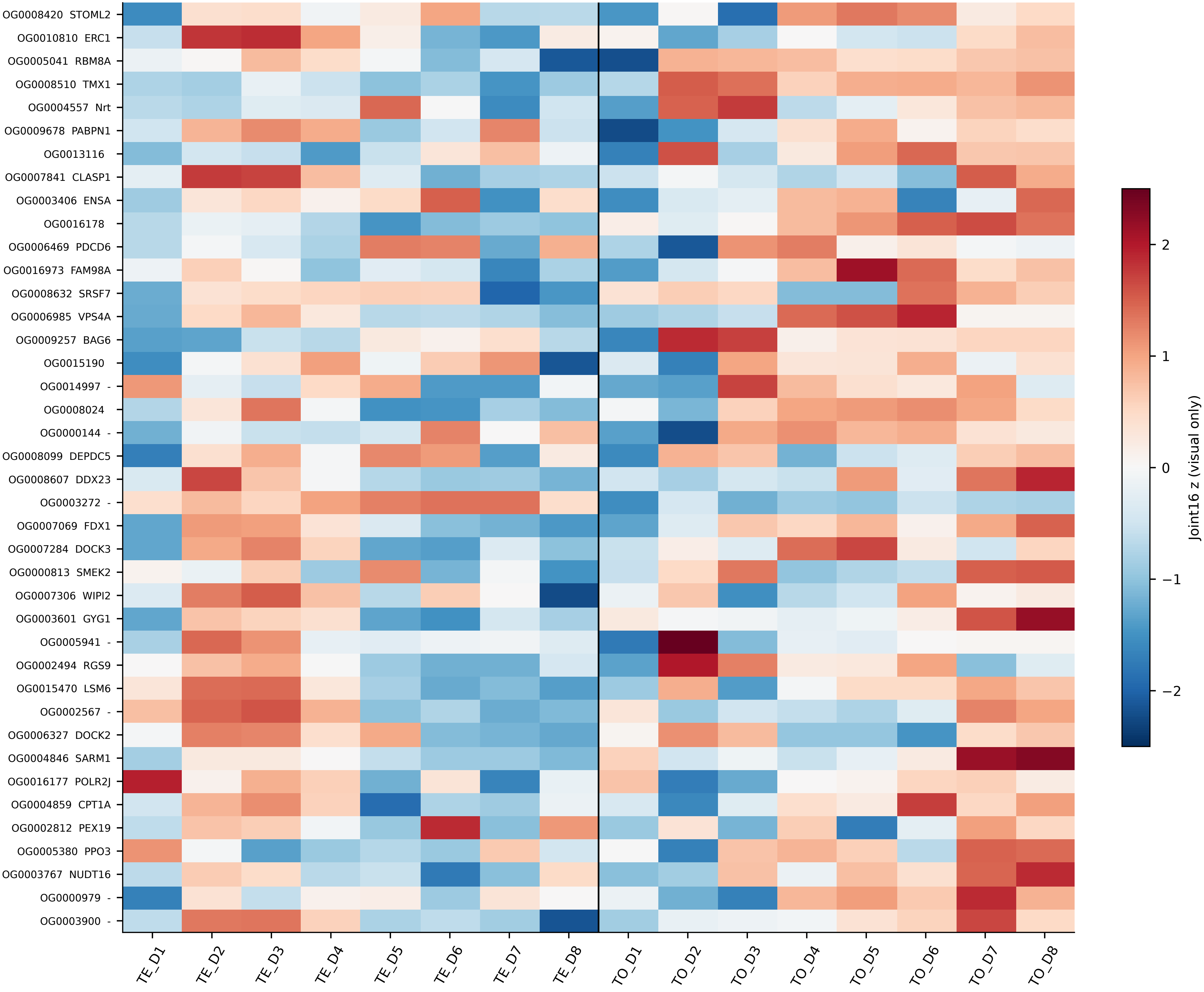

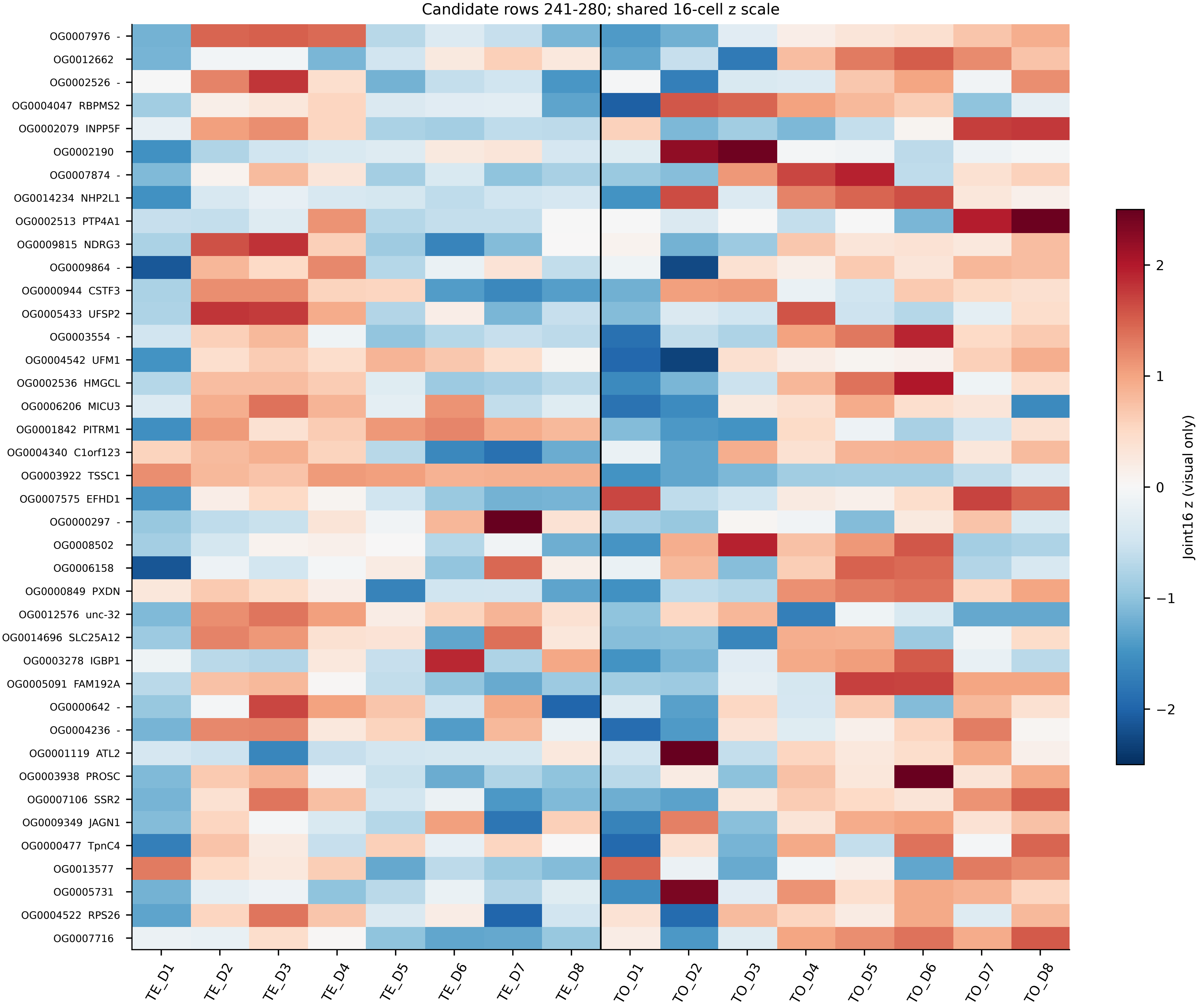

Candidate rows 241-280; shared 16-cell z scale
OG0007976 -
OG0012662
OG0002526 -
OG0004047 RBPMS2
OG0002079 INPP5F
OG0002190
OG0007874 -
OG0014234 NHP2L1
OG0002513 PTP4A1
OG0009815 NDRG3
OG0009864 -
OG0000944 CSTF3
OG0005433 UFSP2
OG0003554 -
OG0004542 UFM1
OG0002536 HMGCL
OG0006206 MICU3
OG0001842 PITRM1
OG0004340 C1orf123
OG0003922 TSSC1
OG0007575 EFHD1
OG0000297 -
OG0008502
OG0006158
OG0000849 PXDN
OG0012576 unc-32
OG0014696 SLC25A12
OG0003278 IGBP1
OG0005091 FAM192A
OG0000642 -
OG0004236 -
OG0001119 ATL2
OG0003938 PROSC
OG0007106 SSR2
OG0009349 JAGN1
OG0000477 TpnC4
OG0013577
OG0005731
OG0004522 RPS26
OG0007716
TE_D1
TE_D2
TE_D3
TE_D4
TE_D5
TE_D6
TE_D7
TE_D8
TO_D1
TO_D2
TO_D3
TO_D4
TO_D5
TO_D6
TO_D7
TO_D8
2
1
0
−1
−2
Joint16 z (visual only)

Candidate rows 281-320; shared 16-cell z scale

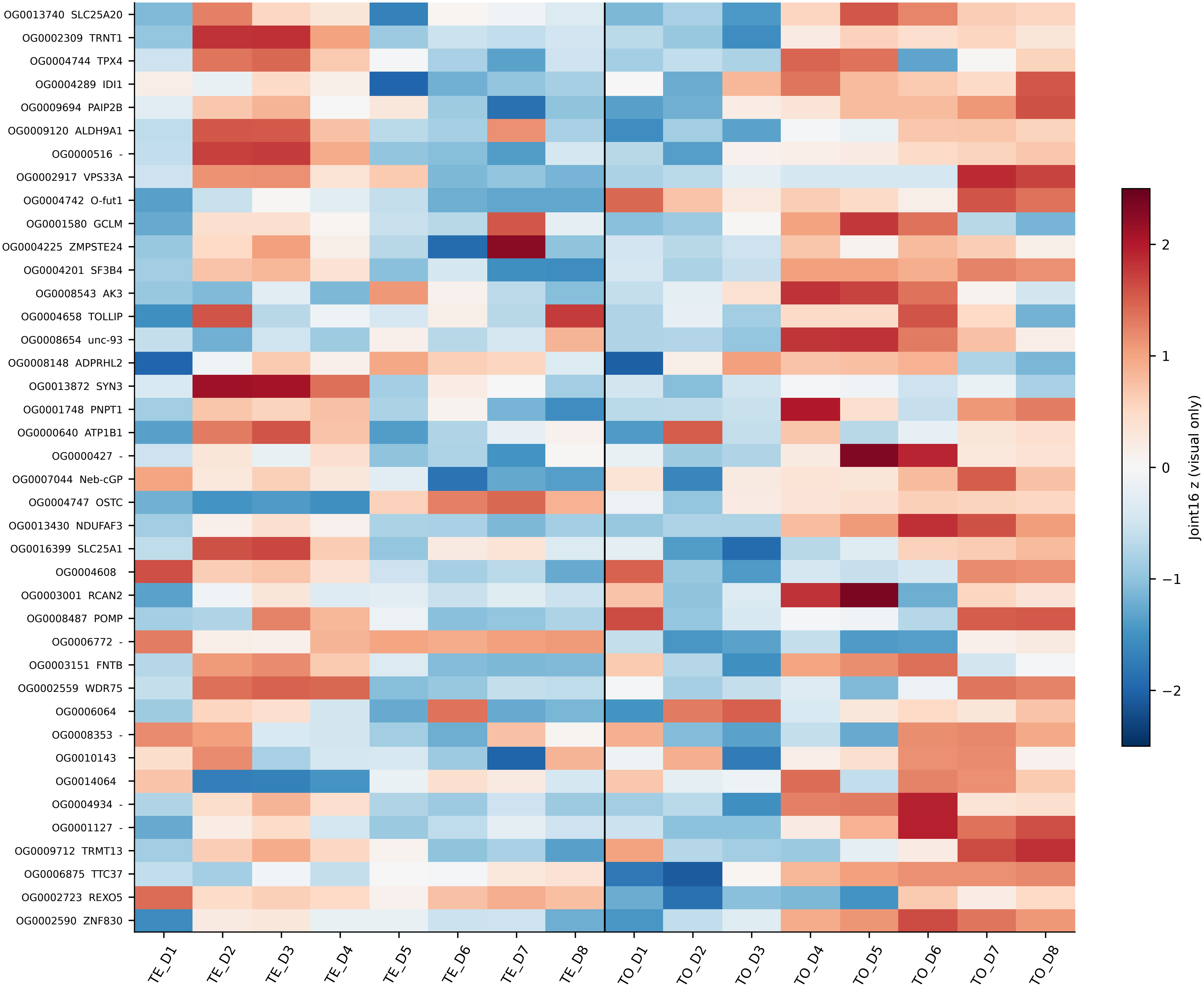

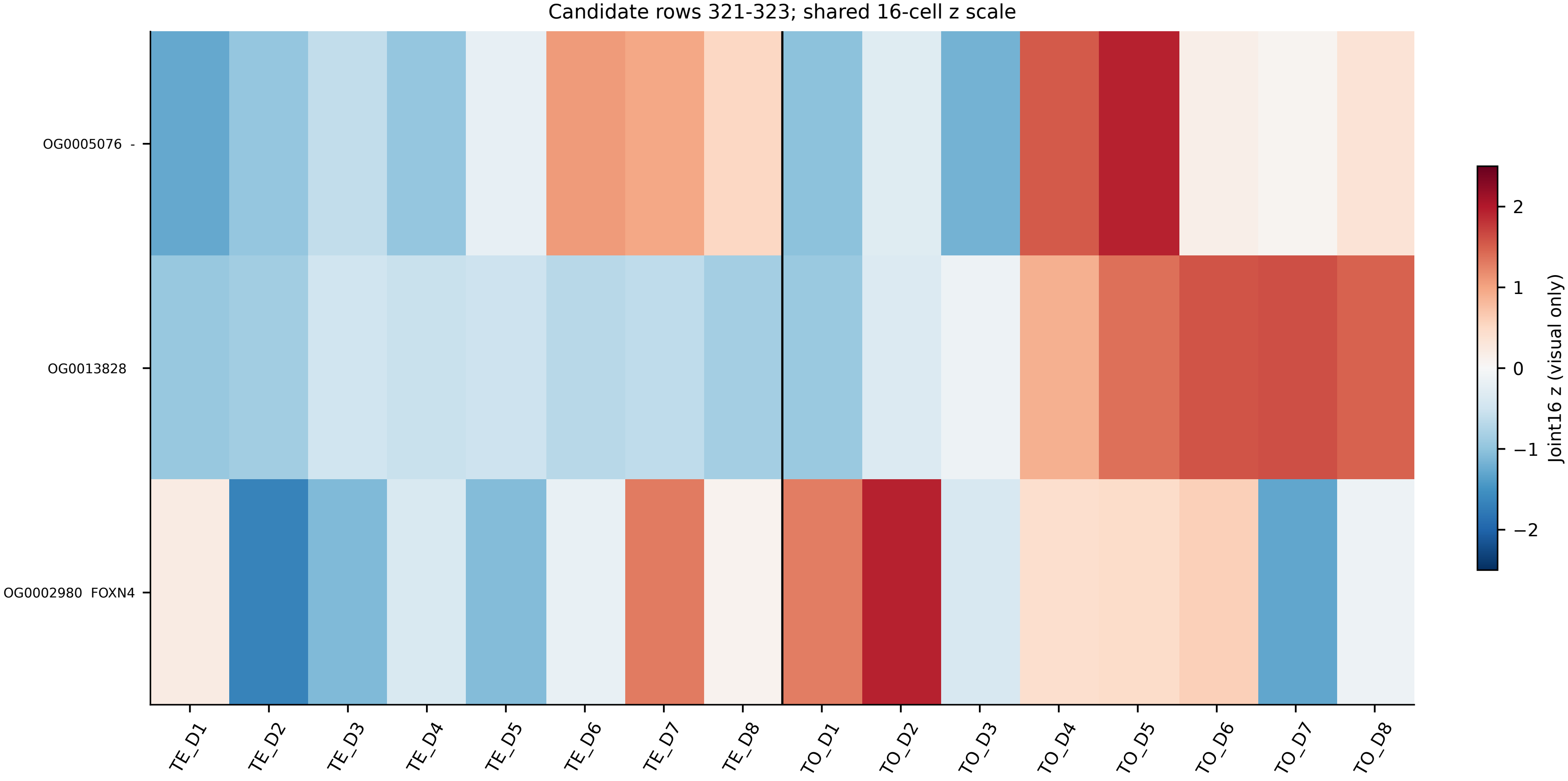

Candidate rows 321-323; shared 16-cell z scale
OG0005076 -
OG0013828
OG0002980 FOXN4
TE_D1
TE_D2
TE_D3
TE_D4
TE_D5
TE_D6
TE_D7
TE_D8
TO_D1
TO_D2
TO_D3
TO_D4
TO_D5
TO_D6
TO_D7
TO_D8
2
1
0
−1
−2
Joint16 z (visual only)
