## Supplementary_Table_S12 for "Embryonic proteome trajectories diverge early between a diapausing and a non-diapausing *Teleogryllus* cricket": README.txt

Supplementary Table S12 — cross-day patterns
Read Supplementary Methods sections 4–6.
Scope: four feature sets FULL1909 / BOTH1729 / COMPLETE960 / BOTH_COMPLETE; 24 unique numeric configurations. REF_OFFICIAL identifies the reference input. The universe column and variant_manifest in S11 identify each calculation.
geometry_by_dimension / geometry_pool_influence: all 64 pairs and updated ranks after pool omission.
direction_all49 / direction_pool_influence / focus_direction_sensitivity: all 49 directions, eight focal pairs and sensitivity.
pc_distance_all64 / pc_advantage_all28: squared distances and relative TO-D3 advantages by PC. Distance fractions and squared-distance fractions have distinct columns.
reference/: cell means and complete feature-level reference decompositions. r is signed TE-late minus TO-D3 log2 abundance; r2 is its square. Positive a favours TO D3 relative to the stated competitor. b is a contribution to aggregate cosine. Absolute contribution shares use sums of absolute contributions.
state_pool_influence / support tables: related-pool deletion and observed/imputed support.
display_candidate_union: 323 entries selected by the fixed display rule; representative_features: 12 preselected examples, ordered as supplementary figure S6 C–N. all51_supported_state_rows: relative-proximity support, with signed abundance differences retained.
Candidate_profile_heatmaps.pdf and heatmap_joint16_z_source.tsv: all 323 display entries over the joint 16 conditions. Colour shows a feature's standardized shape, using a joint mean and SD; these z values are for display. Listed gene labels are annotation matches, with reviewed names and conflicts in annotation_name_audit.tsv.
feature_identity_and_annotation / annotation_name_audit / GO_candidate_composition: identifiers, reviewed naming and descriptive GO composition; overlapping GO groups are not additive.
reference_pool_values: pool values and observed/imputed indicators for the displayed entries, with cell means in reference/cell_mean_log2.
contribution_mass_and_concentration / fixed_top1_top5_influence: signed totals and finite removal of fixed reference contributors.
selected_source_checks: the 48 relevant linear-to-log2 endpoints and original saved PD fields for four strong-change examples. Protein- and ProteinGroups-level counts retain their original levels. All four Contaminant flags are True because the saved Protein Marker node lists the custom orthogroup FASTA as its contaminant database; this generic flag is preserved with that configuration context. The check traces exported normalized abundance and group membership, rather than reconstructing individual peptide responses. CDK10-like and qui-1-like entries belong to six- and two-member groups; GSTZ- and IGBP1-family entries each belong to one-member groups.
Complete numeric contribution tables use orthogroup identifiers; names do not change selection. Ranges after pool omission are influence ranges.

within_cell_dispersion: saved pool-to-centroid dispersion and pool-pair distances for each species-day cell and analysis configuration.
selected_source_checks/saved_PD_quant_and_found_fields: saved normalized, scaled and found-status fields for the selected entries, retaining their exported levels.

Reference nearest margin: Euclidean distances in all 47 components and the next-closest distance increase relative to TO D3 for TE D5–D8.
Reference top-20 contribution bound: across all 28 alternatives, the 20 largest absolute feature contributions to the squared-distance advantage bound the change when any set of up to 20 features is omitted in the fixed space. The bound is expressed as a percentage of the net advantage of TO D3.
