## Supplementary_Table_S013 for "Embryonic proteome trajectories diverge early between a diapausing and a non-diapausing *Teleogryllus* cricket": README.txt

Supplementary Table S13 — egg dimensions
Read Supplementary Methods section 7.
egg_day_measurements: primary 80 egg-day measurements per species and 80 TE repeated-image measurements. observation_day is an observation index. egg_day_id identifies a measurement within an image; identity_across_days is unknown.
day_summary: means and sample SD by species, observation day, image role and metric. Ten eggs are present per primary day. A continuous group with unrecorded replacements does not provide 80 independent animals or identified individual growth trajectories.
length_mm = maximum Feret length; width_mm = perpendicular width; area_mm2 = filled projected outline area; aspect_ratio = per-egg length/width. TE and TO outline procedures are specified separately in Supplementary Methods.
tick_coordinates / TE_scale_calibration: ruler coordinates and pixel/mm calibration.
TE_sensitivity_per_egg / TE_sensitivity_day_means / max_sensitivity_percent: repeated-image, local-ruler and one-pixel-outline perturbations. Each is a separate finite sensitivity check.
The S2 plot uses primary measurements and sample SD; repeated photos provide measurement sensitivity, not additional biological replication.
