## Supplementary_Table_S14 for "Embryonic proteome trajectories diverge early between a diapausing and a non-diapausing *Teleogryllus* cricket": README.txt

Supplementary Table S14. Mass spectrometry identification evidence

The three tables reproduce selected fields for all rows in the original Proteome Discoverer 2.5.0.400 consensus export. The confidence, accession and count fields retain their original software meanings and values. The protein table reports per-protein peptide and PSM counts with identification confidence. The peptide-group and PSM tables give sequence-to-protein mappings. The PSM table provides charge, scan, rank and confidence. The File ID can be linked to the 48 pooled samples through run_sample_keys.tsv, derived from the input-file inventory and the established sample mapping. These are identification exports. The quantitative analysis universe is given in Table S1.

SOURCE_INDEX.tsv records row counts and original export hashes. FILE_MANIFEST.tsv records the identity of the delivered evidence files.

The date table links the 48 File IDs to coded calendar days from the original InputFiles Creation Date field. Codes are ordered by date. File creation dates document the file metadata and do not identify sample-preparation batches or instrument run batches.

The saved Protein Marker configuration lists the custom orthogroup FASTA as its ContaminantsDatabase. The Contaminant column preserves the original export flag.
