## Supplementary material for "Embryonic proteome trajectories diverge early between a diapausing and a non-diapausing *Teleogryllus* cricket": Source_data_Embryo_microscopy_source_data: README.txt

Figure 5. Embryo microscopy source images and calibration

Panel A has two rows (TE above TO) and five columns (D2, D4 left, D4 right, D5 and D6). A1–A5 identify the top row from left to right and A6–A10 the lower row. Panel B shows TE D9, TE D10 and TO D8 from left to right (B1–B3). The position keys refer to this inventory. No individual identity across days is implied.
The 13 original 3,200 × 2,200 JPEG exports in displayed_JPEGs are unaltered. The two acquisition modes are fluorescence (FL) and ordinary light (OL). Days follow the specimen records. The acquisition name Image006 is linked to TE D2 by the author record.
For each image, the corresponding single frame in the original Leica LAS X LIF acquisition was identified by matching the image content and checking the acquisition record. The RGB mean absolute error and correlation use the decoded JPEG and full native frame on the 0–255 scale. Compression accounts for small pixel differences. The original JPEG and raw frame hashes refer to distinct representations.
The calibration directory contains de-identified extracts of the two spatial dimensions from the LIF headers. Eleven records also have matching exported XML metadata. The in-file records supply the dimensions for TO D6 and TO D8. The field span in metres is divided by the number of interpixel intervals and converted to µm. Each 500 µm bar spans 500 divided by the horizontal µm per pixel in the original field, scaled to displayed width. Use the position-specific values, not the JPEG print density.
The two TSV files document the field mappings, preparation, illumination, arrow locations, acquisition data, checksums and conversion factors. Only displayed fields are included.
