## Supplementary figures and images for "Embryonic proteome trajectories diverge early between a diapausing and a non-diapausing *Teleogryllus* cricket"

### te_d2.jpg

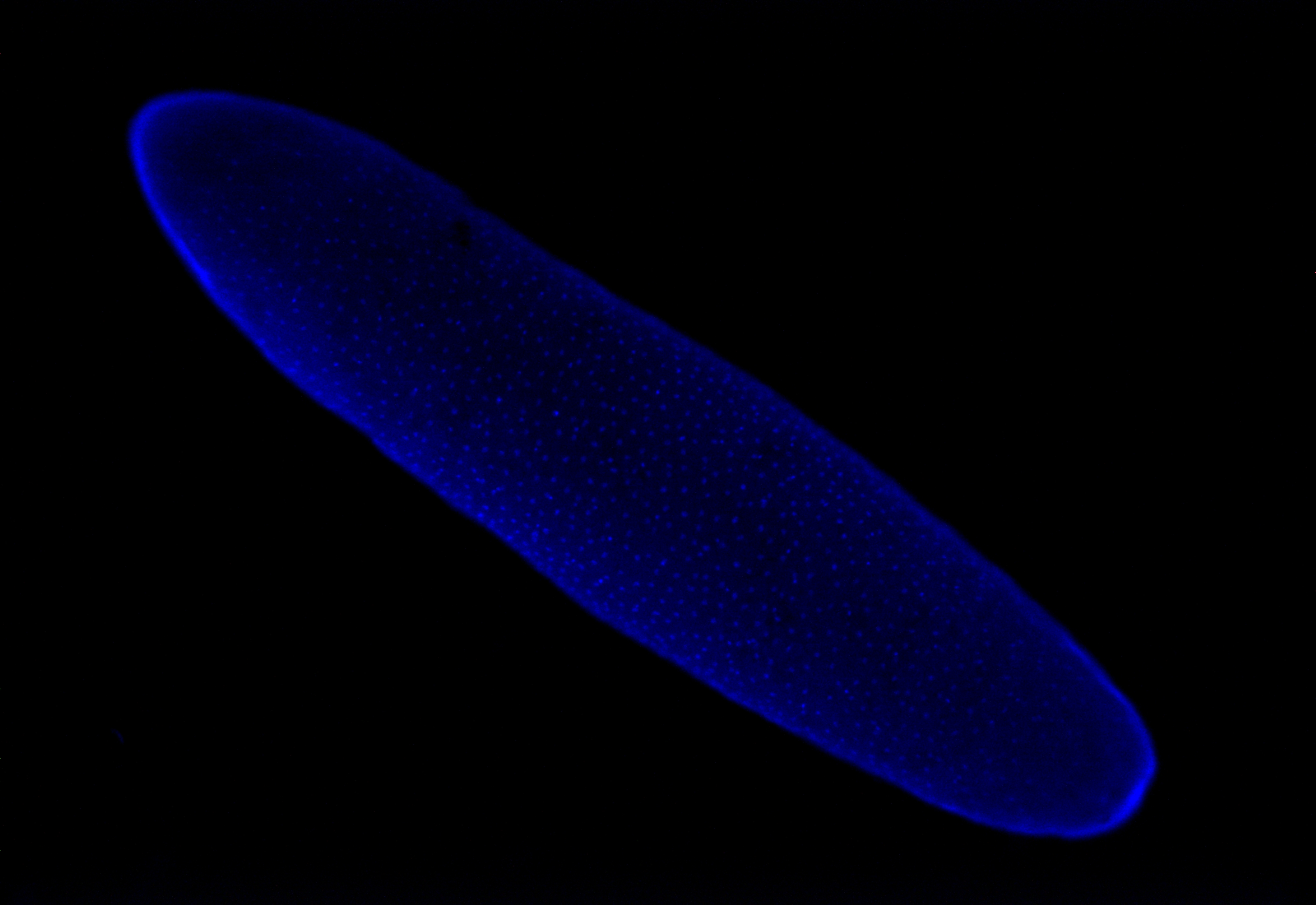

### te_d4_1.jpg

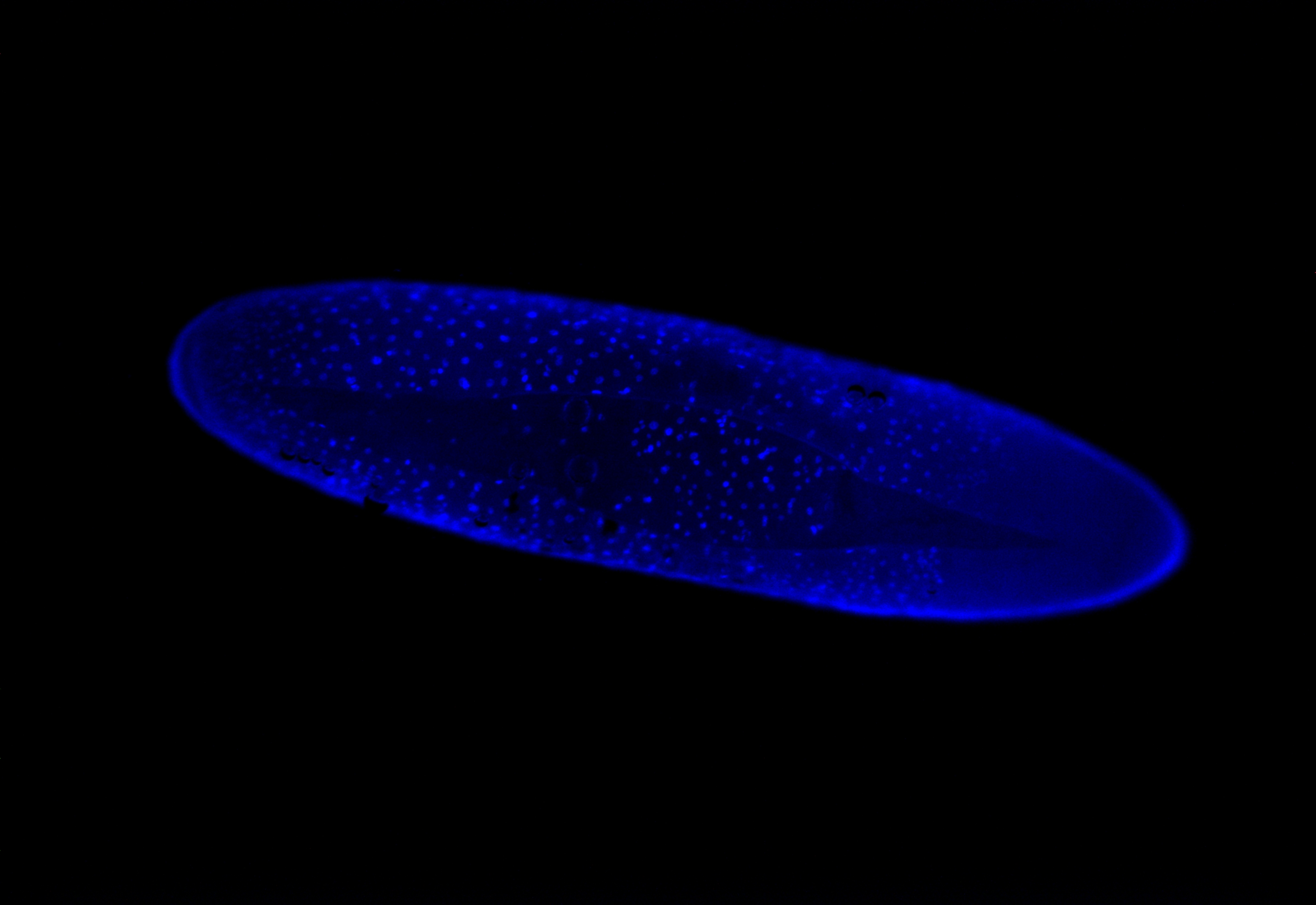

### te_d4_2.jpg

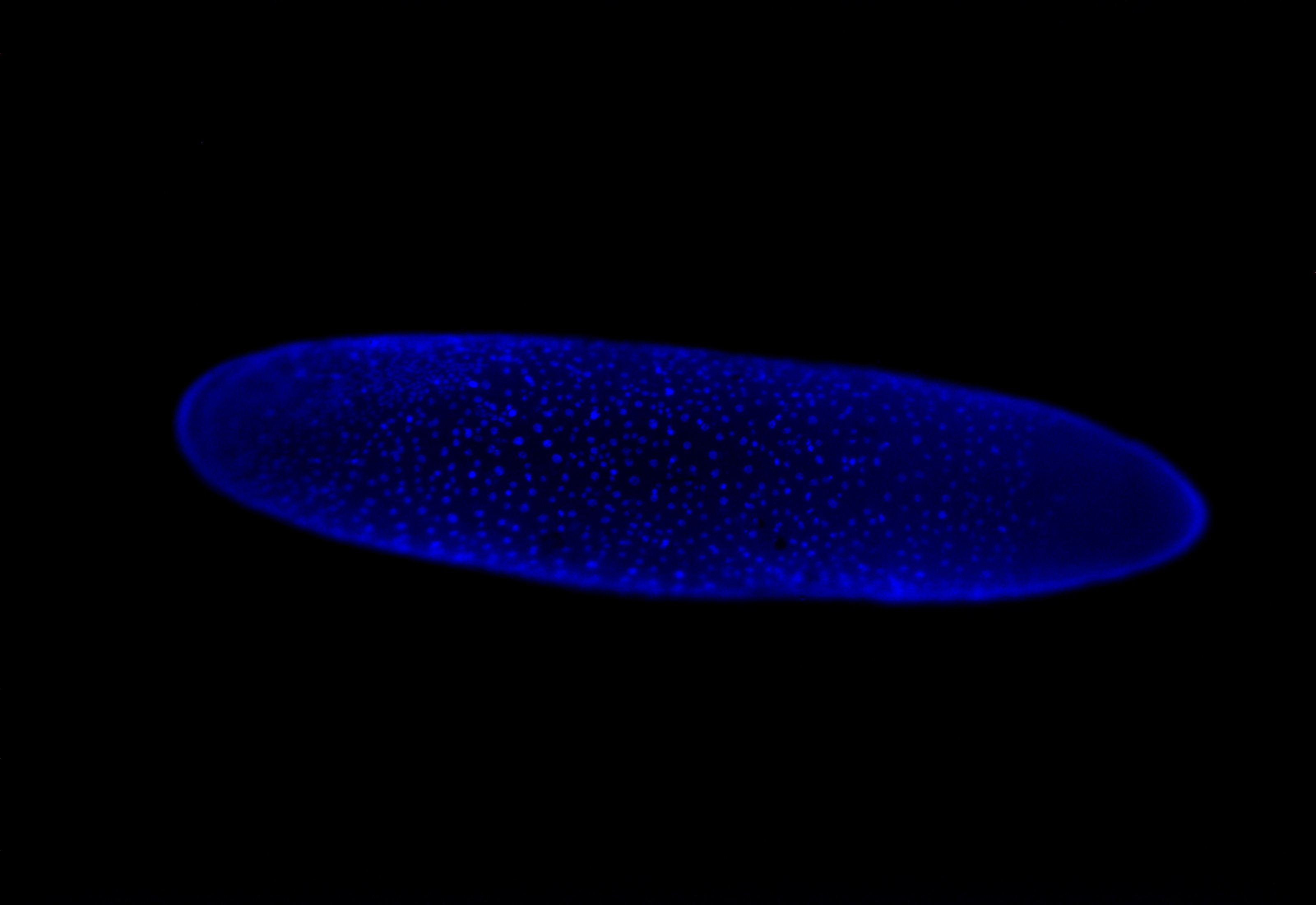

### te_d5_3.jpg

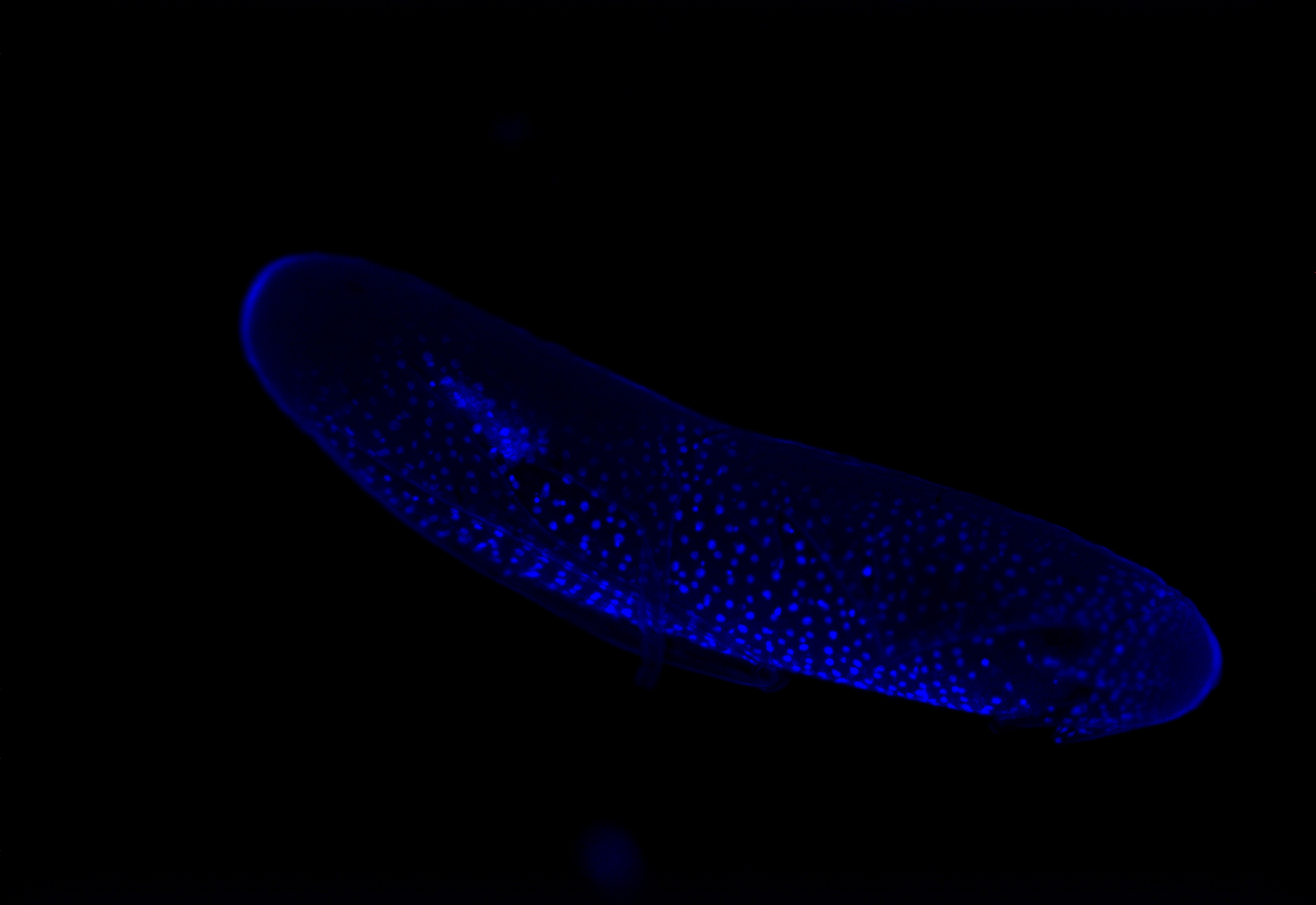

### te_d6_6.jpg

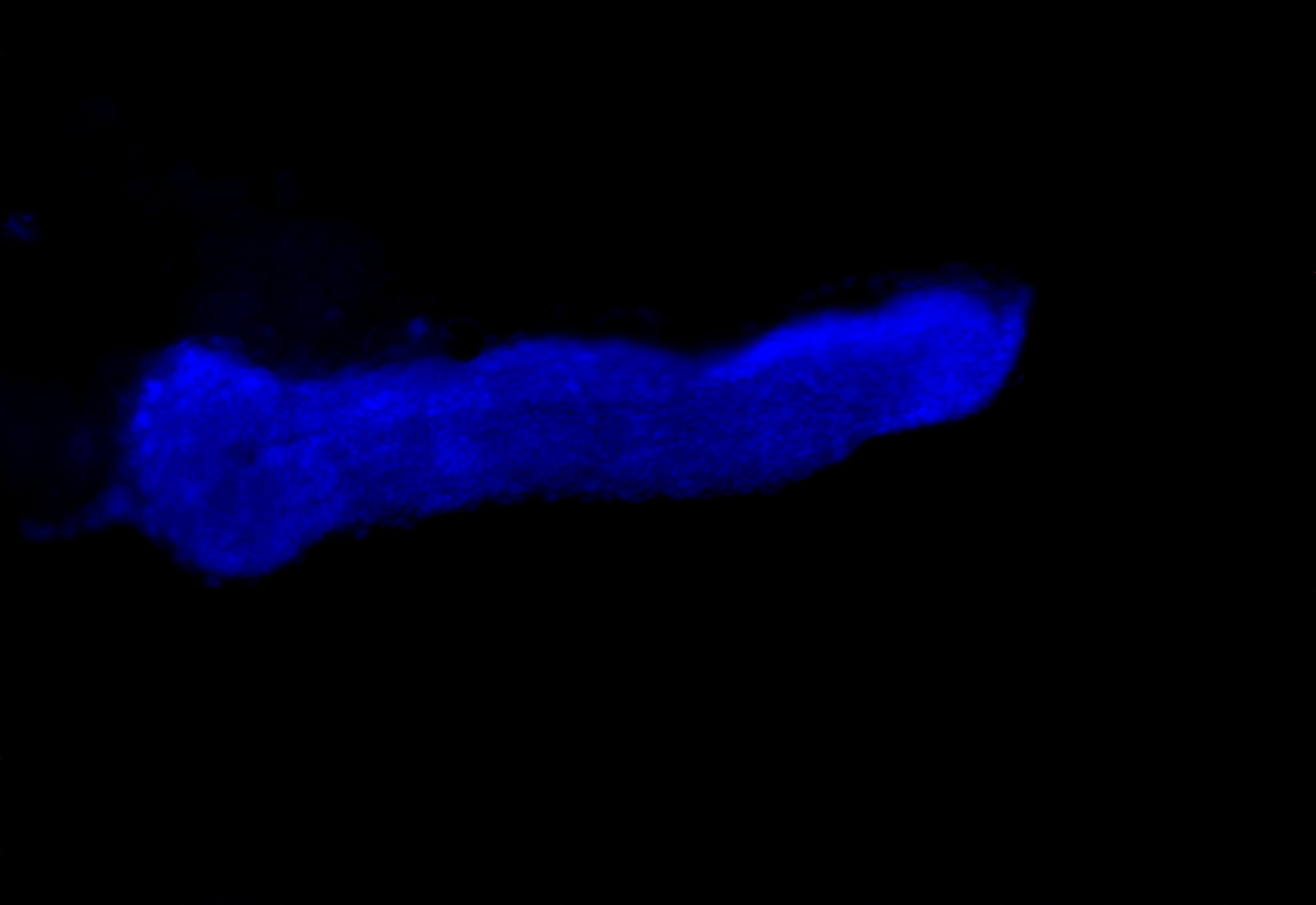

### te_d9_5.jpg

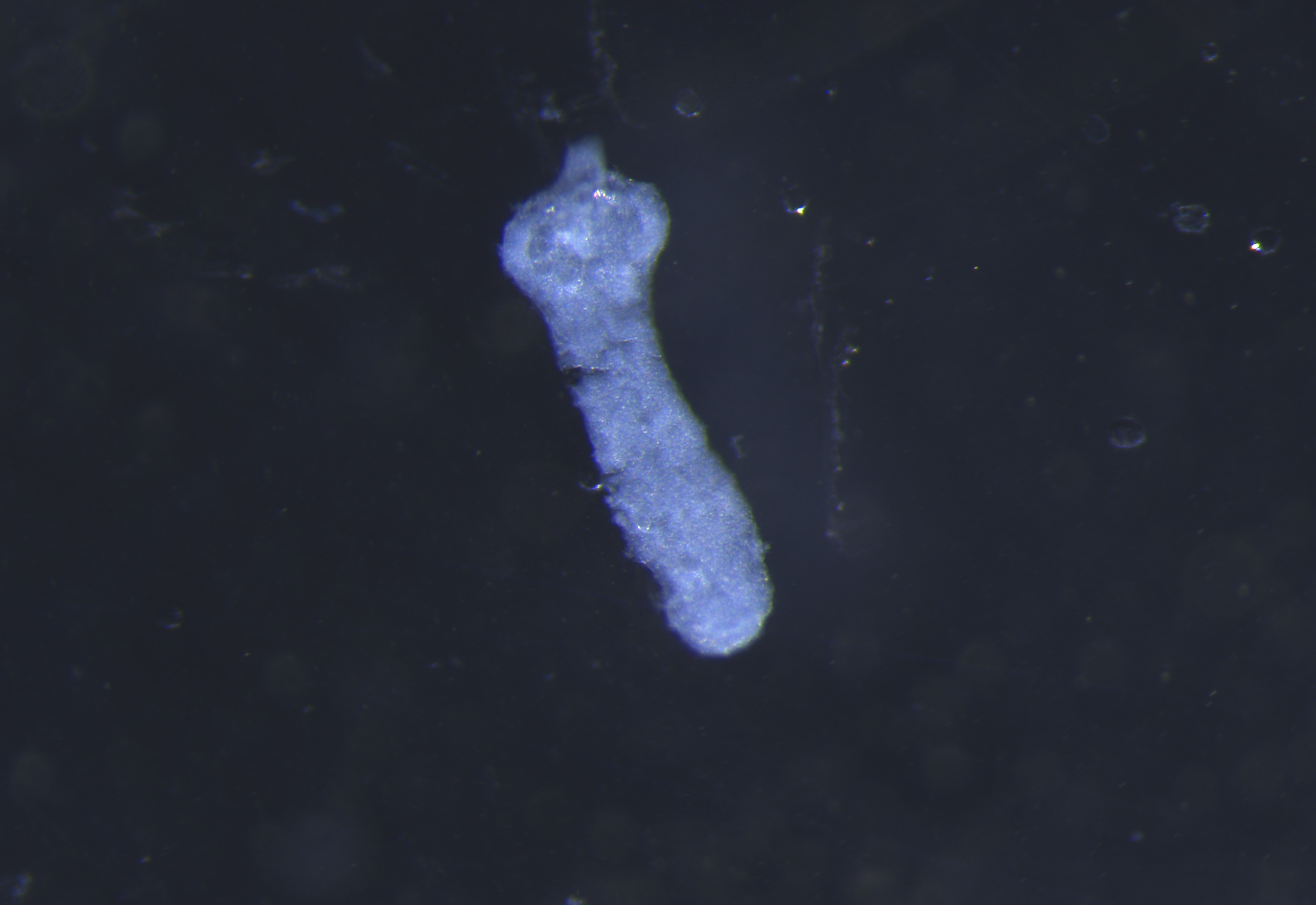

### te_d10.jpg

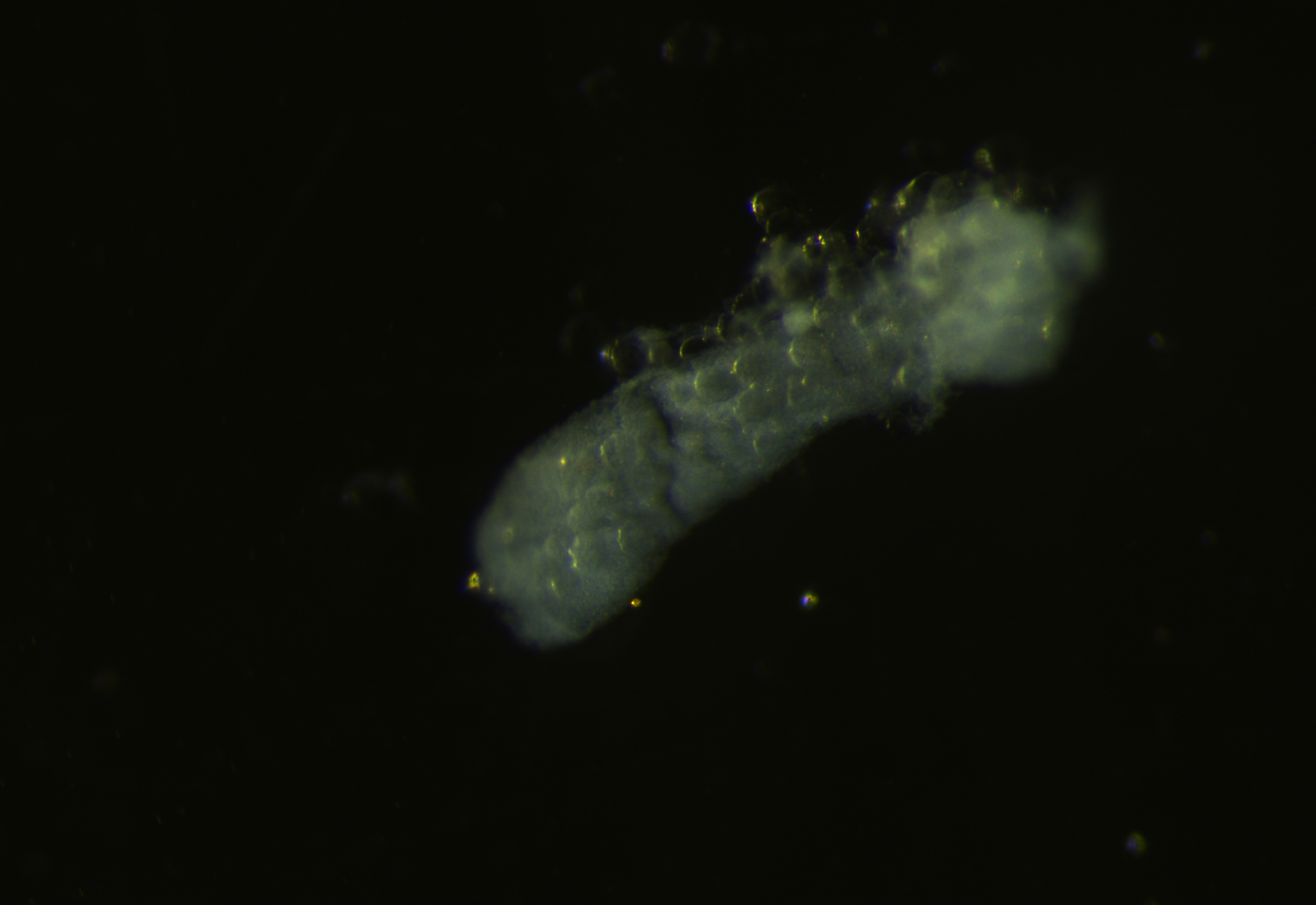

### to_d2.jpg

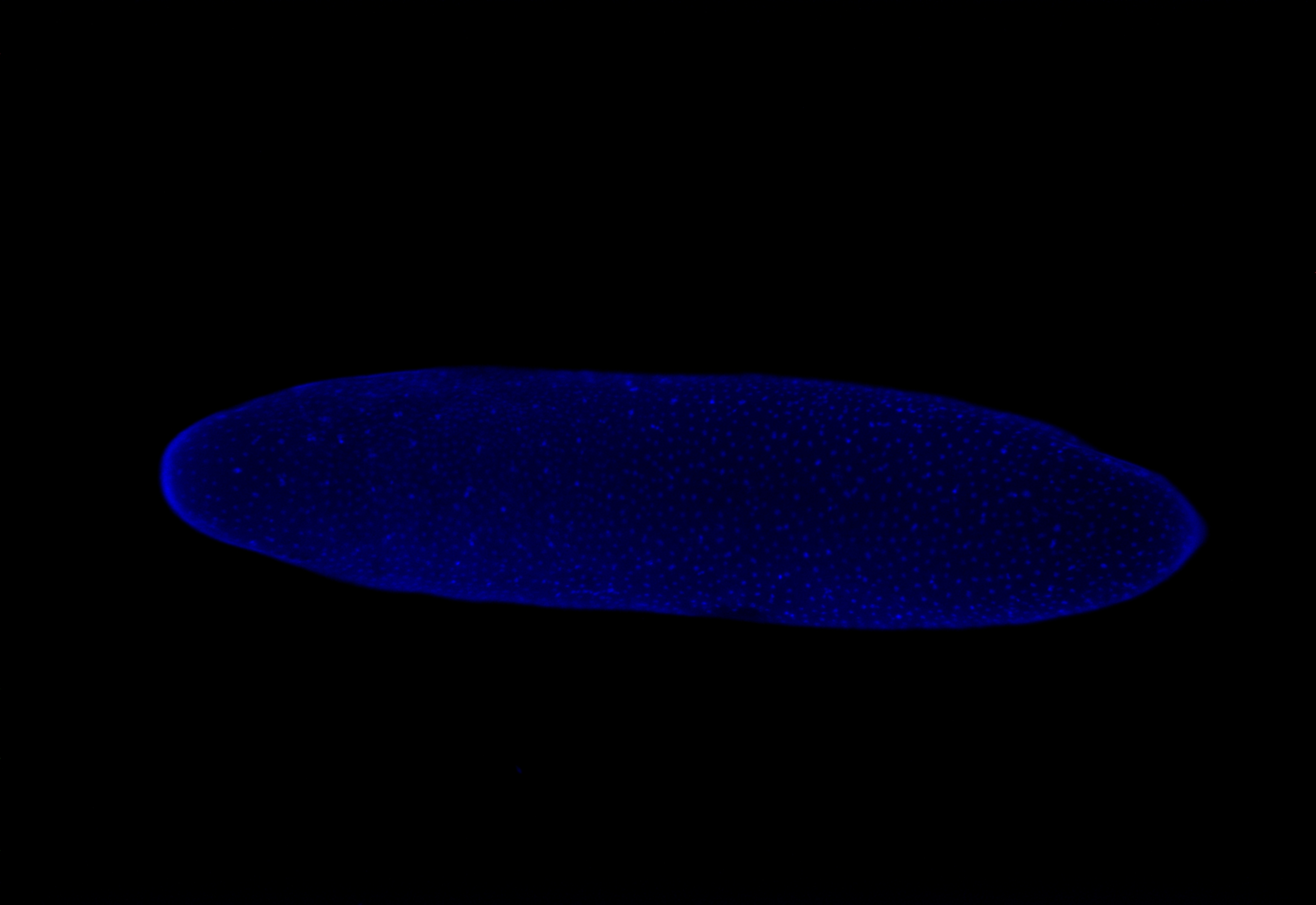

### to_d4_1.jpg

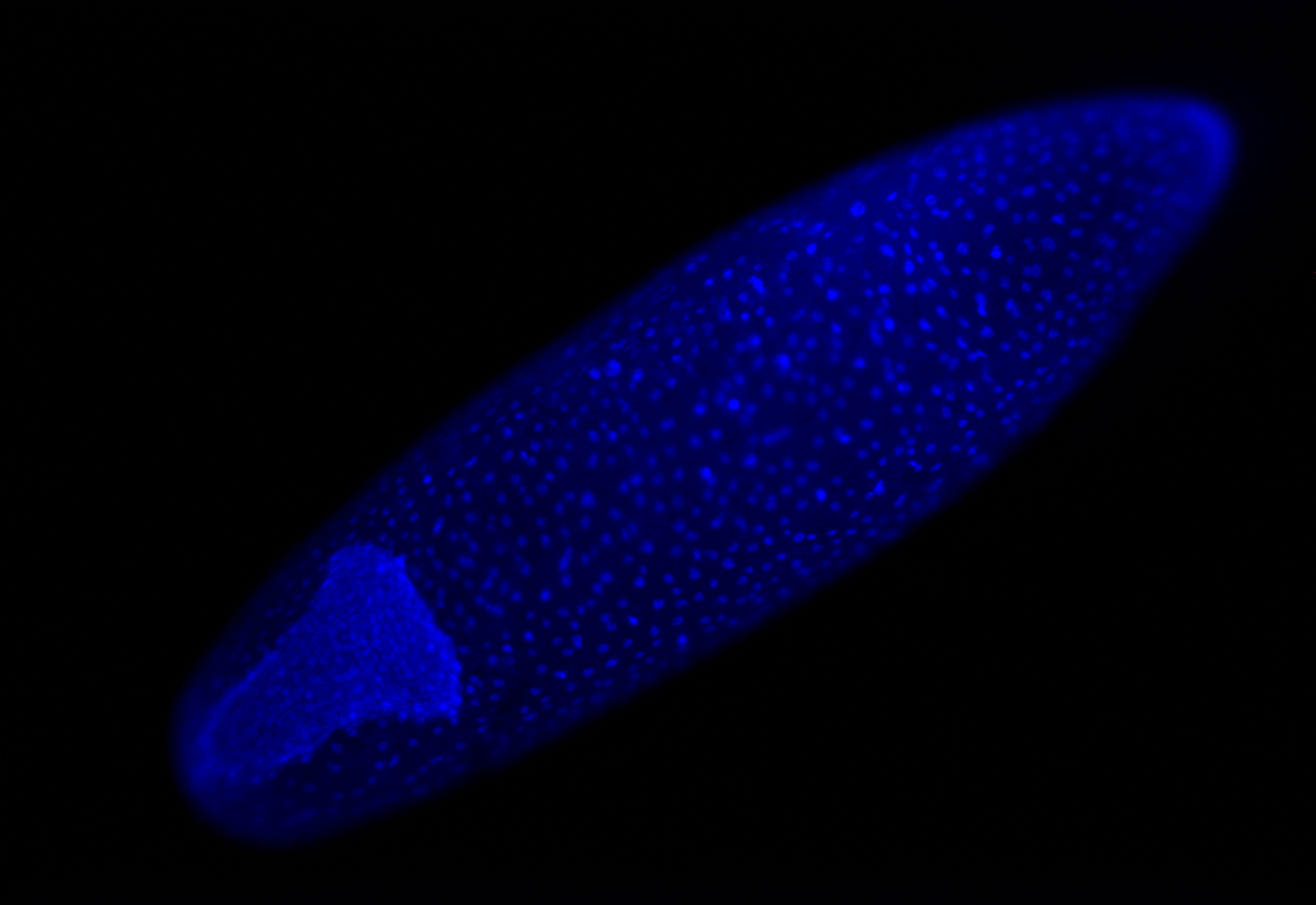

### to_d4_embryo_2.jpg

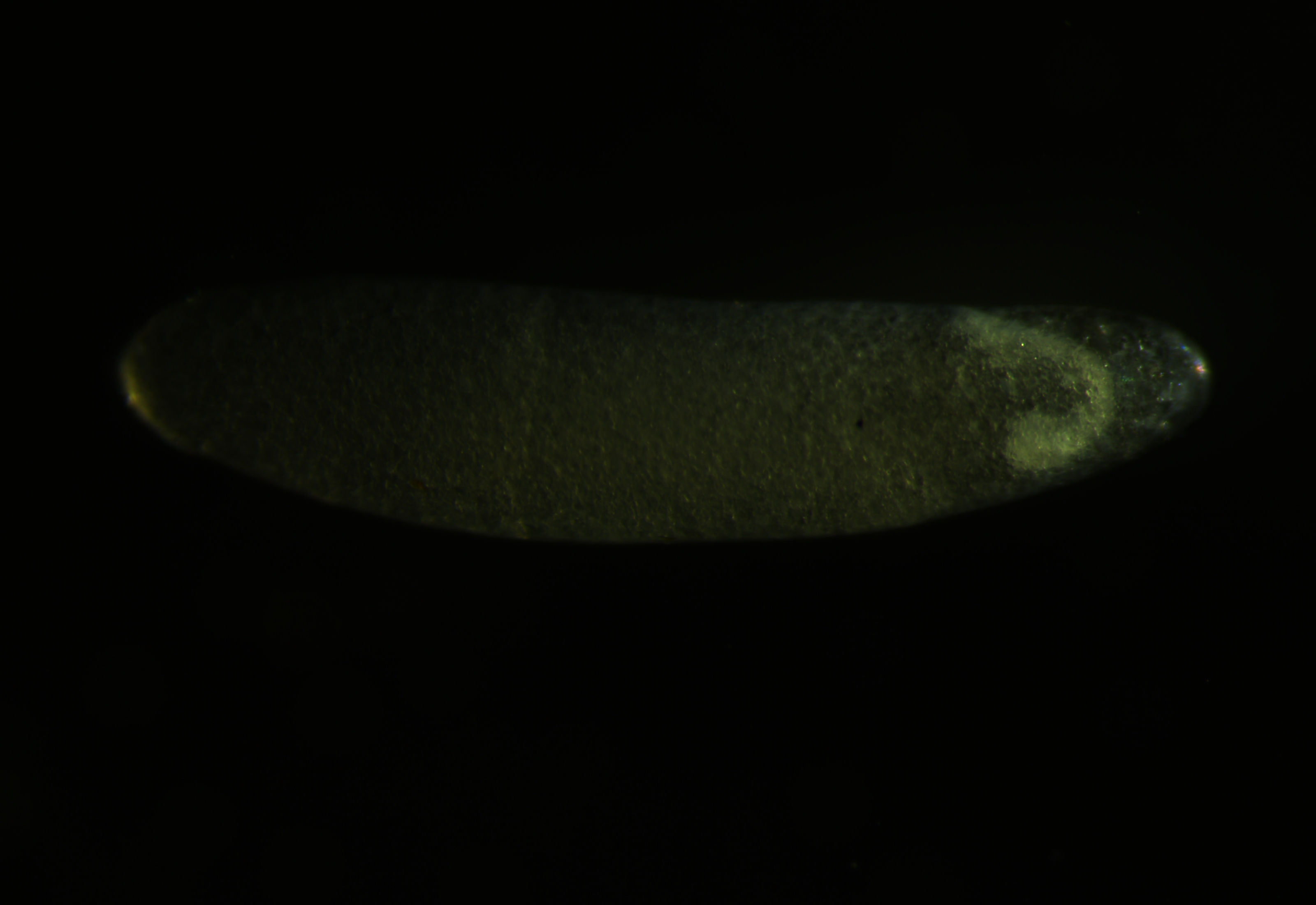

### to_d5_4.jpg

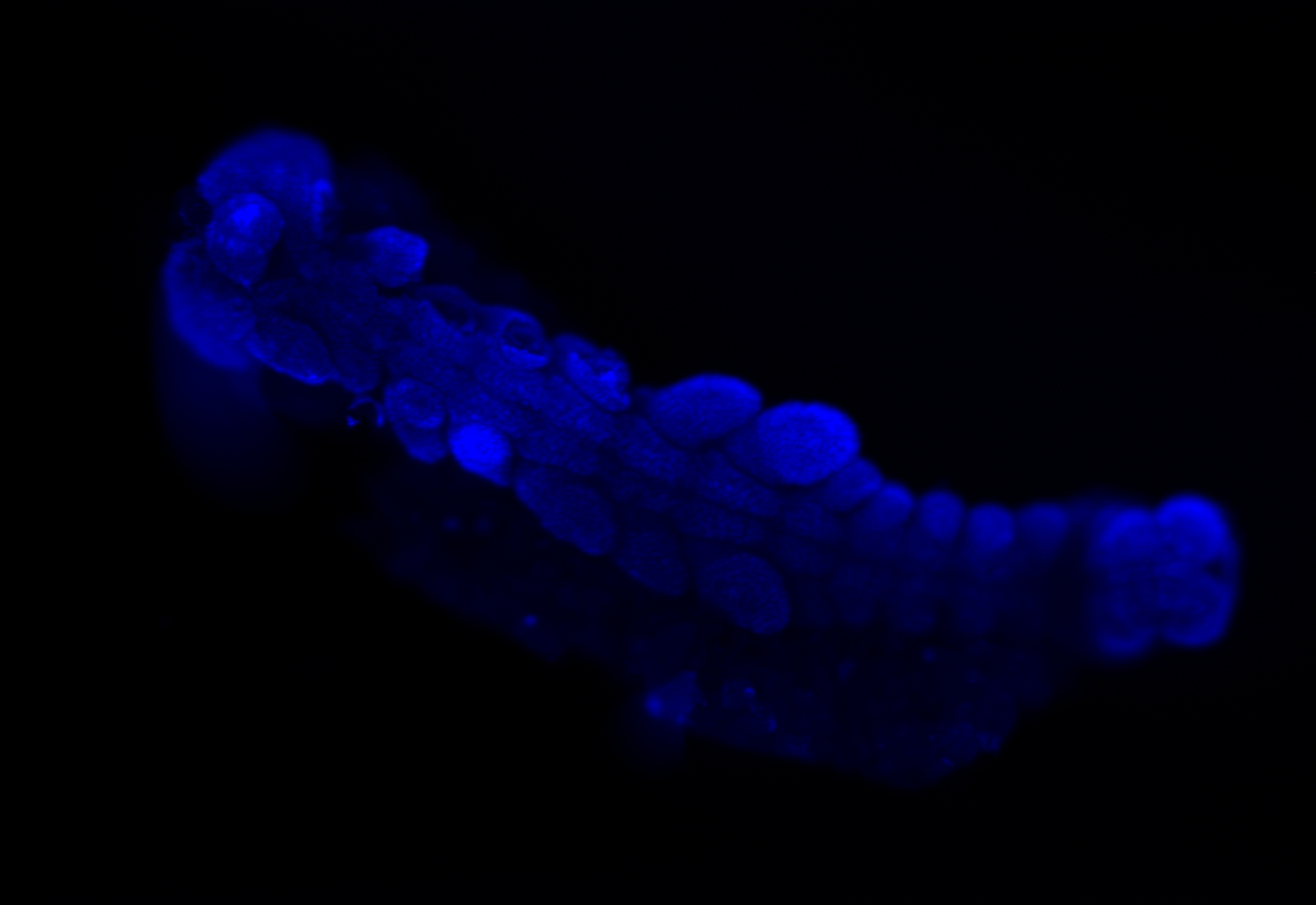

### to_d6.jpg

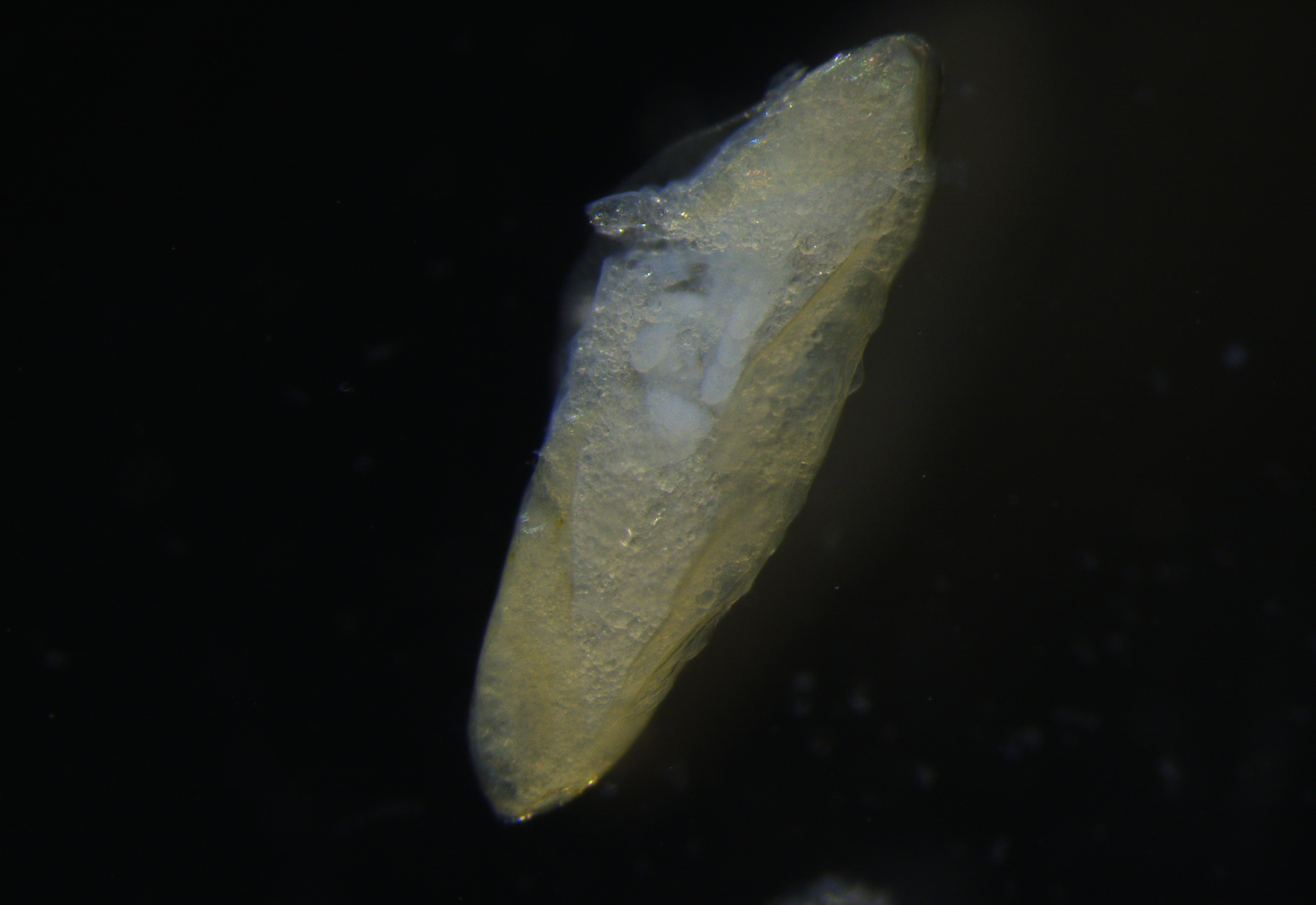

### to_d8.jpg

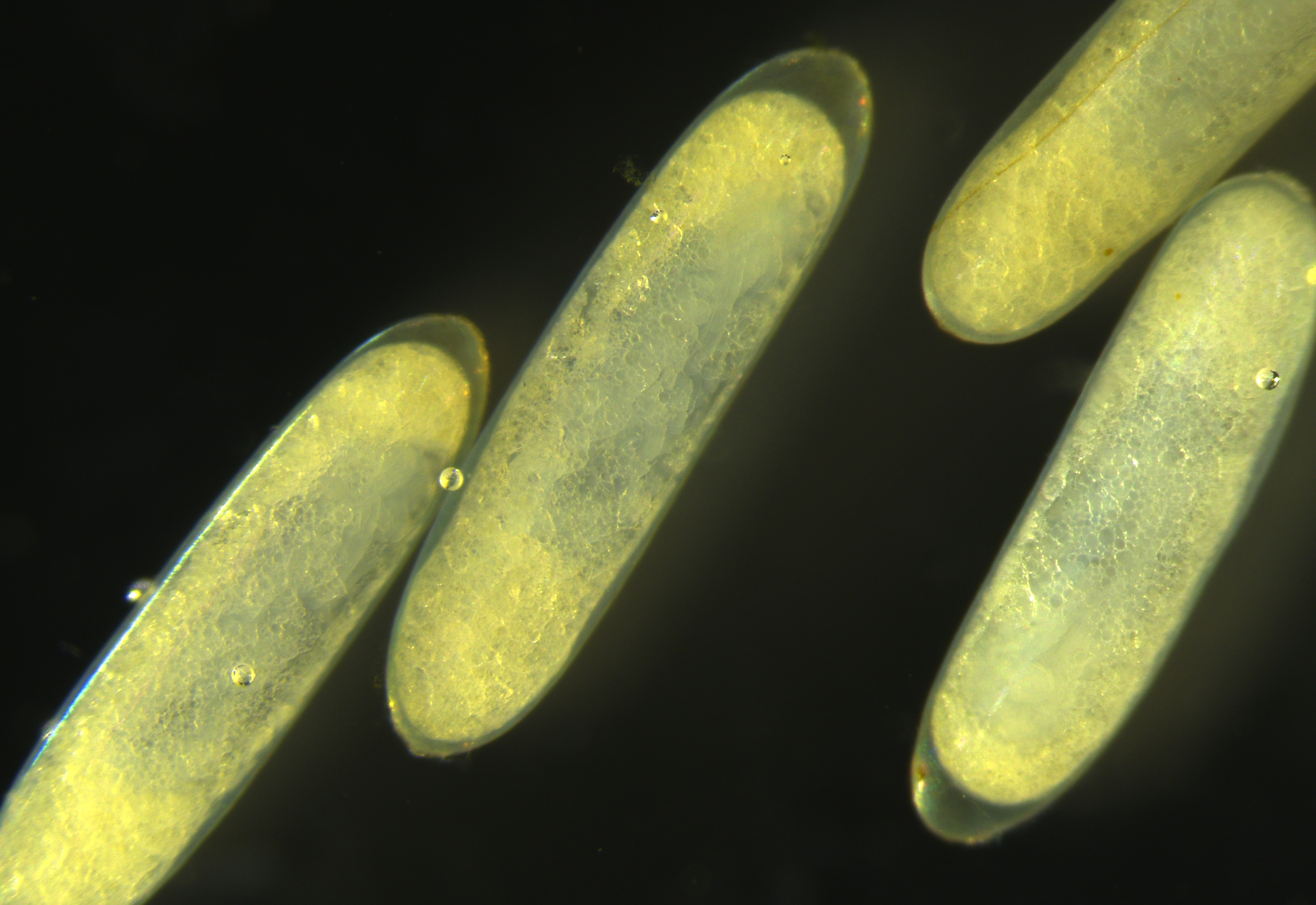
