## Supplementary_materials_reading_guide for "Embryonic proteome trajectories diverge early between a diapausing and a non-diapausing *Teleogryllus* cricket"

SUPPLEMENTARY MATERIALS
Embryonic proteome trajectories diverge early between a diapausing and a non-diapausing Teleogryllus cricket

File names in this set: each file has a numeric prefix and the suffix _bioRxiv. Source-data files carry the prefix 06_Source_data_ (for example, Figure_1*.tsv is 06_Source_data_Figure_1*_bioRxiv.tsv).

SUPPLEMENTARY METHODS
Sections 1–6 describe abundance processing, sensitivity analyses, temporal profiles, distances, change directions and protein selection. Sections 7 and 8 cover egg measurements and embryo microscopy. Section 9 gives the exploratory GO and CAMERA procedures.

SUPPLEMENTARY FIGURES AND LEGENDS
The illustrated PDF has 14 pages. The illustrated PDF is 04_Supplementary_Figures_and_Legends_bioRxiv.pdf.
Page 1      S1    External egg photographs at D1–D8. The photographs lack a common calibrated scale.
Page 2      S2    Egg dimensions by day after oviposition. Ten eggs per species and day were summarized by egg age, following the D1–D8 schedule used for proteomics. Error bars show sample SD.
Page 3      S3    Descriptive GO median shifts. These interactions use TO minus TE. Reverse their sign for comparison with the TE minus TO interactions in main-text Section 2.5.
Pages 4–8   S4    PCA projections, daily scores and component contributions. The panels are A–F, G, H–O, P and Q in order.
Pages 9–11  S5    Between-interval cosines, change magnitudes, leave-one-pool ranges and per-feature changes. The panels are A–B, C–D and E.
Pages 12–14 S6    Two named examples and twelve contribution-ranked entries. The panels are A–B, C–H and I–N.

SUPPLEMENTARY TABLES
S1    05_Supplementary_Table_S01_data_collection_bioRxiv.zip
      Sample metadata and the unified 1,909 × 48 LFQ matrix.
S2    05_Supplementary_Table_S02_data_collection_bioRxiv.zip
      Definitions and complete results for the omnibus, adjacent-interval, cross-scale, within-species and D3–D5 summary contrasts, including effect estimates, uncertainty and BH-adjusted P values. Adjacent-interval significance counts are also reported by feature stratum under the original multiple-testing adjustment.
S3    05_Supplementary_Table_S03_data_collection_bioRxiv.zip
      PCA centroid coordinates, adjacent displacements and D4/D8 influence summaries.
S4    05_Supplementary_Table_S04_data_collection_bioRxiv.zip
      C1–C10 memberships and centroids for the 1,909 proteins, with c = 6 and c = 9 resolution-sensitivity mappings.
S5    05_Supplementary_Table_S05_data_collection_bioRxiv.zip
      All-cluster ORA results with corrected fold enrichment and annotation-matched backgrounds.
S6    05_Supplementary_Table_S06_data_collection_bioRxiv.zip
      Complete ranked-list GSEA results, including explicit unavailable-statistic rows.
S7    05_Supplementary_Table_S07_data_collection_bioRxiv.zip
      Orthogroup strata, annotation coverage, term mappings and evidence supporting protein names.
S8    05_Supplementary_Table_S08_GO_shifts_bioRxiv.xlsx
      Original exploratory direction-resolved GO results.
S9    05_Supplementary_Table_S09_clusters_bioRxiv.zip
      Functional composition and temporal profiles of all ten clusters.
S10    05_Supplementary_Table_S10_CAMERA_bioRxiv.zip
      GO correlation-sensitivity analysis.
S11    05_Supplementary_Table_S11_sensitivity_bioRxiv.zip
      Preprocessing, observed-data support and clustering sensitivity.
S12    05_Supplementary_Table_S12_cross_day_bioRxiv.zip
      Cross-day state, direction and protein contributions.
S13    05_Supplementary_Table_S13_egg_size_bioRxiv.zip
      Egg-size measurements and calibration.
S14    05_Supplementary_Table_S14_MS_evidence_bioRxiv.zip
      Proteome Discoverer identification evidence: protein confidence and peptide counts, peptide sequences and protein mappings, precursor charge states, and coded input-file dates for the 48 samples.

Read the original indexes and notes inside each collection. Identifiers and field names in source files are retained for matching. The primary interaction is the TE change minus the TO change. The descriptive GO results in S8 and the corresponding sensitivity comparisons in S10 use the opposite interaction orientation. Within-species changes retain their original sign.

ACCOMPANYING SOURCE DATA
06_Source_data_Protein_abundance_group_summary_bioRxiv.tsv reports 1,909 features across 16 species-day groups. Each row gives the mean and sample SD of three processed log₂ values and the observed and imputed counts for the same group. A group with zero observed pools has descriptive statistics based entirely on imputation.
Figure_1*.tsv and Cross_day*.tsv.gz contain scores, centroids, displacements, distances and quantitative source values. Table S12 contains the larger cross-day comparisons, named entries, contribution details and the complete 323-entry profile heatmap.
06_Source_data_Figure_2_omnibus_summary_bioRxiv.tsv gives the omnibus statistic summary in the Figure 2 legend. Figure_2A, Figure_2B and Figure_2C tables give the adjacent counts, cross-scale counts and sign composition. Figure_3 and Figure_4 files give the temporal-profile and functional-annotation data.
06_Source_data_Embryo_microscopy_source_data_bioRxiv.zip contains 13 original Figure 5 JPEGs, their calibration records, the panel inventory and the calibration index. Each bar represents 500 µm using the calibration of that field. The 16 external photographs in Supplementary Figure S1 are a separate series.
The Supplementary_Figure_S2 tables contain primary egg measurements and their daily summaries. 06_Source_data_Supplementary_Figure_S3_plot_data_bioRxiv.tsv contains the displayed GO values. 06_Source_data_P3_DIRECTIONAL_GO_CONTEXT_ALL_v003_bioRxiv.tsv contains the complete exploratory results. 06_Source_data_P3_DIRECTIONAL_GO_CONTEXT_Q05_v003_bioRxiv.tsv contains the original thresholded subset. Use Table S10 for the sensitivity analysis accounting for correlation.
